# Geometry of critical oscillators determines the fate of signalling wave trains

**DOI:** 10.64898/2026.12.29.777366

**Authors:** Arghyadip Mukherjee, Alessandro De Simone, Stefano Di Talia, Massimo Vergassola

## Abstract

Signalling waves radiating from a pacemaker coordinate many tissues, and how the receiving tissue relays and decodes them determines its function. We show that the behaviour of both source and receiver is organised by the nearby bifurcation structure of their dynamics. The period and amplitude of the orbit at onset determine what the source emits, while the dynamical state and bifurcation geometry of the receiver determine how the signal is processed. Depending on this geometry and the coupling between cells, the rhythm is attenuated over a characteristic length, divided on a devil’s staircase, latched permanently, replaced by a front, or relayed as irregular bursts. Using discriminating quantifiers, we classify published models of ERK, calcium, cardiac and cell-cycle oscillators and test our framework against experimental recordings, from the arrest of single segmentation-clock cells to the first beats of the zebrafish heart. Even when noise hides the period law, the amplitude at onset still identifies a soft onset.

## Introduction

Signalling waves are ubiquitous in biology, from microscopic organisms to centimetre-long mammalian organs. Examples range from cAMP relay in social amoebae [1, 2] and calcium waves in oocytes [3, 4] to mitotic waves in frog egg extracts and syncytial fly embryos [5– 7], segmentation clocks [8–10] and the ERK waves in mouse skin and in regenerating fish scales [11, 12] (reviewed in refs. [13–15]). In many cases, a localised pacemaker region sets the rhythm [16, 17], which is then transmitted through coupling between cells. Yet the biological effect of a signal is not determined by its source alone. Depending on the receiving tissue, a wave train may be relayed faithfully, attenuated, divided into a slower rhythm, blocked, or transformed into a different dynamical response.

Cardiac electrophysiology provides a striking illustration: periodically driven excitable tissue can exhibit skipped beats, *m*:*n* phase locking, Wenckebach patterns, or irregular dynamics [18–20]. Thus, even when the incoming rhythm is specified, its fate depends on the dynamical properties of the receiving medium and on its coupling to the source. What determines these different outcomes? Can they be predicted from a small number of general properties, independently of the molecular details of the signalling pathway?

We address these questions through the bifurcation geometry of the oscillators. The onset of signalling is schematised in Fig. 1A: one localised region of a tissue, the pacemaker, undergoes a bifurcation and starts to emit an oscillatory signal, while the rest of the tissue is still below its own onset. The onset and modification of oscillatory dynamics occur through a limited number of generic bifurcations [21–23], which are illustrated in Fig. 1B. These bifurcations determine how the period and amplitude of the oscillatory orbit behave near the transition, thereby characterising the signal emitted by the source. The receiver, in turn, is organised by its own bifurcation geometry and dynamical state, which determine how it responds to the incoming signal. Source and receiver need not belong to the same dynamical class. Their combination, together with the strength of coupling, determines the fate of the signal.

**Figure 1:**
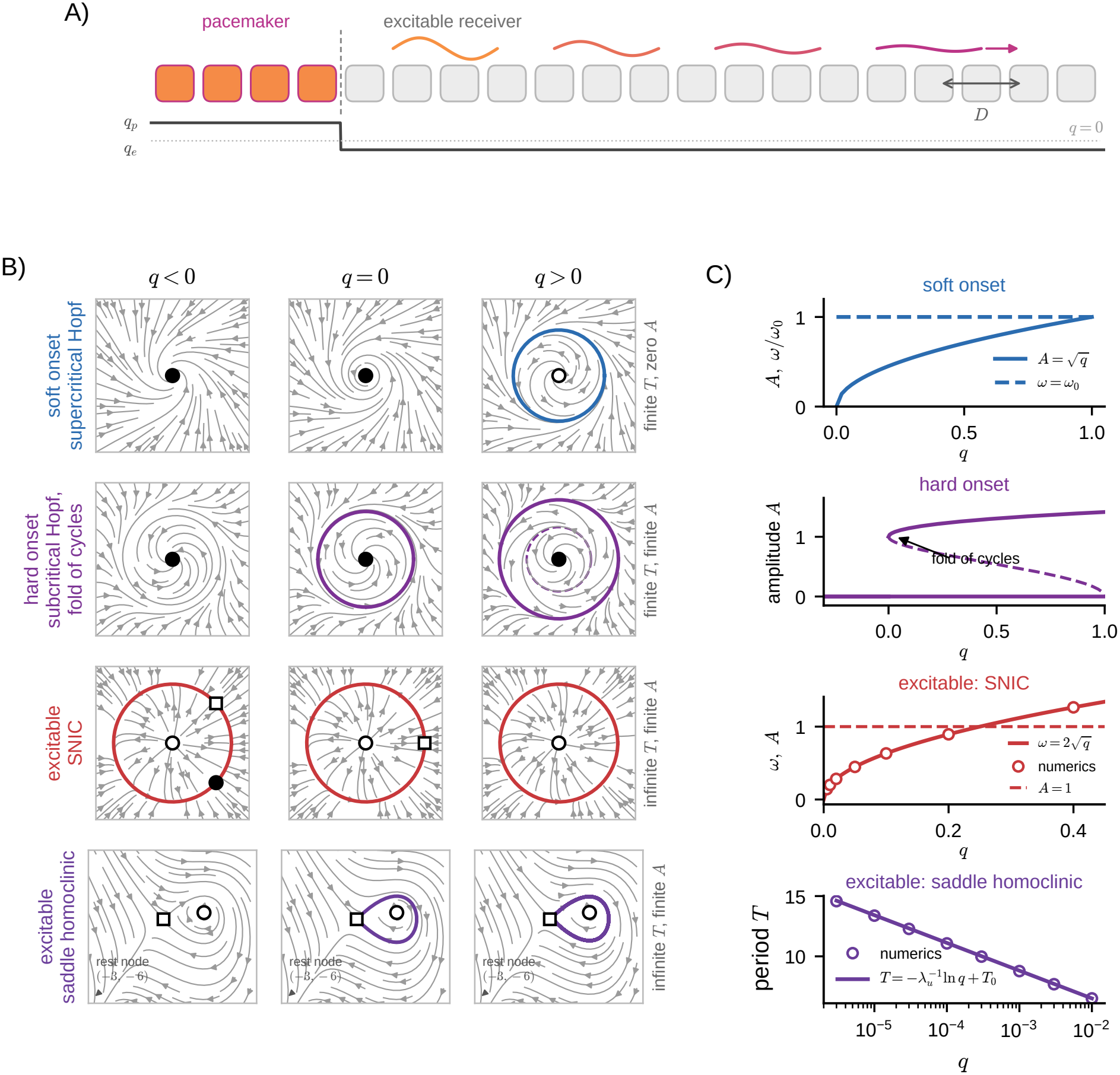
Routes to oscillation and their signatures at onset. (A) A pacemaker held above onset (*q >* 0) abuts a receiver held below it (*q <* 0), coupled by diffusion *D*; the step in the control parameter is drawn underneath. (B) Computed phase portraits of the four planar models, the normal forms of Eqs. (3) and (6) and the canonical models of Eqs. (4) and (7), for *q <* 0, *q* = 0 and *q >* 0. Filled circles, stable fixed points; open circles, unstable; squares, saddles; coloured curves, limit cycles, and at *q* = 0 for the homoclinic case the homoclinic loop. In the homoclinic row, the receiver’s rest node lies far outside the window, at (*−*3, *−*6), and is marked by an arrow. The label at the right of each row gives the period and the length of the orbit at the bifurcation, the two numbers that define the quadrant. (C) Scaling near onset: 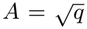 at constant *ω* (soft onset); finite amplitude and hysteresis (hard onset); 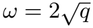 at constant amplitude (SNIC; symbols, lattice simulations); 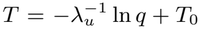 (saddle homoclinic; symbols, simulations; line, the prediction, whose slope is *−*1 exactly because *λ*_*u*_ = 1 at the saddle of Eq. (7); fitted slope *−*0.996).

Our approach draws on established traditions in pattern formation and neuroscience [24]. Hodgkin classified axons in 1948 according to whether repetitive firing began at arbitrarily low frequency or at a finite one [25]. Forty years later, Rinzel and Ermentrout identified these two classes with a saddle node on an invariant circle (SNIC) and a Hopf bifurcation [26]. This connection provided a dynamical basis for differences in how cells respond to pulses and synchronise [23]. Related ideas have also been applied to cell aggregation in *Dictyostelium*, where cells become oscillatory centres after crossing an onset threshold and relay signals while still below it [27, 28]. The practical relevance of dynamical classification extends beyond single-cell physiology, as illustrated by the classification of human seizures according to how they start and stop [29].

Here, we develop a related perspective in cell and developmental biology, where the consequences of bifurcation geometry for signal transmission remain largely unexplored. Single-cell reporters, organoids and optogenetic pacing now make the corresponding measurements possible. We first show that the geometry of source and receiver together gives rise to five possible behaviours of the receiver, namely filtering, latching, frequency division, fronts and irregular relay (Table 1). We then place published models of ERK waves, driven cardiac tissue and biochemical oscillators in the scheme. Finally, we test our predictions against published recordings of single cells and tissues.

**Table 1:** The four classes, sorted by the period and the length of the orbit at the bifurcation, and what a receiver held below the same onset does with the wave train. 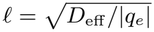 is the penetration length of Eq. (8), 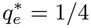 the Maxwell point. Columns and rows are the emission quadrant; the last column is the receiver behaviour, which the quadrant does not determine. It follows from the dynamical state just below onset: a focus with no threshold (soft onset), a rest state coexisting with a stable cycle (hard onset), a node adjacent to a saddle, both on the cycle (SNIC), a rest node off the cycle with a saddle in between (homoclinic), and a tonically spiking state below a slow–fast bursting transition (blue sky). Dashes mark quadrants no codimension-one bifurcation realises: a cycle of zero length cannot have a diverging period, and one of diverging length cannot appear with a finite one.

|  | **finite period** | **diverging period** |  |
|---|---|---|---|
| **zero length** | **soft onset**<br>supercritical Hopf<br>*A* ∝ √*q*, *ω* = *ω*<sub>0</sub> | — | *linear filter.* Every cycle is transmitted, with amplitude decaying over ℓ; no threshold, no di-vision. |
| **finite length** | **hard onset**<br>fold of cycles,<br>period doubling<br>*A*, *T* finite at onset | **excitable**<br>SNIC, *ω* = 2√*q*<br>saddle homoclinic,<br>*T* = −*λ*<sub>*u*</sub><sup>−1</sup> ln *q* + *T*<sub>0</sub> | *hard onset: a switch.* Bistable; latches for *q*<sub>*e*</sub> > *q*<sub>*e*</sub><sup>\*</sup> and keeps oscillating after the pace-maker stops.<br>*excitable: a divider.* All-or-none *m*:*n* transmis-sion on a devil's staircase (SNIC), or fronts and recruitment when the rest node lies off the cy-cle (homoclinic). A period-doubled source is rectified: the amplitude alternation is erased, then every second beat blocked. |
| **diverging length** | — | **blue sky**<br>*T* ∝ (*μ* − *μ*<sub>*c*</sub>)<sup>−1/2</sup> | *an irregular relay.* The receiver spikes tonically and keeps its own rhythm; bursts are relayed at an irregular, mostly divided rate and rarely lock. |

A period doubling creates no cycle out of a rest state; it acts on a pre-existing rhythm. It sits in this quadrant because the doubled orbit appears with finite period and finite length. Our receivers have no free amplitude, the radial relaxation being fast, and we find no alternans of their own (alternation index below 0.02 across the whole flip sweep of Fig. 2J).

## Results

### A minimal model of a pacemaker embedded in an excitable tissue

We proceed to formalise the framework illustrated in Fig. 1A, i.e., a one-dimensional tissue with a pacemaker of width *L*_*p*_ sitting at the centre of a receiver below its own onset. Positions are parameterised by the coordinate *x*; generalisations to other geometries are straightforward. The control parameter *q* is taken as a step:

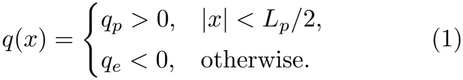

The onset of oscillations is at *q* = 0 throughout, except for the hard onset discussed below. The codimension-one bifurcations considered here are described by two-dimensional dynamics [21, 23], except for the blue-sky catastrophe, which requires three variables and will be presented separately. Therefore, we parameterise the state of the system at position *x* as a two-dimensional vector **u**(*x, t*) = (*ϕ, ψ*). Its evolution is described by the reaction–diffusion equation

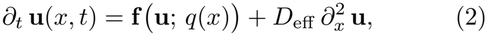

with no-flux boundaries and isotropic diffusivity *D*_eff_.

### Period and amplitude at onset sort the routes into four classes

The local kinetics **f** (**u**; *q*) depends on the codimension-one bifurcation that creates or modifies the limit cycle [21, 23]. Two numbers sort these routes: the time period of the orbit at the bifurcation, and its length. Each one of them can be finite or not, and the four possible combinations define the classes used throughout our paper (Table 1; Supplementary Movie S1). Some bifurcations have a normal form, i.e., any generic system reduces to it locally on the centre manifold. Others have only canonical models, which we specify below.

A *soft onset* has finite period (finite frequency) and zero amplitude. That is the case for a supercritical Andronov–Hopf bifurcation, whose normal form reads

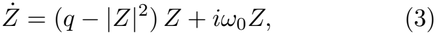

where the complex variable *Z* is built out of the two variables **u**(*x, t*) = (*ϕ, ψ*) as *Z* ≡ *ϕ* + *iψ*. The cycle is born with amplitude 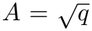 at fixed frequency *ω*_0_, so the oscillation fades in continuously (Fig. 1B,C, first row).

Conversely, a *hard onset* has finite period and finite amplitude. A first case is the subcritical Hopf bifurcation, i.e., Eq. (3) but with a change of sign for the cubic term. Saturation then requires higher-order terms. A canonical choice is the Bautin model

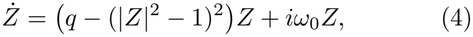

which is the simplest model with both a fold of cycles, at *q* = 0, and a subcritical Hopf point, at *q* = 1. The large cycle born at the fold sets the class. Rest state and cycle coexist over 0 *< q <* 1, and a hard-onset receiver is held in this bistable window, 0 *< q*_*e*_ *<* 1.

A second case is the period doubling (flip) bifurcation. It modifies a pre-existing rhythm rather than creating one. Its normal form lives on the Poincaré map,

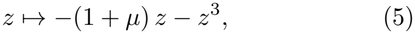

with multiplier −1 (Fig. 2G, inset). The emitted signal *s* = [1 + *κa* cos(*θ/*2)] cos *θ*, with phase 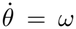, transverse coordinate 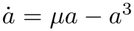 and modulation depth *κ*, alternates between maxima 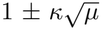 (Supplementary Section 3). In both cases, nothing is small at the bifurcation, and the emitted signal arrives fully formed.

**Figure 2:**
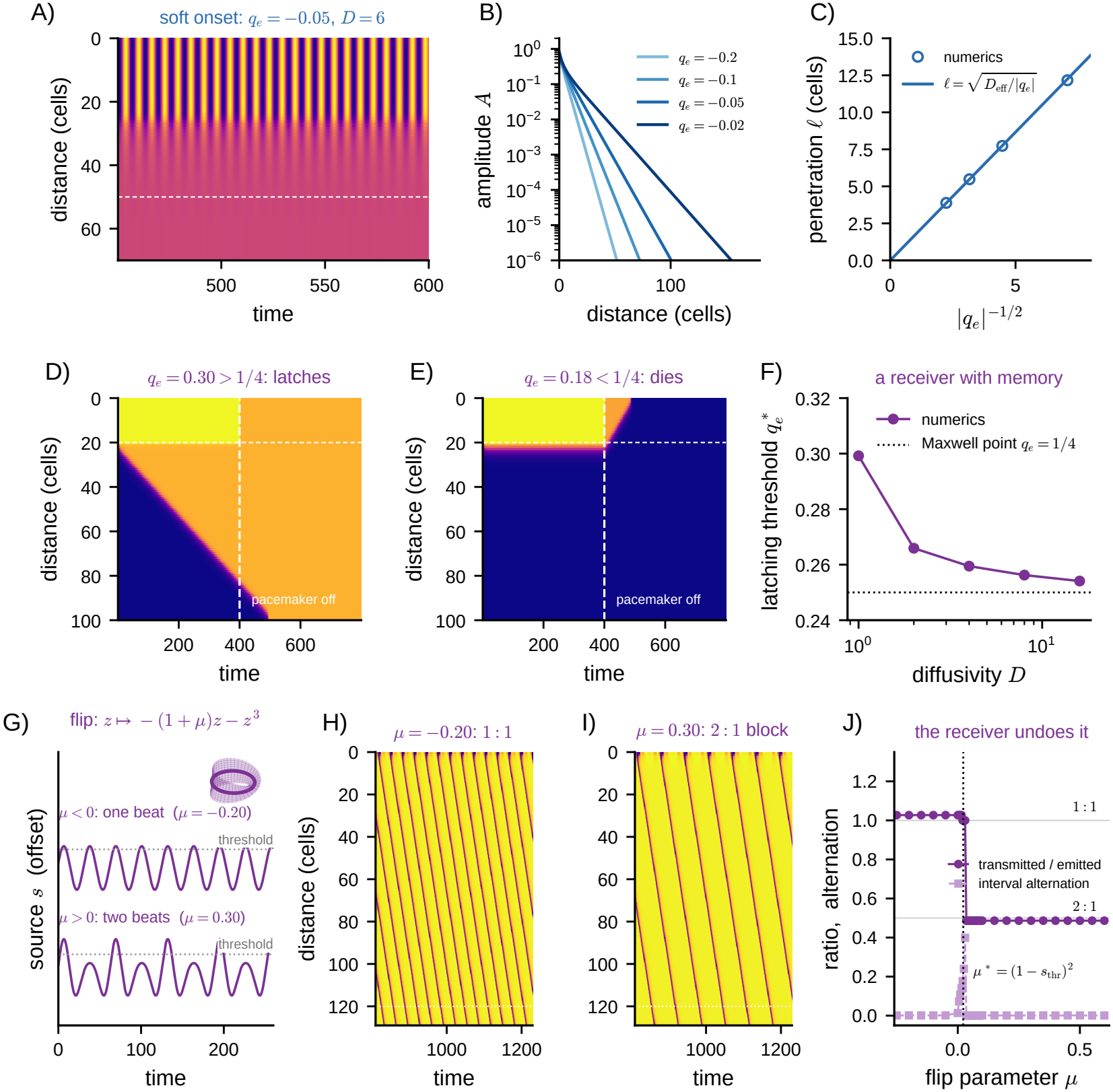
The soft-onset receiver as a filter; a hard-onset receiver latches; an excitable receiver rectifies a period-doubled source. (A–C) A receiver held below a soft onset is a linear filter. (A) Kymograph of *ϕ* for a pacemaker (*q*_*p*_ = 1, *ω*_0_ = 1, *N*_*p*_ = 51 of *N* = 501 cells) in a receiver with *q*_*e*_ = *−*0.05, *D* = 6; half the pacemaker and one side of the receiver are shown, the dashed line marking the pacemaker edge. (B) Time-averaged amplitude versus distance for four values of *q*_*e*_. (C) Penetration length *l* versus |*q*_*e*_|^*−*1*/*2^ (symbols, simulations; line, Eq. (8)). (D,E) Hard-onset receiver, *D* = 4, with the pacemaker switched off at *t* = 400 (dashed line): for *q*_*e*_ = 0.30 *>* 1*/*4 the oscillating domain latches and persists, for *q*_*e*_ = 0.18 *<* 1*/*4 it dies. (F) Measured latching threshold 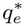 versus *D*, converging to the Maxwell point 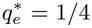, from 0.30 at *D* = 1 to 0.25 at *D* = 16. (G) Emitted signal *s* either side of the flip, offset vertically; dotted lines, the receiver’s threshold amplitude *s*_thr_ measured independently with a regular train, *s*_thr_ = 0.834. Inset, the centre manifold of the cycle at a period doubling is a Möbius band; the flip normal form is Eq. (5). (H,I) Kymographs of the excitable receiver driven by the two trains (*q*_*e*_ = *−*0.02, *D* = 4): 1:1 before the flip, 2:1 block after it; dotted line, the probe. (J) Fraction of emitted pulses that are transmitted (1 for 1:1, 1*/*2 for 2:1; the inverse of the ratio used elsewhere) and alternation of the transmitted intervals, versus the flip parameter; dotted line, the predicted block threshold *µ*\* = (1 − *s*_thr_)^2^*/κ*^2^ = 0.028, against 0.030–0.035 measured.

The *excitable* class has diverging period (hence zero frequency) and finite length, and two bifurcations achieve it. At a SNIC, the cycle already exists for *q <* 0 but a node and a saddle sit on it and block the flow. After their collision at *q* = 0, the trajectory crawls through a ghost that makes the amplitude finite while 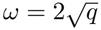 (Fig. 1C). Its normal form reads

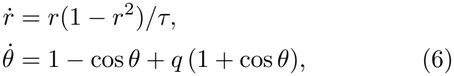

where *r, θ* are the polar coordinates corresponding to *Z* = *re*^*iθ*^. In Eq. (6) the radial factor pins *r* → 1 for *τ* ≪ 1, leaving the Ermentrout–Kopell *θ*-model on the invariant circle [30].

At a saddle homoclinic, the cycle instead grows until it touches a saddle lying off the orbit, and the period diverges logarithmically [22]. This bifurcation differs from the previous ones as it is global, and we consider the canonical Sandstede model (Eq. (6.8) in Ref. [21]):

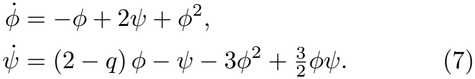

At *q* = 0 one orbit is homoclinic to the origin (Fig. 1B), so onset is at *q* = 0 and the period law 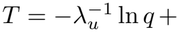 *T*_0_ has slope −1, since the unstable eigenvalue of the saddle is *λ*_*u*_ = 1 (Methods), as verified numerically (Fig. 1C). The system supplies its own second attractor, a stable node at (−3, −6) that is the receiver’s rest state. A Bogdanov–Takens model gives the same qualitative predictions (Supplementary Sections 1 and 2).

Finally, the *blue-sky catastrophe* has diverging length and period [31, 32], namely *T*∝ (*µ* − *µ*_*c*_)^*−*1*/*2^ [33] as the control parameter *µ* approaches its critical value *µ*_*c*_. It is the transition between bursting and tonic spiking in slow–fast systems, requires three variables and is treated below.

The classification has two independent levels. A quadrant describes the orbit just *above* onset and determines what the source emits. The receiver response is determined instead by its dynamical state and bifurcation geometry just *below* onset (Table 1). SNIC and saddle homoclinic share a quadrant and emit almost the same signal, yet their receivers do opposite things: one carries full-amplitude waves on a devil’s staircase, the other carries no waves at all. Source and response are therefore separate observables, and only the two together determine the class.

### A soft onset: waves receive linear filtering

A soft-onset receiver perturbed by a signal of weak or moderate amplitude 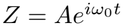 will respond to it as in the linearised version of Eq. (3) with *q* = *q*_*e*_ *<* 0, i.e., 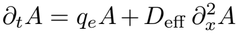. Its stationary solution decays as *e*^*−x/ℓ*^ with

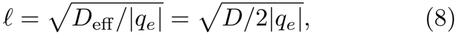

the distance travelled before damping wins. Simulations closely agree over a decade of |*q*_*e*_| (Fig. 2A–C; Supplementary Movie S2). Every cycle is transmitted at the pacemaker frequency for all *D* (Fig. 3G). The tissue loses amplitude, not rhythm, over a length that grows with coupling and diverges at onset, i.e., it is a spatial filter that preserves the time period.

**Figure 3:**
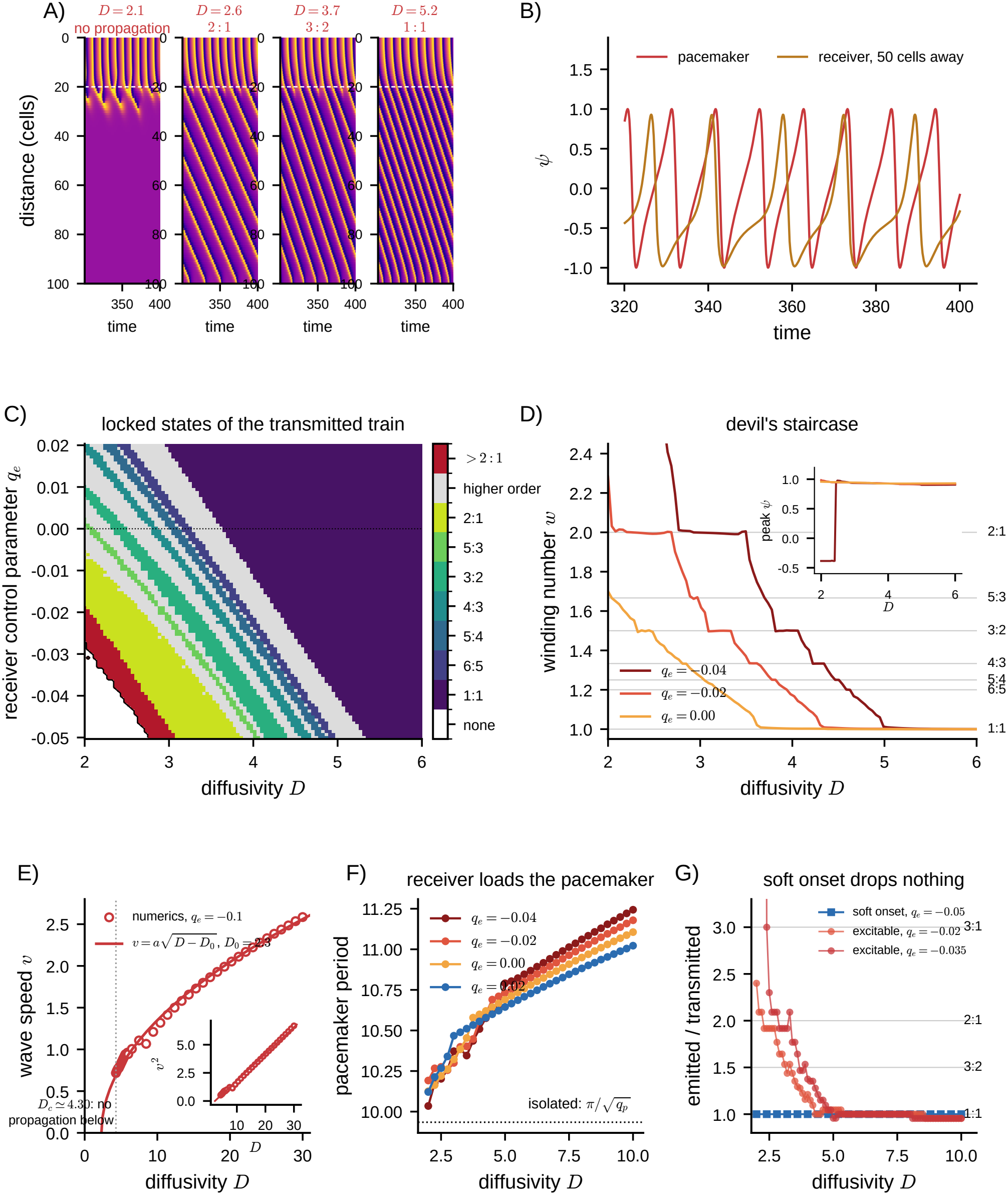
An excitable receiver divides the rhythm, on a devil’s staircase. (A) Kymographs of *ψ* for a SNIC pacemaker (*q*_*p*_ = 0.1, *N*_*p*_ = 41 of *N* = 201 cells) in a receiver with *q*_*e*_ = *−*0.035 at four couplings; half the pacemaker and one side of the receiver are shown. (B) Traces at the pacemaker and at the receiver for the 3:2 case; missed cycles leave a sub-threshold hump. (C) Locked state of the transmitted train in the (*D, q*_*e*_) plane (100 *×* 100 grid of runs of 400 time units, last 60% analysed), classified from the winding number *w*: a plateau is assigned when *w* is within 0.02 of the rational shown, “higher order” collects the remaining rationals between 1:1 and 2:1, and white, outlined, marks the region with no transmitted pulse. The dotted line is the receiver’s own onset, *q*_*e*_ = 0; above it the receiver oscillates by itself and the map records the entrainment of one oscillator by another. (D) Cuts through the map at three values of *q*_*e*_, showing the descent of *w* through the Farey sequence 2:1, 5:3, 3:2, 4:3, 5:4, 6:5, 1:1; inset, peak *ψ* at the receiver probe along the same cuts. (E) Speed of transmitted waves versus *D* for *q*_*e*_ = *−*0.1; *v*^2^ is linear in *D* (inset) and propagation stops at finite speed at *D*_*c*_ *≃* 4.3; far from threshold 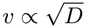 [38]. (F) Period of the pacemaker itself versus *D*, showing its slowing by the receiver, by more than ten per cent at strong coupling, the more so the more excitable the receiver. (G) Ratio of pacemaker to receiver pulses versus *D*: one throughout for a soft-onset receiver, a staircase for excitable ones.

### A hard onset latches; a period-doubled source is rectified downstream

A hard-onset receiver is bistable, its rest state coexisting with a finite-amplitude cycle for 0 *< q*_*e*_ *<* 1. It latches instead of attenuating or dividing (Fig. 2D,E; Supplementary Movies S3 and S4). A pacemaker drives a front between the resting and the oscillating state, and once that front has advanced, switching the pacemaker off changes nothing, the latched state being uniform, with zero phase spread and the pacemaker’s period. The receiver carries no wave train.

Whether or not the front advances follows from the equal-area condition for a front between two stable states [34]. The radial potential of Eq. (4) is 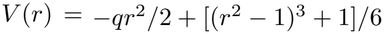, and equating *V* at the two minima gives 2*q*^3*/*2^ + 3*q* −1 = 0, with root 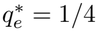.

Below 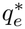 the excitation dies with the pacemaker; above it the tissue latches. The threshold approaches the equal-area value 1*/*4 of Eq. (4) as coupling grows (Fig. 2F), and front pinning on the lattice raises it at weak coupling. A bistable tissue of this kind has been built: engineered monolayers with two stable resting potentials nucleate voltage domains that grow and are separated by moving walls [35].

The period-doubling (flip) bifurcation sits in the same quadrant and is the one bifurcation here that changes the shape of the emitted train, since beyond it the pacemaker emits alternating beats of amplitude 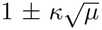 (Fig. 2G). Just beyond the flip both beats clear threshold, transmission stays 1:1, and the erased amplitude alternation reappears as an alternation of transmitted *intervals*, about two thirds as deep as the source alternation. Beyond a threshold *µ*\*, where the weak beat falls below the amplitude *s*_thr_ that a regular train needs to propagate, the weak beat fails and the transmitted train is regular again, at half the rate of the source (Fig. 2H–J; Supplementary Movies S5–S7). A period-doubled pacemaker is therefore read downstream either as latency alternans or as frequency division, depending on how strongly it drives the receiver, but never as amplitude alternans. This is alternans-induced conduction block, from the normal form alone. The modulation depth *κ* and the loading of the source by the receiver are not set by the normal form, and the block requires a scalar drive (Supplementary Section 3).

### Excitable receivers divide the rhythm

An excitable receiver (Fig. 3A) has a threshold, the saddle’s stable manifold, and a refractory period. Hence, the response is all or none, without attenuation. Instead, the receiver drops cycles as illustrated in Fig. 3B and Supplementary Movies S2 and S8: the transmitted train is a frequency-divided copy of the source at full amplitude, with a period that is a rational multiple of the source period.

Three regions organise the phase diagram in Fig. 3C of the locked state *vs* the coupling *D* and the receiver’s distance from onset *q*_*e*_. At small *D* and sufficiently negative *q*_*e*_ nothing propagates: the boundary is the propagation threshold *D*_*c*_(*q*_*e*_), which falls as *q*_*e*_ rises and vanishes as the node approaches the saddle. Just above it, waves pass at fixed amplitude but skip cycles (Fig. 3D, inset). Skipping increases at more negative *q*_*e*_ and smaller *D* (Fig. 3D), as measured by the winding number *w* (Supplementary Section 6). The winding number exceeds 2 in a narrow band, followed by a devil’s staircase of rational plateaus of *m*:*n* locking, which settles to the 1:1 ratio at large *D*. The plateaus are Arnold tongues, as for a driven circle map (Methods), and *w* descends from 2:1 to 1:1 through the Farey sequence (Fig. 3D).

Three final comments concern the connection with experiments. First, the wave speed stays finite at the propagation threshold *D*_*c*_ (Fig. 3E), with 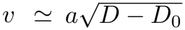 above it. Lattice discreteness gives rise to two distinct values *D*_*c*_ *> D*_0_ [36]. Failure to propagate is therefore abrupt and invisible in the speed of the waves.

Second, a short observation window introduces biases. A handful of waves tends to yield a higher *w*, because the fronts launched at start-up leave the receiver refractory for several cycles (Methods and Supplementary Section 8). Transient locking is what live imaging usually sees, and it is not the asymptotic diagram.

Finally, rational plateaus as in Fig. 3C are seen in engineered excitable tissue, where a track with a sharp corner settles into a 3:2 block, reproduced in simulation by a patch of ten cells with a threefold lower gap-junctional conductance [37]. The same preparation divides along its length when paced fast, a case we analyse below as a rectified alternans. The near field separates the two, since a staircase divides from the first cell and a rectified alternans only where the weak beat falls below threshold.

### When the rest state lies off the cycle, the receiver carries only fronts

Unlike SNIC, the rest node for a saddle homoclinic bifurcation lies off the orbit, at a finite distance from the saddle (Fig. 1B, bottom row). The interface between a running pacemaker and a resting receiver is then a front between two locally stable states.

Extensive simulations (Fig. S2A,B; Supplementary Movie S9) display only two possible outcomes for the response to the front. At weak coupling, the front is pinned by lattice discreteness and the oscillating domain never grows. Above *D* = 0.0875 it moves inward and the receiver quenches its own pacemaker. The boundary does not shift as the receiver is brought towards its onset: it sits at the same coupling (within the resolution of our grid), over a factor of 300 in |*q*_*e*_|. By contrast, the SNIC threshold moves with *q*_*e*_ (Fig. 3C).

Which direction the front runs is set by the gap, not by the bifurcation. With its distant rest node Eq. (7) quenches, whereas the Bogdanov–Takens model, with a nearer node, recruits the receiver (Fig. S2C). The line between the two is the Maxwell line of a bistable medium [34]. In none of the outcomes does a receiver cell fire in response to a single pulse, so there is no division ratio and no locking diagram.

Two properties set the two excitable members apart (Supplementary Section 9). The first is the recovery of excitability, i.e., the kick needed to fire the cell a second time. For SNIC, both the threshold and the recovery are governed by the distance to onset. The threshold is the gap between the receiver’s node and its saddle, which closes as |*q*_*e*_|^1*/*2^, and the refractory period diverges as |*q*_*e*_|^*−*1*/*2^. Its recovery can therefore be tuned to the source period 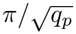, as in the staircase of Fig. 3. Below a saddle homoclinic neither quantity moves (Fig. S6). Both are fixed by the distance from the rest node to the saddle, which is global information, so this receiver has no clock and no locking diagram to sweep.

The second is that the excursion is not stereotyped. A travelling pulse needs every cell to deliver the same push to the next. Below a SNIC the invariant circle persists and attracts, so kicks of different strength and direction collapse onto one orbit. A homoclinic orbit is destroyed at onset, so the same kicks give excursions that vary by up to two orders of magnitude (Supplementary Section 9).

In sum, a saddle-homoclinic bifurcation fixes the local flow near the saddle but not where the rest node sits, which is global information. Canonical models, such as Eq. (7), supply it through their own far-field structure, and biological models, such as Morris–Lecar (Supplementary Section 10), through their kinetics far from onset, where the same front appears. The class therefore predicts that a front appears and that the gap sets its direction, but the specific outcome is model-dependent.

### Below a blue sky, a tonically spiking receiver relays bursts irregularly

Bursting pacemakers introduce another timescale. In the Gavrilov–Shilnikov–Turaev (GST) model [32] the transition from bursting to tonic spiking is a blue-sky catastrophe, with the interburst period diverging as (*µ* − *µ*_*c*_)^*−*1*/*2^ (Fig. 4B; Supplementary Movie S10). The cell is at rest below a Hopf point at *µ*_*H*_ ≃ −0.052 and spikes tonically between *µ*_*H*_ and *µ*_*c*_ = 0.2726, so the receiver just below a blue-sky onset is a tonic spiker and not a quiescent cell. We embed a bursting pacemaker (*µ*_*p*_ = 0.30) in a GST lattice with all three variables coupled and count only the bursts that travel away from it (Methods). Close to the blue-sky point, the receiver keeps a rhythm of its own (Fig. 4A,C; Supplementary Movie S11). At the median it fires about one burst for every four of the pacemaker’s, at irregular intervals, and rarely locks (Fig. 4D). Nearer the Hopf point relay is more irregular still, and most receivers keep spiking after the pacemaker stops. Quiescent receivers, *µ*_*e*_ *< µ*_*H*_, almost never relay a burst. At stronger coupling they latch onto a coexisting large oscillation, or quench the pacemaker (Fig. 4C). A tonic receiver below a blue sky is therefore an oscillator in its own right, with weakly entrained bursts.

**Figure 4:**
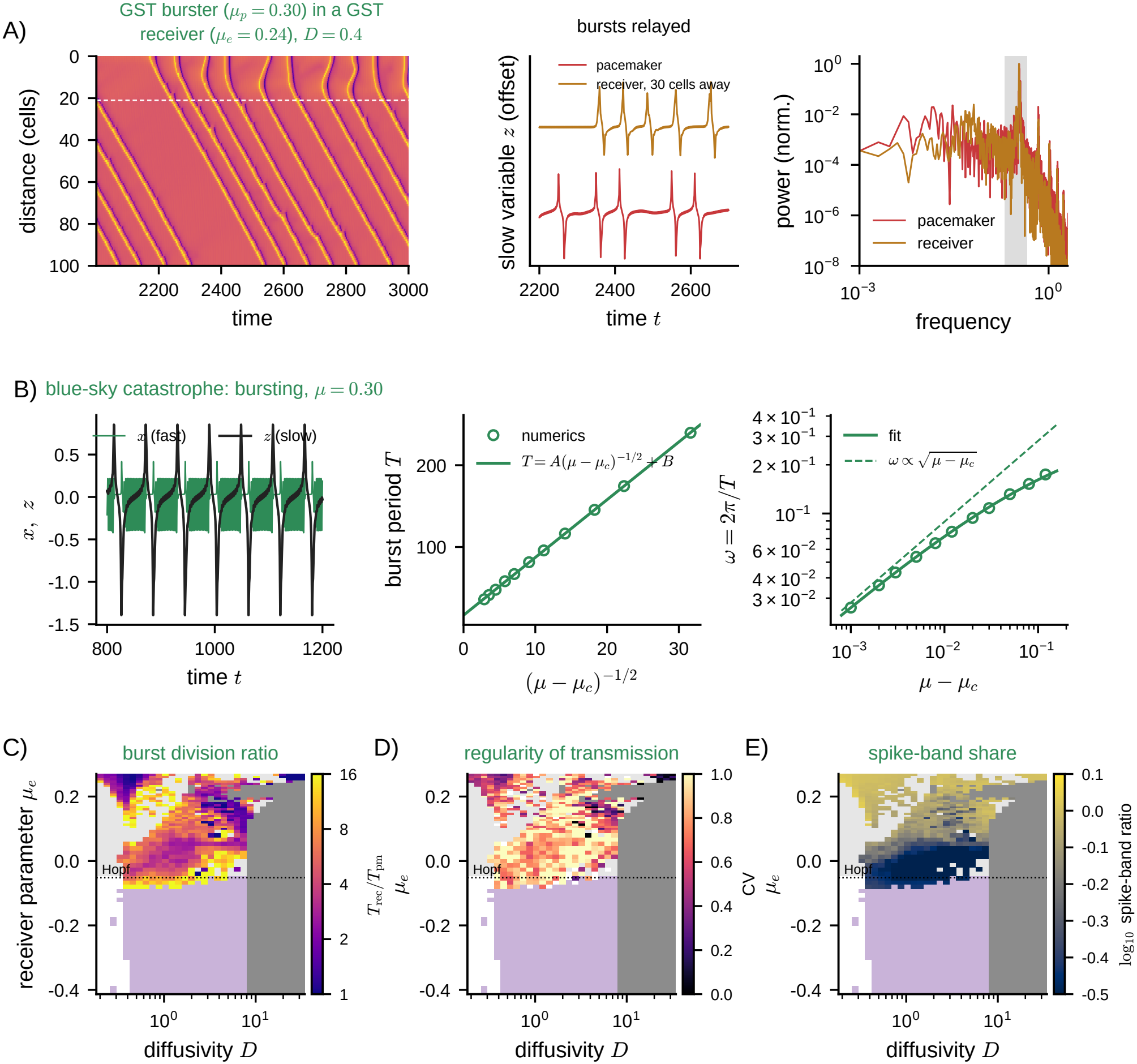
Below a blue sky, a tonically spiking receiver relays bursts irregularly. (A) Gavrilov–Shilnikov–Turaev pacemaker at *µ*_*p*_ = 0.30 in a receiver just below the blue-sky point, *µ*_*e*_ = 0.24, *D* = 0.4: kymograph of the slow variable *z* (dashed line, pacemaker edge), traces of *z* at the pacemaker and 30 cells into the receiver, and power spectra of *x* (grey band, spike band). Bursts are relayed close to 1:1 without locking. (B) Blue-sky catastrophe in the single cell: bursting trace at *µ* = 0.30; burst period versus (*µ − µ*_*c*_)^*−*1*/*2^; frequency versus *µ − µ*_*c*_. (C) Division ratio, the mean interval between outgoing bursts at the probe over that at the pacemaker, against *D* and *µ*_*e*_ (54 *×* 32 runs; Methods); dotted line, the Hopf point of the rest state. White, quiescent receiver with no burst at the probe; light grey, tonic receiver with no outgoing burst; lilac, receiver latched onto the large oscillation; dark grey, pacemaker quenched. Quiescent receivers latch above *D ≃* 0.3–0.45 and quench the pacemaker above *D ≃* 9. (D) Coefficient of variation of the transmitted intervals; median 0.70 close to the blue-sky point and 0.85 near the Hopf point. (E) Share of power in the spike band at the probe relative to the pacemaker.

A square-wave burster behaves differently. In the Hindmarsh–Rose model [39] rest gives way to bursting at finite amplitude and finite period through a canard explosion, and rest and bursting coexist over a narrow window. This is a hard onset (Supplementary Section 11). A quiescent Hindmarsh–Rose receiver held below its bistable window passes one wave per burst, keeps the slow envelope and filters the spikes, dividing the burst rhythm 2:1 far from onset and approaching 1:1 near it (Supplementary Fig. S9; Supplementary Movie S12). The envelope relay is therefore a property of square-wave bursters, and not of the blue-sky class, clearly separating the two.

### Biological models: which class(es) do they belong to?

The class of a model predicts its tissue response without an analysis of every detail of the model. To showcase the relevance of our approach, we analysed the published models of Table 2, located their onset numerically, and determined the class signature (Fig. 5A–C). Two assignments differ from the ones usually quoted: for the parameter regimes considered here, Selkov’s glycolysis and the Li–Rinzel calcium model, both commonly considered excitable, belong to the Hopf class.

**Figure 5:**
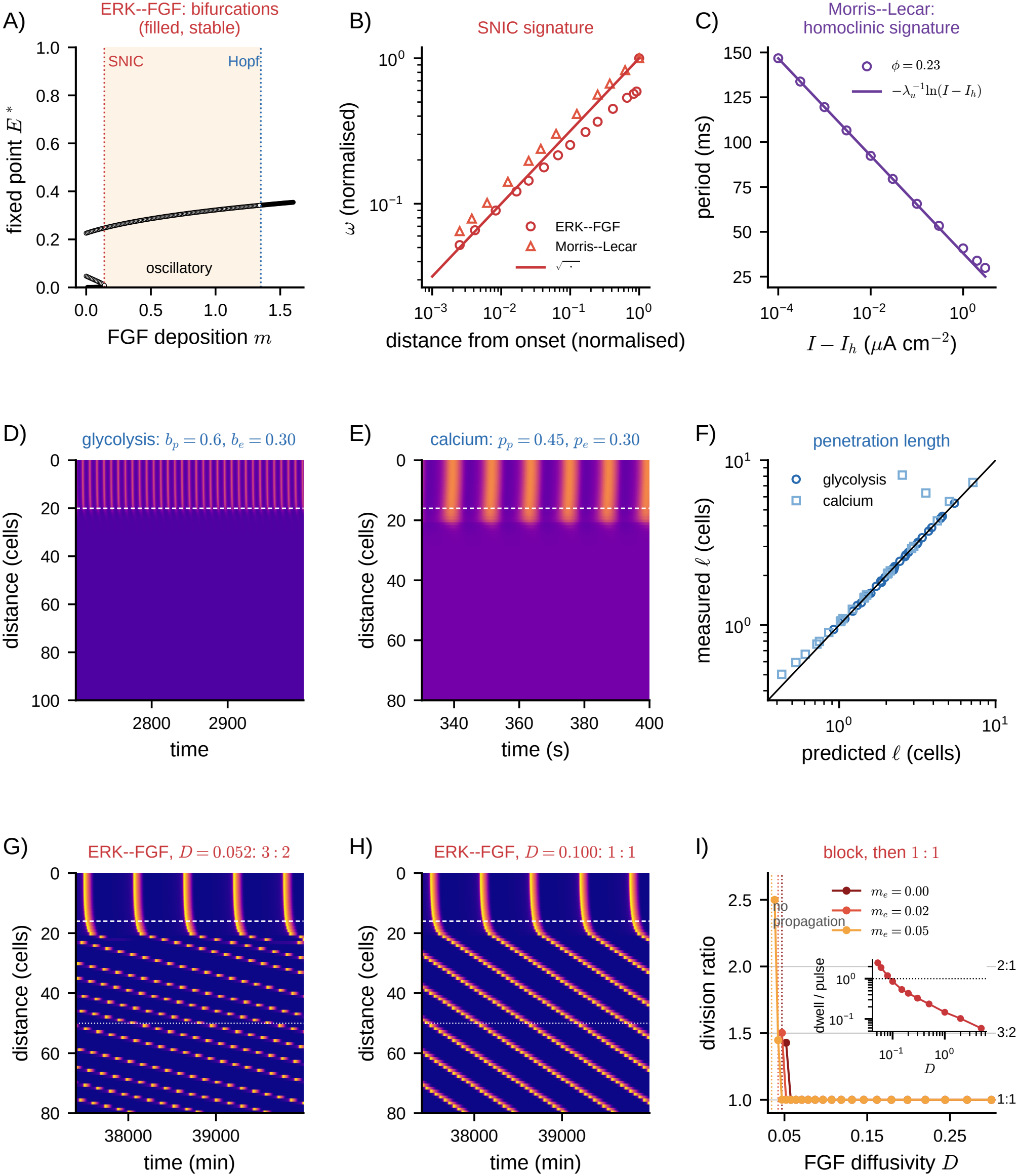
Biological models, their class, and the wave trains they produce. (A) Fixed points of the ERK–FGF–inhibitor model versus FGF deposition *m* (filled, stable; open, unstable), with the SNIC at *m*_*c*_ = 0.140 and the Hopf point at *m ≃* 1.35 bounding the oscillatory window. (B) SNIC signature: frequency versus distance from onset for the ERK model (*m − m*_*c*_) and for Morris–Lecar at *ϕ* = 0.067 (*I − I*_*SN*_), each normalised by its value at the largest distance shown, against √. (C) Homoclinic signature: period of Morris–Lecar at *ϕ* = 0.23 versus *I −I*_*h*_. (D) Glycolytic (Selkov) pacemaker, *b*_*p*_ = 0.6, in a sub-Hopf receiver, *b*_*e*_ = 0.30, *D* = 2. (E) Calcium (Li–Rinzel) pacemaker, *p*_*p*_ = 0.45 *µ*M, in a receiver at *p*_*e*_ = 0.30 *µ*M, *D* = 4. In both, the oscillation is evanescent. (F) Penetration length measured in the two models against the prediction of Eq. (9), for four couplings and seven (glycolysis) or six (calcium) receiver settings, 52 runs in all; the line is the identity. The two points above the line are within 0.015 of the Hopf point, where the tail exceeds the domain. (G,H) ERK–FGF pacemaker (*m*_*p*_ = 0.30, 41 of 161 cells) in a periphery at *m*_*e*_ = 0: at *D* = 0.052 two waves are transmitted for every three pulses and the front is saltatory; at *D* = 0.10 transmission is 1:1 and the front is continuous. Dotted line, the receiver probe. (I) Division ratio, the mean interval between transmitted pulses over that at the pacemaker, versus FGF diffusivity for three peripheral FGF levels; dotted vertical lines, the largest *D* at which no wave is transmitted. Inset, dwell time per cell divided by pulse duration, crossing unity at *D ≃* 0.09. Near the block each cell dwells more than twice its pulse duration, and the speed grows as *v ∝ D* at weak coupling [36] and as 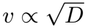 at strong coupling (Methods).

**Table 2:** Onset bifurcation of the published models used in this work, located numerically. Control parameters are the FGF deposition rate *m*, the applied current *I*, the substrate influx *b*, the IP_3_ concentration *p*, the IP_3_-receptor saturation *β*, the cyclin synthesis rate *v*_*i*_ and the blue-sky unfolding parameter *µ*. Amplitudes and periods are in the units of each model; *λ*_*u*_ is the unstable eigenvalue of the saddle. For Hindmarsh–Rose the class refers to the onset of bursting after the canard explosion.

| Model | Parameter | Onset located here | Class | Measured signature |
|---|---|---|---|---|
| ERK–FGF [12] | *m* | SNIC, *m<sub>c</sub>* = 0.140 | SNIC | *ω* ∝ (*m* − *m<sub>c</sub>*)<sup>1/2</sup> |
|  |  | Hopf, *m* ≃ 1.35 | Hopf | amplitude vanishes |
| Morris–Lecar, *ϕ* = 0.067 [40] | *I* | SNIC, *I<sub>SN</sub>* = 39.96 | SNIC | *ω* ∝ (*I* − *I<sub>SN</sub>*)<sup>1/2</sup> |
| Morris–Lecar, *ϕ* = 0.23 | *I* | homoclinic, *I<sub>h</sub>* = 35.007 | homoclinic | *T* = −*λ<sub>u</sub>*<sup>−1</sup> ln(*I* − *I<sub>h</sub>*); 11.80 vs 11.83 ms |
| Selkov glycolysis [41] | *b* | Hopf, *b* = 0.420 | Hopf | *A* = 2.1$\sqrt{b - 0.420}$; *T* = 11.9 |
|  |  | Hopf, *b* = 0.790 | Hopf | *A* = 2.7$\sqrt{0.790 - b}$; *T* = 7.4 |
| Li–Rinzel calcium [42] | *p* | Hopf, *p* = 0.3545 (*μ*M) | Hopf | *A* = 0.91$\sqrt{p - p_c}$; *T* = 12.6 s |
|  |  | subcritical, *p* = 0.6369 | fold of cycles | cycle ends at *A* = 0.28 *μ*M |
| Goldbeter–Dupont–Berridge calcium [43] | *β* | supercritical Hopf, *β<sub>H</sub>* = 0.2890 | Hopf, followed by a canard explosion | *A*: 0.12 → 0.95 *μ*M between *β<sub>H</sub>* + 5 × 10<sup>−4</sup> and *β<sub>H</sub>* + 6 × 10<sup>−4</sup> |
| Goldbeter mitotic cascade [44] | *v<sub>i</sub>* | subcritical Hopf, *v<sub>i</sub>* = 0.01192; fold of cycles, *v<sub>i</sub>* = 0.01082 | hard | cycle born with finite *A*, *T* = 21.6 min |
| Hindmarsh–Rose [39] | *I* | singular Hopf, *I<sub>H</sub>* = 1.2699, followed by a canard explosion; bursting ends at *I* ≃ 3.24 | hard | after the explosion, bursts with finite *A* and *T*; bistable over Δ*I* ≃ 0.012; Supplementary Fig. S9 |
| Gavrilov–Shilnikov–Turaev [32] | *μ* | blue sky, *μ<sub>c</sub>* = 0.2726 | blue sky | *T* ∝ (*μ* − *μ<sub>c</sub>*)<sup>−1/2</sup> |

The plural in the title of the present Section refers to the Morris–Lecar model [40], used for optogenetically driven cardiac monolayers [37], which changes class with its recovery rate *ϕ* [26]: slow recovery gives a SNIC whose frequency follows the same square-root law as the ERK model below (Fig. 5B), fast recovery a saddle-homoclinic termination whose logarithmic slope matches 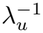 (Fig. 5C). A driven cardiac tissue can therefore lie in either class depending on the recovery kinetics set by its repolarising currents, and the two classes predict distinct failure modes: skipped beats and *m*:*n* block in the SNIC case, bistability between rest and re-entrant activity in the homoclinic one. This is a sharp prediction that can be tested in experiments. Some evidence for components of this prediction is already available, namely skipped beats and *m*:*n* block in paced cardiomyocytes [18, 45], bistability between rest and re-entry in bifurcation analyses of excitable tissue [46], and, in monolayers, two coexisting re-entrant states [47] and a gradual slowing before triggered activity ends [48]. However, we are not aware of data relating the bifurcation of the single-cell excitability dynamics (SNIC versus homoclinic) to the failure mode of driven cardiac tissue, which is the core of our prediction.

Five biochemical oscillators also appear in Table 2. The reduced ERK–FGF–inhibitor network for ERK waves in regenerating zebrafish scales [12, 49] has a localised FGF deposition rate *m* bounding the oscillatory window by a SNIC below and a Hopf point above (Fig. 5A). The lower edge is the relevant one: the low-FGF periphery is an excitable receiver and the centre a SNIC pacemaker whose period diverges as (*m*− *m*_*c*_)^*−*1*/*2^ (Fig. 5B). The Selkov model of glycolysis [28, 41] and the Li–Rinzel calcium model [42, 50] start instead at a supercritical Hopf point (Table 2). Neither has an infinite-period edge, so with these parameters the calcium receiver should be a filter and not a divider.

The claim concerns the model: other release models have SNIC edges, so the class must be located in each model rather than assumed from the word excitable. The two-pool calcium model of Goldbeter, Dupont and Berridge [43] also starts at a supercritical Hopf point, but its cycle grows abruptly just above it (Supplementary Section 14). The minimal mitotic oscillator [44] supplies the hard onset class with a biochemical member: its rest state loses stability at a subcritical Hopf point, and a finite-amplitude cycle coexists with rest down to a fold of cycles (Supplementary Section 14).

We test these assignments by embedding each pacemaker in a receiver below its own onset (Fig. 5D–I). In the Selkov and Li–Rinzel models the oscillation stays local (Fig. 5D,E; Supplementary Movie S13): every cycle is transmitted, the amplitude decays exponentially, and the decay length is a few cells at most. Equation (8) does not apply when only one species moves, here the activator or cytosolic calcium. Linearising about rest with diffusion on that species alone gives

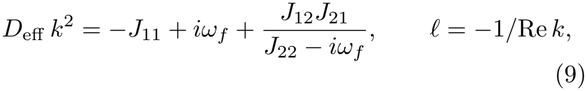

with *J* the Jacobian (Supplementary Section 12). This reproduces 52 measurements across the two models (Fig. 5F). Because the forcing is off resonance, *l* saturates near onset instead of diverging. A sub-Hopf tissue acts as a filter and cannot carry a rhythm more than a few cells: intercellular calcium waves that cross many cells need an excitable receiver or regenerative release. The same holds for NADH waves in yeast extracts [51], which are in the oscillatory regime.

The soft verdict holds only within the weakly nonlinear range of the Hopf normal form. In slow–fast systems this range can be exponentially narrow (the canard explosion [52]), and a stronger drive meets an effective threshold and refractory period, as in an excitable receiver. *Dictyostelium* shows this combination of phenomena in the signalling phase. Single cells ring below onset [53], yet a monolayer paced optogenetically every 3 min passes only every second wave beyond about 200 *µ*m [54] (Supplementary Section 13). The Goldbeter–Dupont–Berridge model behaves the same way. Embedded below its lower Hopf point, the receiver relays full-size spikes above a coupling threshold, with a broad 2:1 plateau, and below that threshold the response dies within a few cells (Supplementary Section 14). Two calcium models with the same lower bifurcation thus give opposite receivers. Relaxation shape alone does not make a receiver excitable: the repressilator is spiky far above onset but grows from a supercritical Hopf point without an explosion [55, 56], and below that point it should filter.

The mitotic oscillator tests the hard onset class. A receiver held in the upper part of its bistable window and strongly coupled latches, as in Fig. 2F (Supplementary Section 14).

The ERK model is the excitable case (Fig. 5G–I; Supplementary Movie S14). With the periphery held at zero FGF, waves fail below a critical mobility, are transmitted at 3:2 in a narrow band above it, and 1:1 thereafter, at full amplitude throughout. The transition is a block and not an attenuation. The one-to-one transmission seen in regenerating scales is consistent with the SNIC class at sufficiently high ligand mobility. Reducing FGF mobility or peripheral sensitivity should give skipped waves and then complete block, with no graded attenuation in between, whereas in the Hopf class the rhythm always gets through and only the amplitude falls. Near the block the wave is saltatory, so a wave train should appear as cells firing in turn, with gaps, rather than as a smooth front (Fig. 5G–I).

Finally, Morris–Lecar tests the two excitable members in one model. Embedded in a receiver below its own onset, the SNIC set relays a 1:1 train over two decades of coupling, whereas the homoclinic set transmits no action potential and drives a single front that leaves the tissue depolarised and latched (Supplementary Section 10).

### Inference of experimental datasets

We apply the source test to oscillators that arrest, isolated presomitic cells and the source of ERK waves in regenerating scales (Fig. 6A–F), and to one that starts, the embryonic heart. We then discuss a period-doubled source (Fig. 6G,H). Further cases are collected in Table 3 (Supplementary Section 15).

**Figure 6:**
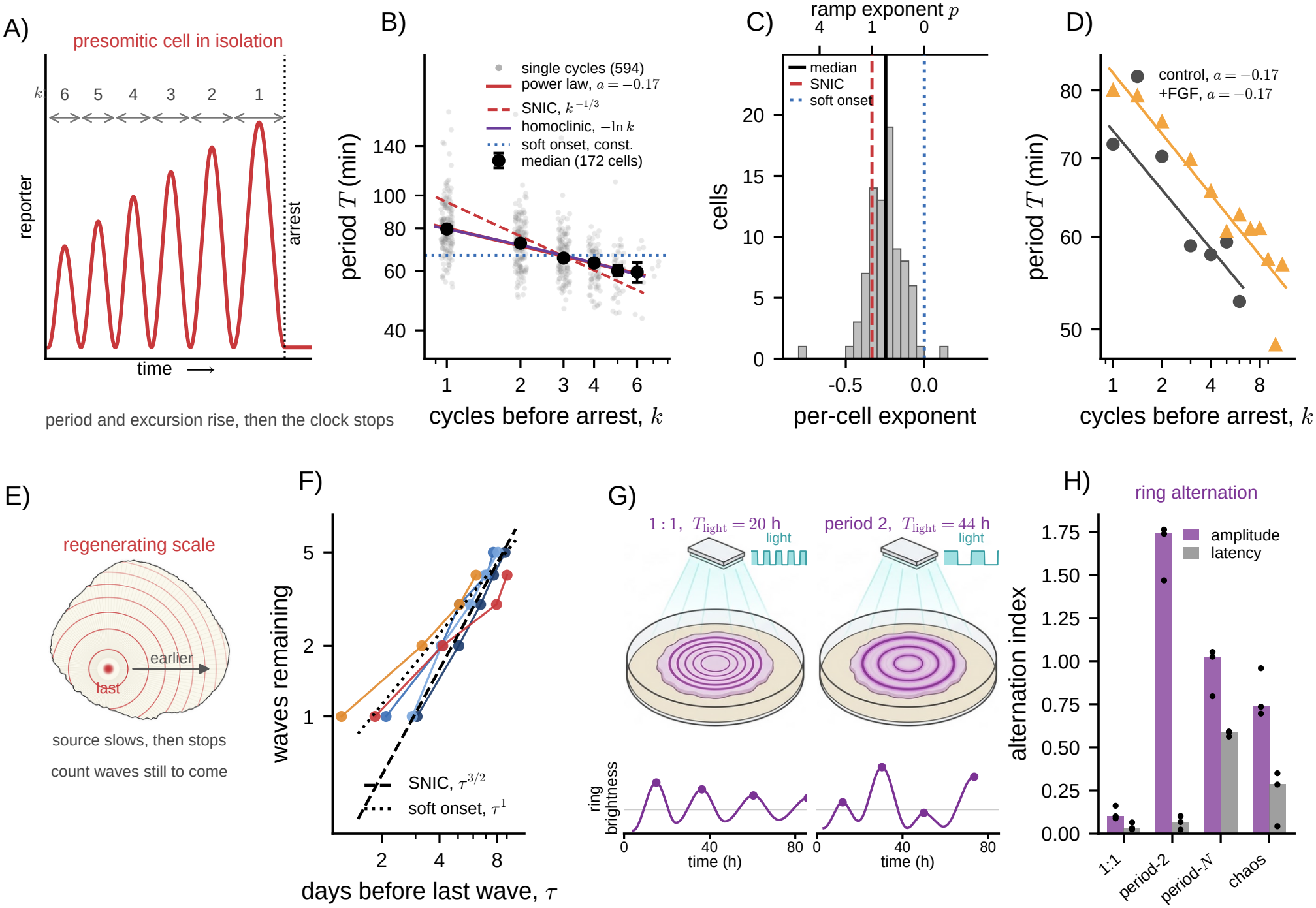
The classification tested against published data. Each row pairs a preparation with what is measured in it. (A–D) Zebrafish presomitic mesoderm cells cultured in isolation, from the data of Rohde et al. [57]. (A) A presomitic cell in isolation oscillates for a few cycles, each longer and larger than the last, and then arrests; cycles are indexed backwards from arrest, *k* = 1 being the last. (B) Median period against *k* (error bars, 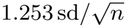 over cells), with the fitted power law, the SNIC prediction for a linear ramp (*k*^*−*1*/*3^), a logarithm, and the constant period of a soft onset. Grey, single-cycle measurements, jittered in *k*. (C) Exponents fitted cell by cell, for the 83 cells with at least four cycles; lines, the median (*−*0.25), the SNIC value for a linear ramp (*−*1*/*3) and the soft-onset value (0); the upper axis converts each exponent into the ramp exponent *p* it implies for a SNIC. (D) Control and FGF-treated cells from the second arm: the treatment adds cycles and leaves the exponent unchanged. (E,F) ERK waves in regenerating zebrafish scales, from the source data of De Simone et al. [12]. (E) A regenerating scale emits ERK waves from a central source that slows and then stops, so the rings it leaves are spaced more widely towards the last one; the observable is the number of waves still to come, *τ* days before the last. (F) Waves still to come against days before the last wave, one line per fish, with the slopes predicted by a SNIC source and by a soft-onset one. (G,H) A synthetic optogenetic repressilator in growing *E. coli* colonies, driven by periodic light, from the source data of Park et al. [64]. (G) Cells left behind the growing front stop dividing and keep their phase, so each fluorescent ring records one cycle. Entrained colonies (*T*_light_ = 20 h) lay down rings of equal brightness, period-doubled ones (*T*_light_ = 44 h) rings of alternating brightness (illustration). Below each, the ring extrema of one colony, joined by half-cosines. (H) Alternation index of successive peak heights and of the intervals between them, in four driving regimes. Bars, median of three colonies; points, the individual colonies. A period-doubled source alternates in amplitude and not in latency.

**Table 3:**
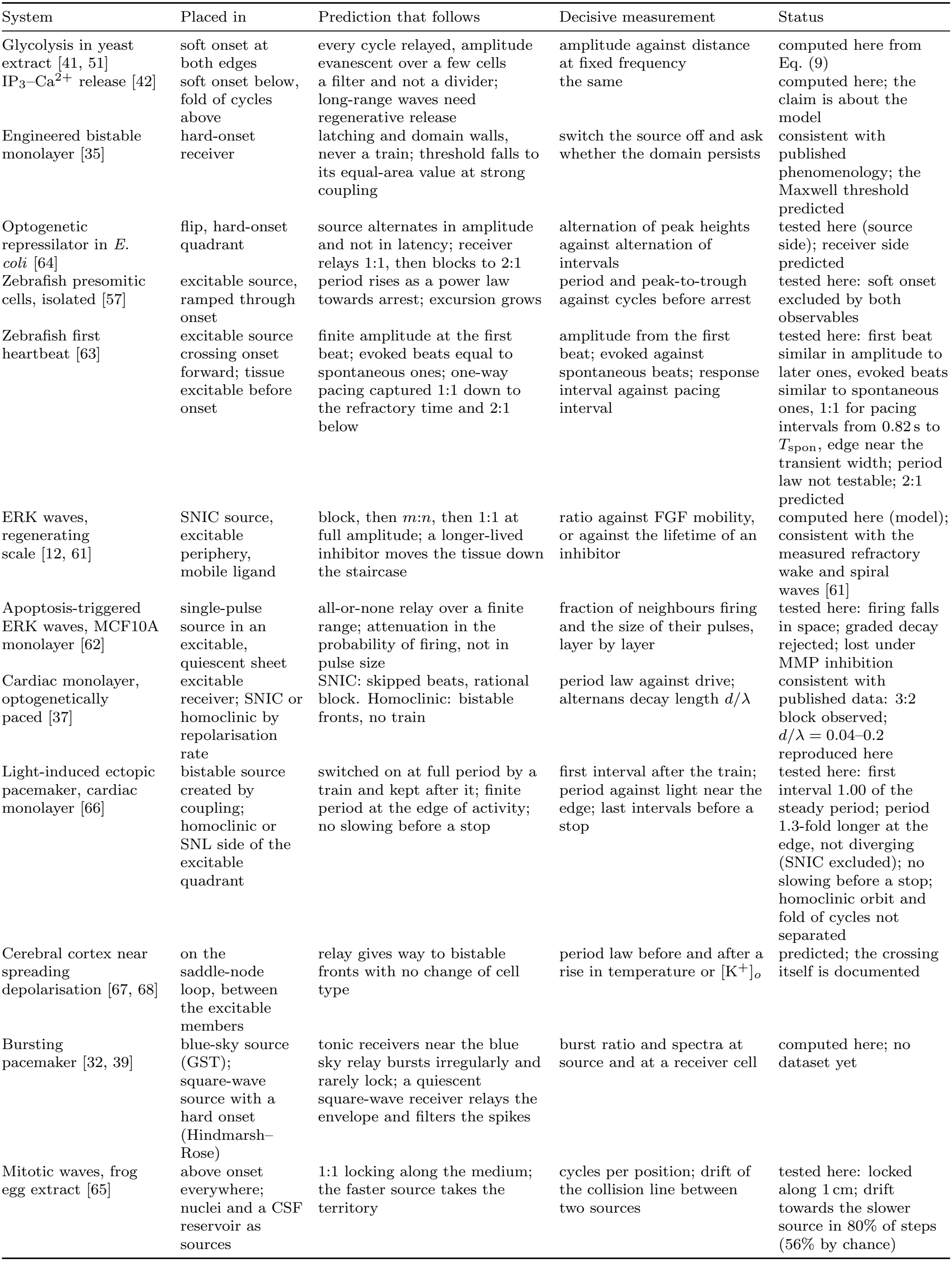
Classification scheme: applied to experimental systems. Left to right: locate the onset, take the prediction that follows from the source quadrant and from the receiver’s dynamical state and bifurcation geometry, and test it with the measurement in the fourth column. The last column separates what this work establishes from what it predicts. Rows follow the classes in the order of Table 1; the extract, above onset everywhere, comes last. Status: *tested here*, our reanalysis of published data; *computed here*, simulation of a published model; *consistent with*, published observations match without a quantitative test; *predicted*, not yet measured.

#### Signatures of oscillators that arrest

An oscillator can arrest either by diminishing its signal or slowing down, revealing its class (Supplementary Movie S15). Indexing backward from the last completed cycle, *k* = 1, 2, …, we can write d*τ/*d*k* = *T* (*q*(*τ*)), with *τ* = *t*_*f*_ − *t* the time to arrest. For a general ramp of the control parameter, *q* ∝ *τ*^*p*^, we find

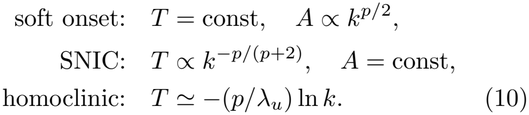

A control parameter that crosses onset transversally is locally linear, *p* = 1, which gives the SNIC exponent −1*/*3. The ramp enters the homoclinic law only through its coefficient, *p/λ*_*u*_ to leading order. The amplitude falls towards arrest for a soft onset, irrespective of the ramp, and stays finite for an excitable one.

#### Example 1: Presomitic cells exit oscillations via an excitable transition

Single zebrafish presomitic mesoderm cells cultured in isolation oscillate for a few cycles and then arrest while differentiating [57]. We analysed the published traces of 172 such cells (Fig. 6A). The period rises monotonically towards arrest, by a third over six cycles, and a constant period is excluded (Supplementary Section 16). The peak-to-trough excursion rises more than twofold towards arrest (Supplementary Fig. S14A), whereas a soft onset requires it to fall for every ramp. The exponent of the period law does not separate SNIC from saddle homoclinic (Fig. 6B,C; Supplementary Sections 16 and 17). Exogenous FGF, which changes the rate of the ramp, roughly doubles the number of cycles before arrest and leaves the period law unchanged (Fig. 6D), as Eq. (10) requires, since that law depends on the form of the ramp and not on its rate. In the spatially extended system this arrest ends the oscillatory wave trains, which a saddle homoclinic would not relay, and produces sharp somite boundaries [58, 59], without the evanescent tail of a soft onset. Taken together, these observations exclude a soft onset and place the arrest in the excitable quadrant, consistent with the infinite-period bifurcation proposed from the phase response curve [60].

#### Example 2: Tissue-wide excitable ERK waves

A central source emits ERK waves in regenerating zebrafish scales for about two weeks and then stops, and the cumulative wave count saturates [12]. Integrating the SNIC law predicts this saturation: the number of waves still to come scales as *τ*^(*p*+2)*/*2^, i.e., as *τ*^3*/*2^ for a linear ramp, against *τ* for a source of fixed period. Present data cannot separate the two (Fig. 6E,F), but imaging every few hours over the last three waves would. Evidence for the excitable classification comes from two properties measured in that tissue [61]. First, colliding ERK waves merge instead of crossing, which is the signature of a refractory wake and is consistent with the SNIC member. The homoclinic receivers of our models carry a single front and no train. Second, spiral waves occur, which needs a threshold and a recovery time and rules out a linear filter. In the same work, recovery is set by the lifetime of the inhibitors. Their transcripts live from under thirty minutes to about two hours, and the proteins, not yet characterised, probably longer. The plateaus of Fig. 3C are swept by the ratio of the receiver’s recovery time to the source period. A longer-lived inhibitor should therefore lengthen the recovery and drive transmission from 1:1 towards *m*:*n* block. This can be tested experimentally.

In starved MCF10A monolayers an apoptotic cell triggers an ERK pulse in its neighbours [62]. An excitable sheet should respond all or none, so that the probability of firing decays with distance and the pulse size does not. In the deposited tracks of 1072 isolated apoptoses the responses are bimodal, the firing probability falls much more steeply than the pulse size, and the relay ends after three to four layers. An inhibitor of the metalloproteases that release the EGFR ligand abolishes it (Supplementary Section 15).

#### Example 3: The first heartbeat is excitable

The zebrafish heart starts rather than stops, and the rate reflects noise and maturing kinetics as much as the distance to onset, so the period law cannot be resolved clearly (Supplementary Section 18). The first beats already have about three quarters of the amplitude reached an hour later [63] (Supplementary Section 18), which excludes a soft onset. The class is then determined by the receiver side. Beats evoked optogenetically before onset match spontaneous ones in amplitude and speed. One-way pacing is captured 1:1 down to an interval of 0.82 s and fails below it, at an interval comparable to the width of a beat, as the refractory period of an excitable receiver requires (Supplementary Section 5). These observations place the onset of the heartbeat among the excitable onsets.

#### Example 4: A period-doubled source and its receiver

The flip of Fig. 2G–J makes one prediction for the source and one for the receiver, and each has been measured in a different system. On the source side, the flip normal form runs the phase at a constant rate and puts the doubling in the transverse coordinate, so a period-doubled source should alternate in amplitude and not in latency. In the rings of a synthetic optogenetic repressilator in growing *E. coli* colonies [64], each ring keeps the state of the cells left behind the growing front [56], so its brightness records the amplitude of one cycle once the slow decay of the reporter is removed (Methods). In the period-doubled regime the peak heights alternate about twenty times more strongly than the intervals, while an entrained control alternates in neither (Fig. 6G,H). On the receiver side, an optogenetically paced excitable monolayer shows, in the far field, spikes of nearly equal amplitude at half the pacing rate [37]. The far-field ratio alone does not separate rectification from a 2:1 plateau of the staircase (Fig. 3). Where the division begins does. The near field is 1:1 and alternating, so beats are lost along the track and not at the interface, and the far-field division (3–6 Hz) begins where alternans appears (3.51 Hz). Our model reproduces the distance over which the alternation is erased in both cell types (Methods). The doubling belongs to the coupled track, since uncoupled islands of the same cells show no bifurcation [37].

#### Media above onset: competition instead of relay

When every cell is above onset, as in cycling frog egg extract [65], the classification predicts how sources compete rather than how they are relayed. In the deposited Cdk1 kymographs the faster of two colliding sources takes the territory (Supplementary Section 15). Over the same hours the waves change from fast phase waves to trigger waves while the extract stays above onset. Hence a trigger wave alone does not place a tissue below onset.

#### Summary

Three conclusions follow. First, the amplitude is the easier observable of the source. It excludes a soft onset in the presomitic mesoderm and in the heart, where the period law cannot be accurately resolved from present data. Second, where an excitable receiver can be observed directly (embryonic heart, MCF10A monolayer, paced cardiac monolayers), all-or-none relay and rectification confirm the class. Third, the period law excludes a constant period but, at present resolution, does not separate the two excitable members. Table 3 lists the measurement that would decide each open case.

## Discussion

The response of a tissue to a rhythm is organised by the bifurcation geometry of both the pacemaker and the receiver. The period and the amplitude of the orbit at onset determine what the source emits, while the dynamical state and bifurcation geometry of the receiver determine how the signal is processed. Most of these predictions also hold for two coupled cells (Supplementary Section 4). Removing the return coupling, as in optogenetic or electrical pacing, leaves the SNIC staircase intact, makes the homoclinic receiver respond in an all-or-none manner, and turns the soft-onset receiver into a resonator (Supplementary Section 5). Only the Maxwell point, front pinning, penetration length, saltatory propagation and wave speed require spatial extension.

The sharpest contrast lies within the excitable quadrant. SNIC and saddle homoclinic sources can emit similar signals, yet their receivers do opposite things, because a closed curve persists below a SNIC but not below a saddle homoclinic. For SNIC, the saddle-node pair on that curve sets the threshold and recovery time, which can therefore be tuned relative to the source period. For saddle homoclinic, threshold and recovery are instead set by the global geometry of the homoclinic orbit rather than by the distance to onset, leading to bistability and fronts.

We have inferred bifurcation classes from publicly available data. Near onset, the period law and the amplitude identify the source class [69]. The spatial response provides an independent check in the regimes studied here: exponential attenuation for a weakly driven Hopf receiver, skipped full-amplitude waves for SNIC, and a moving boundary of activity for the homoclinic receivers. A light-induced pacemaker in a cardiac monolayer, which starts with a finite period and stops without slowing [66], is consistent with a homoclinic or saddle-node-loop source, although a fold of cycles is not excluded (Table 3; Supplementary Section 15).

The segmentation clock is among the best characterised wave trains in development, and three independent readings point to the excitable quadrant: the arrest of single cells, the shape of its phase response curve, and the reconciliation of averaging reaggregates with winner-takes-all mixtures (Supplementary Section 17). The presomitic wave pattern also contains kinematic waves, in which cells time themselves [57, 70, 71]. In our picture, a field containing the determination front also contains relayed waves. The wave changes character on entering the anteriormost presomitic mesoderm: from kinematic to relayed, excitable, and failing below a coupling threshold. Our analysis suggests that titrating Notch should also expose the Farey sequence between 1:1 and 2:1, which has not been reported.

The cerebral cortex provides an example of a transition between the two excitable classes. The boundary is a saddle-node loop, a bifurcation of codimension two at which the saddle node on the invariant circle meets the homoclinic orbit; crossing it turns a SNIC onset into a homoclinic one [72]. A temperature rise of a few degrees [67] or an accumulation of extracellular potassium [68] can move a neuron across this boundary, showing that its class is not an attribute of a cell type but is set by physiological variables. At physiological potassium, the onset is a SNIC and the tissue relays trains; as potassium accumulates, the onset becomes homoclinic, and the same tissue should carry a front instead. Cortical spreading depolarisation is consistent with a front of this kind, accompanied by the potassium accumulation that could drive the crossing. Depolarisation block is the corresponding quenched outcome at the single-cell level, as in the Morris–Lecar receiver in Supplementary Section 10. Our classification thus adds to the reaction–diffusion picture of spreading depolarisation a dynamical explanation for the switch, at a boundary that can be located. One caution: a homoclinic onset widens the locking range of coupled inhibitory neurons [68], while our homoclinic receivers do not lock at all; those are oscillators coupled above onset, not a medium driven below it.

Our results also suggest a strategy for design. Synthetic multicellular circuits are usually specified by their topology, but topology does not fix their excitability type: three standard architectures each support both finite-frequency and vanishing-frequency onsets [73]. Thus, the same circuit, built from the same cells, can attenuate, divide, latch or pass only an envelope, depending on the location of its onset. The optogenetic repressilator in growing *E. coli* colonies [64] supplies a driven source, but its cells do not signal to one another [56]. A receiver strain held below its own onset and coupled through a diffusible signal, such as a quorum-sensing link, would provide the relay. In the period-doubled window, the receiver’s rings should be equally bright and half as many as the alternating rings of the source.

Our work can be extended in several directions. The most immediate is to two dimensions. Filtering and latching carry over, but curvature introduces an additional mechanism for propagation block. The tongue boundaries derived here therefore apply to narrow tissues and cell files, rather than directly to sheets. In sheets, these dynamics can instead give rise to target patterns and spirals [34, 38], which optogenetically controlled spiral cores in cardiac monolayers [74, 75] could test. A second direction is a more detailed analysis of noise in specific experiments. Near the propagation threshold, noise makes the penetration distance finite and broadly distributed (Supplementary Section 19). Over the few cycles that experiments observe, the locking ratio is set by the start-up transient rather than by the asymptotic diagram (Supplementary Section 8). The classification is local to the onset. Far from it, or where several bifurcations sit close together [23], a tissue can show features of more than one class, which requires additional case-by-case analysis.

Whether a given biological rhythm is generated by an oscillator, which dynamical class it belongs to, and whether it relays information are key questions for all cycling states of biological matter [69, 76]. We propose to address them with a geometric approach [77, 78] by measuring how properties of a rhythm behave as it is brought to a halt, and how the resulting signal is transmitted into a neighbouring tissue. Both measurements are within reach of current live imaging.

## Methods

### Models

Equation (2) is integrated on a lattice of *N* cells with the coupling 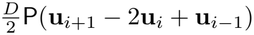 and no-flux boundaries. Here P = 1 for the planar models and the blue-sky lattice, and P = diag(1, 0) where only one species is extracellular (the Hindmarsh–Rose lattice of Supplementary Section 11, where the voltage-like variable alone is coupled, and the biochemical models). This normalisation coincides with the one-dimensional discrete Laplacian of common numerical libraries, and *D*_eff_ = *D/*2 is the diffusivity that appears in continuum formulas. The SNIC kinetics, Eq. (6), are integrated in Cartesian coordinates, 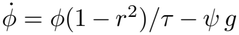, 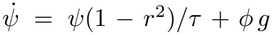 with *g* = 1 − *ϕ* + *q*(1 + *ϕ*) and *τ* = 0.05. On the circle *r* = 1 this reduces to Eq. (6). The Hopf kinetics use *ω*_0_ = 1. For the saddle-homoclinic class we use Sandstede’s system [21], Eq. (7), whose onset, eigenvalues and rest node are exact (Supplementary Section 1). The Bogdanov–Takens unfolding with a far-field cubic used in Supplementary Sections 1, 2, 4, 5, 9 and 20 is taken at *b*_2_ = −0.5 and *c* = 0.30, and at *c* = 0.36 where the gap between the rest node and the saddle is varied. The location of its homoclinic curve, its saddle quantities and its period law are verified in Supplementary Section 2. The blue-sky model is that of Gavrilov, Shilnikov and Turaev [32] with 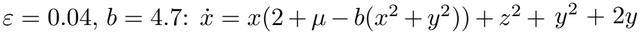,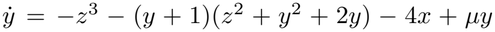, *ż* = *z*^2^(*y* + 1) + *x*^2^ − *ε*; *µ*_*c*_ = 0.27261 was located by bisection on the disappearance of the slow oscillation. The Hindmarsh–Rose model [39] uses *a* = 1, *b* = 3, *c* = 1, *d* = 5, *r* = 0.001, *s* = 4, *x*_*R*_ = −1.6. The ERK–FGF– inhibitor model [12] is 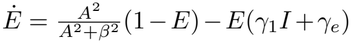, 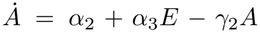, *İ* = *γ*_3_(*α*_4_*E* − *I*) with *β* = 0.35, *α*_2_ = (0.112*/*12.6) *m, α*_3_ = 3.9*/*12.6, *α*_4_ = 0.5, *γ*_1_ = 15.4*/*12.6, *γ*_2_ = 11.8*/*12.6, *γ*_3_ = *γ*_*e*_ = 0.14*/*12.6, time in minutes. The Morris–Lecar model [40] uses *C* = 20, *g*_*L*_ = 2, *g*_*Ca*_ = 4, *g*_*K*_ = 8, *E*_*L*_ = −60, *E*_*Ca*_ = 120, *E*_*K*_ = −84, *V*_1_ = −1.2, *V*_2_ = 18, *V*_3_ = 12, *V*_4_ = 17.4. Parameters for every model and every figure are collected in Supplementary Section 20; the zero-dimensional dynamics of the biological models and their agreement with the matching normal forms are shown in Figs. S17 and S18.

In Eq. (7) the onset is at *q* = 0, where the saddle at the origin has eigenvalues *λ*_*u*_ = 1 and *λ*_*s*_ = − 3, so that the saddle quantity is *σ* = − 2 *<* 0. The rest node is at (−3, −6). The geometry of the model and the meaning of *σ* are illustrated in Supplementary Fig. S1.

### Numerics

All lattice simulations use the classical fourth-order Runge–Kutta scheme (RK4) with Δ*t* = 0.01 (SNIC, Hopf) and 0.002 (homoclinic). The Hindmarsh–Rose lattice is integrated with explicit Euler and Δ*t* = 0.01 (0.005 for the kymographs of Supplementary Fig. S9A). Elsewhere explicit Euler is used only where indicated, for the two-cell runs of Supplementary Sections 4 and 5 and to reproduce earlier runs. Note that explicit Euler applied to a rotation of angular frequency *ω*_0_ increases the amplitude at a rate 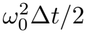. For *ω*_0_ = 20, Δ*t* = 0.01 this is a spurious growth rate of 2, which turns a receiver held at *q*_*e*_ = 0 into an oscillatory one. Hence runs in the Hopf class must use small *ω*_0_Δ*t* or a higher-order scheme. Initial conditions place the receiver at its rest state and the pacemaker on (or near) its cycle. Ordinary differential equations for scaling laws were integrated with the same scheme and Δ*t* = 0.005–0.02. Periods were measured from upward zero crossings after discarding the first 30–50% of each run, with runs long enough to contain at least ten periods at the slowest point.

### Measures of transmission

The ratio of pacemaker to receiver pulses is the ratio of the numbers of upward crossings of *ψ* = 0 at the pacemaker centre and at a receiver cell 30 cells from the pacemaker edge (*x* = *N/*4), counted over the last 60% of a run of 400 time units. The winding number *w* is the slope of the unwrapped Hilbert phase at the pacemaker against that at the receiver, and it is the measure used for the map and the cuts of Fig. 3. Cells with a peak *ψ* below 0.5 at the probe, or with no crossing at all, are marked as carrying no transmitted pulse. The two measures, and a third used for bursts, are compared in Supplementary Section 6. Wave speed was obtained by following one front across 45 receiver cells through the chain of its upward crossings and fitting arrival time against position. Penetration lengths were fitted to the logarithm of the time-averaged amplitude between 5 and 180 cells from the pacemaker edge.

### Hard-onset receiver and the flip

The measured latching threshold falls from 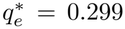 at *D* = 1 to 0.254 at *D* = 16. Beyond the flip and below the block, the transmitted interval alternation reaches 0.18 of the mean while the source amplitude alternation is 0.28; beyond the block it returns to 10^*−*3^. The flip source is applied as a prescribed signal at one end of the receiver rather than as an embedded oscillating domain. The reason is that the flip acts on a cycle that already exists and has no rest state to embed. As a result, the receiver does not load the source, and the measured block threshold *µ*\*, the value of *µ* above which the weak beat of the doubled source fails to propagate, is an upper bound on the embedded one. The result also depends on the drive being a scalar, as a voltage or a ligand is. A period-doubled domain coupled to the receiver through both components of the normal form transmits its phase. The receiver then follows every beat with an interval alternation that grows with *µ* and never blocks.

### Decay of an alternans

The receiver of Fig. 2H–J is driven at one end by the flip signal at *µ* = 0.16, *D* = 4, *q*_*e*_ = − 0.02, and the alternation index of the peak heights is measured cell by cell over the last half of a run of 2500 time units. The decay length *d* is the distance at which that index falls to half its value at the driven cell, and *λ* = *vT* is measured from the arrival times of the transmitted train. We repeated the measurement with the radial relaxation time *τ* of Eq. (6) raised from 0.05 to 0.2, which lowers the receiver’s normal contraction rate 2*/τ* from 40 to 10. This moves *d* from 2 to 14 cells and *d/λ* from 0.036 to 0.26. The measured values are 0.04 and 0.2 in engineered and iPSC-derived cells [37].

### Alternation indices of the optogenetic repressilator

Ring extrema for three colonies in each of four driving regimes were taken from the source data of Fig. 5d(III) of Park et al. [64], which reports each extremum as a time and a fluorescence. Maxima are the odd-indexed extrema of each trace. A linear trend was removed from the sequence of peak heights and from the sequence of intervals between peaks, to absorb the decay of reporter signal and the slowing of the colony front. The alternation index is the mean absolute successive difference of the detrended sequence divided by the mean of the original. The index is reported for each colony and summarised by the median of the three. The traces of Fig. 6G join the extrema of colony 1 in the entrained and period-doubled regimes by half-cosines. The medians are 1.74 (amplitude) against 0.07 (latency) in the period-doubled regime, 0.10 against 0.03 in the entrained control, 1.03 against 0.59 in the higher-order regime and 0.74 against 0.28 in the chaotic one.

### Measured boundaries of the locking diagram

For the SNIC receiver of Fig. 3, the propagation threshold is *D*_*c*_ = 2.73 at *q*_*e*_ = −0.05 and 2.40 at *q*_*e*_ = −0.04, and the window closes for *q*_*e*_ ≳−0.03. By area, and with a tolerance of 0.02 on *w*, the 1:1 plateau occupies 47% of the window, 2:1 about 10% and the higher-order rationals a further 22%. Over tolerances from 0.01 to 0.05 the first two change by less than a percentage point, while the last ranges from 27% to 14%. The transmitted wave speed is *v* ≃ 0.7 cell spacings per time unit at *D*_*c*_ for *q*_*e*_ = −0.1, and above threshold 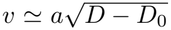 with *D*_0_ = 2.3. Loading by the receiver slows the pacemaker from 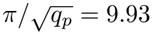 in isolation to 11.2 at *D* = 10 (Fig. 3F).

### Continuum limit

The refinement test holds the physical medium, pacemaker size and diffusivity fixed while the cell spacing is divided by *f* : *N*→*f* (*N*−1)+1, *D*→ *f*^2^*D*, Δ*t*→Δ*t/f*^2^ to keep the diffusive Courant number fixed, kinetics unchanged. Results are in Supplementary Section 7.

### Transients

Runs of 50 time units analysed over their last 60%, i.e., over about three pacemaker periods including the fronts launched by the initial condition, give ratios that exceed the asymptotic ones. For *q*_*e*_ = − 0.02, *D* = 5 the transient winding number is 2.6 and the asymptotic ratio is 1:1. For *D* = 3.3 they are 5.1 and 3:2. All ratios and maps reported here are asymptotic.

### Outcome maps of Supplementary Figs. S2 and S9

For the homoclinic pacemaker of Eq. (7) (Fig. S2A,B; *N* = 201, *N*_*p*_ = 41, *q*_*p*_ = 0.01, runs of 400 time units, RK4 with Δ*t* = 0.002) a cell is counted as active when its excursion from the receiver’s rest node exceeds 0.2. The pacemaker is alive if the standard deviation of *x* at its centre over the last 20% of the run exceeds 0.1; the receiver is recruited if the same holds at the probe cell 30 cells from the pacemaker edge; it is pinned if the pacemaker is alive, the probe is silent and the active region has not grown beyond the pacemaker. The front speed is 30 cells divided by the difference between the first activation times of the cells 30 and 60 cells from the pacemaker edge. Excursions at the probe are counted as upward crossings of the level midway between the focus and the saddle of the pacemaker, and their coefficient of variation is that of the intervals between them. For the Hindmarsh–Rose lattice (*N* = 161, *N*_*p*_ = 41, *I*_*p*_ = 3, explicit Euler with Δ*t* = 0.01, runs of 45 000 time units, first 35% discarded, so that about 54 bursts are analysed per run) bursts and envelope pulses are upward crossings of the signal smoothed over 25 time units (i.e., about two spike intervals), at a level 0.5 above the rest value of a distant cell. The division ratio is the mean interval between envelope pulses at the receiver divided by the mean interval between bursts at the pacemaker. It is continuous and, unlike a ratio of counts, is not quantised by the length of the run. The spike-band power is the fraction of the spectral power at 0.05 *< f <* 0.15.

### Homoclinic outcome maps

The maps of Fig. S2C, for the Bogdanov–Takens geometry, cover 0.02 ≤ *D* ≤ 3 and −0.09≤ *q*_*e*_≤− 0.002 on 44 ×44 grids of runs of 1000 time units. The outcomes at the two values of the gap between the receiver’s rest node and its saddle are given in Supplementary Section 2.

### Bursting lattice

The blue-sky pacemaker of Fig. 4 (41 cells at *µ*_*p*_ = 0.30, *ε* = 0.04, *b* = 4.7) sits at the centre of a receiver of 160 cells on each side held at *µ*_*e*_; half of the domain is integrated, with no-flux ends, all three variables coupled and RK4 with Δ*t* = 0.005. A burst is a downward crossing of *z* =−0.8, which the bursting orbit reaches and the tonic and large orbits do not. The probe sits 30 cells from the pacemaker edge. A burst at the probe counts as outgoing when it reaches the cell 10 closer to the pacemaker before the cell 10 further away; the rest come back from the far end and are discarded. The division ratio is the mean interval between outgoing bursts at the probe divided by that at the pacemaker, a run is locked when the number of pacemaker bursts per outgoing burst agrees to 2% in the two halves of the window, and the spike band is 0.2 *< f <* 0.45 (Fig. 4E). Runs last 18 000 time units: bursts are counted over 6000 *< t <* 15 000, the pacemaker is then switched off and persistence is checked until the end. The map covers 54 values of *µ*_*e*_ in [−0.40, 0.267], spaced 0.0067 above *µ*_*e*_ = 0.10 and more widely below, and 32 values of *D* in [0.2, 32]. Twenty-four points rerun with half the time step, a receiver twice as long or twice the duration give the same outcome in 71 of 72 cases and the same locked ratio in 69. Caveats, and the Hindmarsh–Rose lattice, are in Supplementary Section 11.

### ERK lattice

With the periphery at *m*_*e*_ = 0, waves fail below *D*_*c*_≃0.05 and are transmitted at 3:2 in a narrow band above it. Transmitted pulses reach *E*≃ 0.76 against 0.80 at the pacemaker. At *D* = 0.052 each cell dwells 141 min before exciting its neighbour, while its own pulse lasts 57 min. Dwell time falls below pulse duration at *D* ≃0.09. The speed follows *v* ∝ *D*^0.95^ for *D*≤ 0.5 and *v*∝ *D*^0.56^ at larger *D*. Penetration lengths in the two Hopf-class models are 0.9–5.5 cells (glycolytic) and 0.5–8 cells (calcium), for couplings from *D* = 1 to 8 and up to a distance 0.015 from the Hopf point.

### Apoptosis-triggered waves

Tracked single-cell ERK-KTR series with hand-annotated apoptoses were taken from the source data of Gagliardi et al. [62] (Mendeley Data doi:10.17632/kd3n5k784m.2). Neighbour layers are graph distances on the Delaunay triangulation of nuclei at the frame of nuclear shrinkage; nulls are random cells at the same time, and the same position at a shifted time; the likelihood comparison uses the measured null distribution as the noise kernel. Details, exclusions and nulls are in Supplementary Section 15.

### Analysis of the published single-cell data

Period and intensity traces were taken from the deposited analysis files of Rohde et al. [57] (CC-BY). For the in vitro arm we kept the longest contiguous run of scored cycles in each cell (172 cells), indexed cycles backwards from the last completed one, and pooled by index using medians, retaining indices represented in at least eight cells (*k*≤ 6). Excursion is the scored maximum minus the following minimum. Power law, logarithm and constant were fitted to the same pooled points (on log *T* against log *k* for the first, on *T* against log *k* for the second) and compared by residual normalised by the mean.

Confidence intervals are from 2000 bootstrap resamples over cells, refitting the pooling each time. Per-cell exponents were fitted independently in cells with at least four cycles. For the FGF arm, periods were taken as successive differences of curated peak times, with the same procedure and a threshold of five cells per index. The pooled period exponent is −0.17 with a bootstrap interval over cells of [− 0.21, −0.12], and the per-cell median is −0.245 with interquartile range [− 0.31, −0.19]. A constant period is worse than a power law by a factor of 91 in residual, and a power law and a logarithm give 7.7× 10^*−*4^ against 8.4× 10^*−*4^. The unbinned fit of Supplementary Section 16 uses all 594 cycles, a log-normal error and one random intercept per cell, maximising the exact compound-symmetric likelihood. The within-cell estimator quoted beside it regresses ln *T* on ln *k* after removing each cell’s mean, with a cluster-robust error. Model comparison by AIC is carried out on ln *T* for every candidate so that the forms are compared under one error model. The excursion rises 2.2-fold towards arrest with exponent −0.50. The peak grows 1.15-fold while the trough changes by 1%. The FGF arm gives −0.167 over six resolvable cycles in control cells and −0.172 over eleven in treated cells. The survivorship simulation returns a pooled exponent of −0.22 ± 0.02 and a per-cell median of − 0.333± 0.009 from a true −1*/*3, over 400 realisations.

### Analysis of the ERK wave counts

Cumulative wave counts were taken from the source data of Fig. 2g and Fig. 4c of De Simone et al. [12] (five scales, five fish, imaged at roughly daily intervals for 19 days). Emission times are bracketed by consecutive observations and were taken as the midpoint of the bracket, so each carries an uncertainty of about half a day. Waves remaining were regressed on time to the last wave in logarithms, separately for each fish because the arrest times differ. Pooling across fish mixes those offsets and is not informative. The per-fish exponents are 1.52, 1.52, 1.22, 0.83 and 0.82. Expressed as intervals, the same data give a pooled exponent of −0.43 with a bootstrap interval over fish of [−0.70, +0.02], and a constant interval is worse by a factor of four in residual.

### First heartbeats

Beat times, prominences and widths for 39 zebrafish embryos, the raw whole-heart Δ*F/F* traces, the optogenetic stimulation trials and the pacing summaries were taken from the source data of Jia et al. [63], with their definition of onset. The drive is inferred by inverting the interval statistics of a noisy quadratic integrate-and-fire model, whose moments are computed exactly. The inversion is tested on simulated embryos with a known linear ramp. Details and nulls are in Supplementary Section 18.

### Extract waves

Cdk1-FRET kymographs were taken from the deposit of Puls et al. [65] (Zenodo doi:10.5281/zenodo.10583185). Collision lines between wave sources were located as maxima of the arrival-time profile of each wave. Details and nulls are in Supplementary Section 15.

### Light-induced pacemaker

Optical recordings of Teplenin et al. [66] were taken from the Dryad deposit (doi:10.5061/dryad.dz08kpsbh) and binned to 640 *µ*m pixels. Waves are peaks of the field-averaged signal. Each is assigned to the pacing electrode, located from the 1-Hz control recording of the same monolayer, or to the patch, by the position of its earliest-activating pixels. Trains are followed along the cycle length stated in the file name, and a train counts as switching the patch on when at least four waves follow it within 4 s. Details are in Supplementary Section 15.

## Code availability

Simulation and analysis code (Python, NumPy and Numba) reproducing every figure and table, with the derived tables used in the data sections, will be deposited on Zenodo before publication and is available from the corresponding author.

## Data availability

No new experimental data were generated. The reanalysed data are the deposited analysis files of Rohde et al. [57] (github.com/EPFL-TOP/WSC_NotebooksPaper), the source data of De Simone et al. [12] (Figs. 2g and 4c), the source data of Park et al. [64] (Fig. 5d), the tracked ERK-KTR series of Gagliardi et al. [62] (Mendeley Data doi:10.17632/kd3n5k784m.2), the kymographs of Puls et al. [65] (Zenodo doi:10.5281/zenodo.10583185), the source data of Jia et al. [63] (Supplementary Tables of that article), the single-cell traces of Sgro et al. [53] (supplementary data of that article), the photoactivation movies of Ford et al. [54] (UCL Research Data Repository doi:10.5522/04/21360975) and the optical recordings of Teplenin et al. [66] (Dryad doi:10.5061/dryad.dz08kpsbh). Derived tables are deposited with the code.

## Acknowledgements

We thank the authors of the reanalysed datasets for depositing them in usable form. A.M. acknowledges support from the QBio Junior Research Chair programme of ENS-PSL. This research was funded by the Swiss National Science Foundation (SNSF) grant 232831 to A.M. M.V. was supported by the NIH BRAIN Initiative grant U19NS137920.

## Author contributions

A.M. and M.V. conceived the study. A.D.S. performed initial investigations of the ERK model along with S.D.T. and participated in the initiation of the project. A.M. performed all analytical and numerical calculations and wrote the manuscript. M.V. supervised the work. All authors participated in discussions.

## References

[1] K. J. Tomchik and P. N. Devreotes. Adenosine 3’,5’-monophosphate waves in Dictyostelium discoideum: a demonstration by isotope dilution–fluorography. Science, 212:443–446, 1981. doi: 10.1126/science.6259734.

[2] Thomas Gregor, Koichi Fujimoto, Noritaka Masaki, and Satoshi Sawai. The onset of collective behavior in social amoebae. Science, 328:1021–1025, 2010. doi: 10.1126/science.1183415.

[3] J. Lechleiter, S. Girard, E. Peralta, and D. Clapham. Spiral calcium wave propagation and annihilation in Xenopus laevis oocytes. Science, 252:123–126, 1991. doi: 10.1126/science.2011747.

[4] Michael J. Berridge, Peter Lipp, and Martin D. Bootman. The versatility and universality of calcium signalling. Nature Reviews Molecular Cell Biology, 1:11–21, 2000. doi: 10.1038/35036035.

[5] Jeremy B. Chang and James E. Ferrell. Mitotic trigger waves and the spatial coordination of the Xenopus cell cycle. Nature, 500:603–607, 2013. doi: 10.1038/nature12321.

[6] Victoria E. Deneke, Anna Melbinger, Massimo Vergassola, and Stefano Di Talia. Waves of Cdk1 activity in S phase synchronize the cell cycle in Drosophila embryos. Developmental Cell, 38:399–412, 2016.

[7] Massimo Vergassola, Victoria E. Deneke, and Stefano Di Talia. Mitotic waves in the early embryogenesis of Drosophila: bistability traded for speed. Proceedings of the National Academy of Sciences, 115:E2165–E2174, 2018.

[8] Charisios D. Tsiairis and Alexander Aulehla. Self-organization of embryonic genetic oscillators into spatiotemporal wave patterns. Cell, 164:656–667, 2016.

[9] Alexis Hubaud, Ido Regev, Jan M. Skotheim, and Olivier Pourquié. Excitable dynamics and Yap-dependent mechanical cues drive the segmentation clock. Cell, 171:668–682, 2017.

[10] Marina Sanaki-Matsumiya, Mitsuhiro Matsuda, Nicola Gritti, Fumio Nakaki, James Sharpe, Vikas Trivedi, and Miki Ebisuya. Periodic formation of epithelial somites from human pluripotent stem cells. Nature Communications, 13:2325, 2022.

[11] Toru Hiratsuka, Yoshihisa Fujita, Honda Naoki, Kazuhiro Aoki, Yuji Kamioka, and Michiyuki Matsuda. Intercellular propagation of extracellular signal-regulated kinase activation revealed by in vivo imaging of mouse skin. eLife, 4:e05178, 2015. doi: 10.7554/eLife.05178.

[12] Alessandro De Simone, Maya N. Evanitsky, Luke Hayden, Ben D. Cox, Julia Wang, Valerie A. Tornini, Jianhong Ou, Anna Chao, Kenneth D. Poss, and Stefano Di Talia. Control of osteoblast regeneration by a train of Erk activity waves. Nature, 590:129–133, 2021.

[13] Lendert Gelens, Graham A. Anderson, and James E. Ferrell. Spatial trigger waves: positive feedback gets you a long way. Molecular Biology of the Cell, 25:3486–3493, 2014.

[14] Victoria E. Deneke and Stefano Di Talia. Chemical waves in cell and developmental biology. Journal of Cell Biology, 217:1193–1204, 2018.

[15] Stefano Di Talia and Massimo Vergassola. Waves in embryonic development. Annual Review of Biophysics, 51:327–353, 2022.

[16] Felix E. Nolet, Alexandra Vandervelde, Arno Vanderbeke, Liliana Piñeros, Jeremy B. Chang, and Lendert Gelens. Nuclei determine the spatial origin of mitotic waves. eLife, 9:e52868, 2020. doi: 10.7554/eLife.52868.

[17] Oshri Afanzar, Garrison K. Buss, Tim Stearns, and James E. Ferrell. The nucleus serves as the pacemaker for the cell cycle. eLife, 9:e59989, 2020. doi: 10.7554/eLife.59989.

[18] Michael R. Guevara, Leon Glass, and Alvin Shrier. Phase locking, period-doubling bifurcations, and irregular dynamics in periodically stimulated cardiac cells. Science, 214:1350–1353, 1981.

[19] Leon Glass. Synchronization and rhythmic processes in physiology. Nature, 410:277–284, 2001.

[20] José Jalife and Gordon K. Moe. Effect of electrotonic potentials on pacemaker activity of canine Purkinje fibers in relation to parasystole. Circulation Research, 39:801–808, 1976.

[21] Yuri A. Kuznetsov. Elements of Applied Bifurcation Theory. Springer, New York, 3rd edition, 2004.

[22] John Guckenheimer and Philip Holmes. Nonlinear Oscillations, Dynamical Systems, and Bifurcations of Vector Fields. Springer, New York, 1983.

[23] Eugene M. Izhikevich. Dynamical Systems in Neuroscience: The Geometry of Excitability and Bursting. MIT Press, Cambridge, MA, 2007.

[24] Michael C. Cross and Pierre C. Hohenberg. Pattern formation outside of equilibrium. Reviews of Modern Physics, 65:851–1112, 1993.

[25] A. L. Hodgkin. The local electric changes associated with repetitive action in a non-medullated axon. J. Physiol., 107:165–181, 1948. doi: 10.1113/jphysiol.1948.sp004260.

[26] John Rinzel and G. Bard Ermentrout. Analysis of neural excitability and oscillations. In Christof Koch and Idan Segev, editors, Methods in Neuronal Modeling, pages 135–169. MIT Press, 1989.

[27] Albert Goldbeter and Lee A. Segel. Control of developmental transitions in the cyclic AMP signalling system of Dictyostelium discoideum. Differentiation, 17:127–135, 1980. doi: 10.1111/j.1432-0436.1980.tb01090.x.

[28] Albert Goldbeter. Biochemical Oscillations and Cellular Rhythms. Cambridge University Press, Cambridge, 1996.

[29] Maria Luisa Saggio, Dakota Crisp, Jared M. Scott, Philippa Karoly, Levin Kuhlmann, Mitsuyoshi Nakatani, Tomohiko Murai, Matthias Dümpelmann, Andreas Schulze-Bonhage, Akio Ikeda, Mark Cook, Stephen V. Gliske, Jack Lin, Christophe Bernard, Viktor Jirsa, and William C. Stacey. A taxonomy of seizure dynamotypes. eLife, 9:e55632, 2020. doi: 10.7554/eLife.55632.

[30] G. Bard Ermentrout and Nancy Kopell. Parabolic bursting in an excitable system coupled with a slow oscillation. SIAM Journal on Applied Mathematics, 46:233–253, 1986.

[31] Dmitry V. Turaev and Leonid P. Shilnikov. On a blue sky catastrophe. Doklady Mathematics, 51: 404–407, 1995.

[32] Nikolai K. Gavrilov and Andrey L. Shilnikov. Example of a blue sky catastrophe. American Mathematical Society Translations, Series 2, 200:99–105, 2000.

[33] Andrey Shilnikov, Leonid Shilnikov, and Dmitry Turaev. Blue-sky catastrophe in singularly perturbed systems. Moscow Mathematical Journal, 5: 269–282, 2005.

[34] Alexander S. Mikhailov. Foundations of Synergetics I: Distributed Active Systems. Springer, Berlin, 2nd edition, 1994.

[35] Harold M. McNamara, Rajath Salegame, Ziad Al Tanoury, Haitan Xu, Shahinoor Begum, Gloria Ortiz, Olivier Pourquié, and Adam E. Cohen. Bioelectrical domain walls in homogeneous tissues. Nature Physics, 16:357–364, 2020.

[36] James P. Keener. Propagation and its failure in coupled systems of discrete excitable cells. SIAM Journal on Applied Mathematics, 47:556–572, 1987.

[37] Harold M. McNamara, Stephanie Dodson, Yi-Lin Huang, Evan W. Miller, Björn Sandstede, and Adam E. Cohen. Geometry-dependent arrhythmias in electrically excitable tissues. Cell Systems, 7:359–370, 2018.

[38] John J. Tyson and James P. Keener. Singular perturbation theory of traveling waves in excitable media (a review). Physica D, 32:327–361, 1988.

[39] James L. Hindmarsh and R. M. Rose. A model of neuronal bursting using three coupled first or-der differential equations. Proceedings of the Royal Society of London B, 221:87–102, 1984.

[40] Catherine Morris and Harold Lecar. Voltage oscillations in the barnacle giant muscle fiber. Biophysical Journal, 35:193–213, 1981.

[41] E. E. Sel’kov. Self-oscillations in glycolysis. 1. A simple kinetic model. European Journal of Bio-chemistry, 4:79–86, 1968.

[42] Yue-Xian Li and John Rinzel. Equations for InsP3 receptor-mediated [Ca2+]i oscillations derived from a detailed kinetic model: a Hodgkin–Huxley like formalism. Journal of Theoretical Biology, 166: 461–473, 1994.

[43] Albert Goldbeter, Geneviève Dupont, and Michael J. Berridge. Minimal model for signal-induced Ca2+ oscillations and for their frequency encoding through protein phosphorylation. Proceedings of the National Academy of Sciences USA, 87:1461–1465, 1990. doi: 10.1073/pnas.87.4.1461.

[44] Albert Goldbeter. A minimal cascade model for the mitotic oscillator involving cyclin and cdc2 kinase. Proceedings of the National Academy of Sciences USA, 88:9107–9111, 1991. doi: 10.1073/pnas.88.20.9107.

[45] Harold Bien, Lihong Yin, and Emilia Entcheva. Calcium instabilities in mammalian cardiomyocyte networks. Biophys. J., 90:2628–2640, 2006. doi:10.1529/biophysj.105.063321.

[46] Teresa R. Chay and Young Seek Lee. Studies on re-entrant arrhythmias and ectopic beats in excitable tissues by bifurcation analyses. J. Theor. Biol., 155:137–171, 1992. doi: 10.1016/S0022-5193(05)80593-4.

[47] Marvin G. Chang, Daisuke Sato, Enno de Lange, Jong-Hwan Lee, Hrayr S. Karagueuzian, Alan Garfinkel, James N. Weiss, and Zhilin Qu. Bi-stable wave propagation and early afterdepolarization-mediated cardiac arrhythmias. Heart Rhythm, 9:115–122, 2012. doi: 10.1016/j.hrthm.2011.08.014.

[48] Marvin G. Chang et al. Dynamics of early afterdepolarization-mediated triggered activity in cardiac monolayers. Biophys. J., 102:2706–2714, 2012. doi: 10.1016/j.bpj.2012.05.011.

[49] Alessandro De Simone, Maya N. Evanitsky, Luke Hayden, Ben D. Cox, Julia Wang, Valerie A. Tornini, Jianhong Ou, Anna Chao, Kenneth D. Poss, and Stefano Di Talia. Mathematical modeling of Erk activity waves in regenerating zebrafish scales. Biophysical Journal, 120:4287–4297, 2021.

[50] Gary W. De Young and Joel Keizer. A single-pool inositol 1,4,5-trisphosphate-receptor-based model for agonist-stimulated oscillations in Ca2+ concentration. Proceedings of the National Academy of Sciences, 89:9895–9899, 1992.

[51] Sune Danø, Preben Graae Sørensen, and Finn Hynne. Sustained oscillations in living cells. Nature, 402:320–322, 1999.

[52] Eric Benoît, Jean-Louis Callot, Francine Diener, and Marc Diener. Chasse au canard. Collect. Math., 31–32:37–119, 1981.

[53] Allyson E. Sgro, David J. Schwab, Javad Noorbakhsh, Troy Mestler, Pankaj Mehta, and Thomas Gregor. From intracellular signaling to population oscillations: bridging size- and time-scales in collective behavior. Molecular Systems Biology, 11: 779, 2015. doi: 10.15252/msb.20145352.

[54] Hugh Z. Ford, Angelika Manhart, and Jonathan R. Chubb. Controlling periodic long-range signalling to drive a morphogenetic transition. eLife, 12: e83796, 2023. doi: 10.7554/eLife.83796.

[55] Michael B. Elowitz and Stanislas Leibler. A synthetic oscillatory network of transcriptional regulators. Nature, 403:335–338, 2000. doi: 10.1038/35002125.

[56] Laurent Potvin-Trottier, Nathan D. Lord, Glenn Vinnicombe, and Johan Paulsson. Synchronous long-term oscillations in a synthetic gene circuit. Nature, 538:514–517, 2016. doi: 10.1038/nature19841.

[57] Laurel A. Rohde, Arianne Bercowsky-Rama, Guillaume Valentin, Sundar R. Naganathan, Ravi A. Desai, Petr Strnad, Daniele Soroldoni, and Andrew C. Oates. Cell-autonomous timing drives the vertebrate segmentation clock’s wave pattern. eLife, 13:e93764, 2024.

[58] Nathan P. Shih, Paul François, Emilie A. Delaune, and Sharon L. Amacher. Dynamics of the slowing segmentation clock reveal alternating two-segment periodicity. Development, 142:1785–1793, 2015. doi: 10.1242/dev.119057.

[59] Wilke H. M. Meijer, Virginia Andrade, Suzan Stelloo, Wouter M. Thomas, Marek J. van Oostrom, Balaji Srinivasan, Dimitri Fabreges, Sita Venkataraman, Sonja D. C. Weterings, Jan-Daniël de Leede-Scheven, Eveline F. Ilcken, Kim T. J. Peters, Michiel Vermeulen, and Katharina F. Sonnen. Spatiotemporal proteomics reveals dynamic antiparallel gradients shaping signalling waves. Nature Communications, 17, 2026. doi: 10.1038/s41467-026-78911-0.

[60] Paul Gerald L. Sanchez, Victoria Mochulska, Christian Mauffette Denis, Gregor Mönke, Takehito Tomita, Nobuko Tsuchida-Straeten, Yvonne Petersen, Katharina Sonnen, Paul François, and Alexander Aulehla. Arnold tongue entrainment reveals dynamical principles of the embryonic segmentation clock. eLife, 11:e79575, 2022.

[61] Coline Coudeville, Tristan Guyomar, Julie Allamand, Franka Voigt, and Alessandro De Simone. Transcriptional feedback of Erk signaling waves in zebrafish scale regeneration. bioRxiv, page 2025.11.19.689292, 2025.

[62] Paolo Armando Gagliardi, Maciej Dobrzyński, Marc-Antoine Jacques, Coralie Dessauges, Pascal Ender, Yannick Blum, Robert M. Hughes, Andrew R. Cohen, and Olivier Pertz. Collective ERK/Akt activity waves orchestrate epithelial homeostasis by driving apoptosis-induced survival. Dev. Cell, 56:1712–1726, 2021.

[63] Bill Z. Jia, Yitong Qi, J. David Wong-Campos, Sean G. Megason, and Adam E. Cohen. A bioelectrical phase transition patterns the first vertebrate heartbeats. Nature, 622:149–155, 2023. doi: 10.1038/s41586-023-06561-z.

[64] Jung Hun Park, Gábor Holló, and Yolanda Schaerli. From resonance to chaos by modulating spatiotemporal patterns through a synthetic optogenetic oscillator. Nature Communications, 15: 7284, 2024. doi: 10.1038/s41467-024-51626-w.

[65] Owen Puls, Daniel Ruiz-Reynés, Franco Tavella, Minjun Jin, Yeonghoon Kim, Lendert Gelens, and Qiong Yang. Spatial heterogeneity accelerates phase-to-trigger wave transitions in frog egg extracts. Nat. Commun., 15:10455, 2024.

[66] Alexander S. Teplenin, Nina N. Kudryashova, Rupamanjari Majumder, Antoine A. F. de Vries, Alexander V. Panfilov, Daniël A. Pijnappels, and Tim De Coster. Atypical collective oscillatory activity in cardiac tissue uncovered by optogenetics. eLife, 14:RP107072, 2026. doi: 10.7554/eLife.107072.

[67] Janina Hesse, Jan-Hendrik Schleimer, Nikolaus Maier, Dietmar Schmitz, and Susanne Schreiber. Temperature elevations can induce switches to homoclinic action potentials that alter neural encoding and synchronization. Nature Communications, 13:3934, 2022.

[68] Louisiane Lemaire, Mahraz Behbood, Jan-Hendrik Schleimer, and Susanne Schreiber. Fitting bifurcation structure, not voltage traces: a biophysically inspired derivation of reduced neuron models exemplified by potassium dynamics. eLife (reviewed preprint), 14:RP108270, 2025. doi: 10.7554/eLife.108270.1.

[69] Minjun Jin, Franco Tavella, Shiyuan Wang, and Qiong Yang. In vitro cell cycle oscillations exhibit a robust and hysteretic response to changes in cytoplasmic density. Proceedings of the National Academy of Sciences, 119:e2109547119, 2022.

[70] Isabel Palmeirim, Domingos Henrique, David Ish-Horowicz, and Olivier Pourquié. Avian hairy gene expression identifies a molecular clock linked to vertebrate segmentation and somitogenesis. Cell, 91:639–648, 1997.

[71] Daniele Soroldoni, David J. Jörg, Luis G. Morelli, David L. Richmond, Johannes Schindelin, Frank Jülicher, and Andrew C. Oates. A doppler effect in embryonic pattern formation. Science, 345:222–225, 2014.

[72] Janina Hesse, Jan-Hendrik Schleimer, and Susanne Schreiber. Qualitative changes in phase-response curve and synchronization at the saddle-node-loop bifurcation. Physical Review E, 95:052203, 2017.

[73] Pau Rué and Jordi Garcia-Ojalvo. Gene circuit designs for noisy excitable dynamics. Mathematical Biosciences, 231:90–97, 2011.

[74] Rupamanjari Majumder, Iolanda Feola, Alexander S. Teplenin, Antoine A. F. de Vries, Alexander V. Panfilov, and Daniel A. Pijnappels. Optogenetics enables real-time spatiotemporal control over spiral wave dynamics in an excitable cardiac system. eLife, 7:e41076, 2018.

[75] Sayedeh Hussaini, Sarah L. Lädke, Johannes Schröder-Schetelig, Vishalini Venkatesan, Raul A. Quiñonez Uribe, Claudia Richter, Rupamanjari Majumder, and Stefan Luther. Dissolution of spiral wave’s core using cardiac optogenetics. PLoS Computational Biology, 19:e1011660, 2023.

[76] Joseph R. Pomerening, Eduardo D. Sontag, and James E. Ferrell. Building a cell cycle oscillator: hysteresis and bistability in the activation of Cdc2. Nature Cell Biology, 5:346–351, 2003.

[77] Keisuke Ishihara, Arghyadip Mukherjee, Elena Gromberg, Jan Brugués, Elly M. Tanaka, and Frank Jülicher. Topological morphogenesis of neuroepithelial organoids. Nature Physics, 19:177–183, 2023.

[78] Woonyung Hur, Arghyadip Mukherjee, Luke Hayden, Ziqi Lu, Anna Chao, Noah P. Mitchell, Sebastian J. Streichan, Massimo Vergassola, and Stefano Di Talia. Topological interactions drive the first fate decision in the Drosophila embryo. Nature Physics, 21:632–643, 2025. doi: 10.1038/s41567-025-02796-x.

