## Supplementary Note for "Geometry of critical oscillators determines the fate of signalling wave trains"


#### Contents



| | | |
|---|---|---|
| **1** | **The saddle-homoclinic model and its exact properties** | **2** |
| **2** | **A second geometry: the Bogdanov–Takens unfolding** | **4** |
| **3** | **The flip normal form and the Möbius band** | **5** |
| **4** | **Toy model with two coupled cells** | **6** |
| **5** | **One-way drive: entrainment maps for optogenetic pacing** | **8** |
| **6** | **Measures of the division ratio** | **10** |
| **7** | **Locking diagram under lattice refinement** | **10** |
| **8** | **Transient against asymptotic locking** | **11** |
| **9** | **Excursion geometry and propagation in the homoclinic arrays** | **11** |
| **10** | **Morris–Lecar pacemaker in a Morris–Lecar receiver** | **14** |
| **11** | **Bursting sources: the Gavrilov–Shilnikov–Turaev lattice and the Hindmarsh–Rose burster** | **15** |
| **12** | **Penetration length when a single species diffuses** | **17** |
| **13** | **A relaxation receiver in Dictyostelium** | **18** |
| **14** | **Two biochemical models from Goldbeter's monograph** | **20** |
| **15** | **Analysis of three published datasets** | **21** |
| **16** | **Ramp shape and the backward-indexed exponent** | **25** |
| **17** | **Application of the classification to the vertebrate segmentation clock** | **27** |
| **18** | **Locating a noisy bifurcation without assuming the ramp** | **29** |
| **19** | **Noise at the propagation threshold** | **31** |
| **20** | **Models and parameters** | **32** |

### 1 The saddle-homoclinic model and its exact properties

A saddle homoclinic is a global bifurcation. A loop is a property of the return of the saddle's unstable manifold and not of the flow near a point. Hence there is no local normal form for it, in the sense that there is one for an Andronov–Hopf or a saddle node, and the model has to be chosen rather than derived. We choose Sandstede's system [1], Eq. (7) of the main text,

$$\dot{\phi} = -\phi + 2\psi + \phi^2, \qquad \dot{\psi} = (2 - q)\,\phi - \psi - 3\phi^2 + \tfrac{3}{2}\phi\psi, \tag{S1}$$

because the properties that define the class are exact in it and a single parameter takes it through the bifurcation.

*The saddle.* The origin is an equilibrium for every $q$, with Jacobian $\left(\begin{smallmatrix} -1 & 2 \\ 2-q & -1 \end{smallmatrix}\right)$ and eigenvalues $-1 \pm \sqrt{4 - 2q}$. It is a saddle for all $q < 2$, so it is present on both sides of onset, as the excitable picture requires. At $q = 0$, $\lambda_u = 1$ and $\lambda_s = -3$ exactly, so the saddle quantity is $\sigma = -2 < 0$ and the saddle index $\nu = 3 > 1$. This is the simple attracting case of the Andronov–Leontovich theorem, which gives a stable cycle.

*The loop.* At $q = 0$ the Cartesian leaf $H(\phi, \psi) = \phi^2(1 - \phi) - \psi^2$ is invariant, which we verify numerically as $|\dot{H}| < 2.8 \times 10^{-16}$ at two thousand points of $H = 0$, and one of its orbits is homoclinic to the origin. Hence onset is exactly at $q = 0$ and requires no bisection.

*The rest state.* The remaining equilibria are the roots of $3\phi^2 + 7\phi - (6 - 4q) = 0$ with $\psi = (\phi - \phi^2)/2$: an unstable focus at $(2/3, 1/9)$ inside the loop, which the pacemaker leaves, and a stable node at $(-3, -6)$, which is the receiver's rest state. The model therefore contains its own second attractor, and no term has to be added to obtain a receiver.

*The period law.* With $\lambda_u = 1$ the prediction $T = -\lambda_u^{-1} \ln q + T_0$ has slope $-1$ and contains no fitted parameter. Measured over $3 \times 10^{-6} \leq q \leq 10^{-2}$ the fit gives $-0.9961$, an error of 0.4%, with $r = -0.999994$ (Fig. 1C of the main text).

*The gap.* The distance from the rest node to the saddle is 6.73, set by the global structure of the model rather than by the unfolding, and it changes by 0.4% over a factor of 100 in $|q_e|$. It sets the receiver's excitability threshold. As discussed in Section 9, it cannot be tuned by bringing the tissue towards onset.

*The geometry.* Figure S1 illustrates these properties. At $q = 0$ the invariant curve contains the loop, the branch of the unstable manifold that leads from the saddle to the rest node, and the incoming branch of the stable manifold (Fig. S1A). For $q \neq 0$ the stable and unstable manifolds of the saddle no longer meet. On a section $\Sigma$ across the loop, the unstable manifold returns at a distance $\mu$ from the stable one, with $\mu \simeq 0.58\,q$ close to onset. For $q < 0$ it returns outside the stable manifold and leaves for the rest node. For $q > 0$ it returns inside and winds onto a stable cycle (Fig. S1B).

The saddle quantity has a geometric meaning. The divergence of Eq. (S1) is $-2 + \tfrac{7}{2}\phi$, which equals $\sigma = \lambda_u + \lambda_s$ at the saddle. Hence $\sigma$ is the rate at which areas change there, and $\sigma < 0$ means that they shrink: contraction along the stable direction is stronger than expansion along the unstable one. As a result, an orbit that enters the neighbourhood of the saddle at a distance $d_{\text{in}}$ from the stable manifold leaves it at a distance $d_{\text{out}} \propto d_{\text{in}}^{\nu}$ from the unstable one, with $\nu = |\lambda_s|/\lambda_u$ (Fig. S1C). Close to the loop, the map of $\Sigma$ onto itself after one turn therefore reads $d_{n+1} = \mu + a\,d_n^{\nu}$, where $d$ is the distance from the stable manifold. We measure $\nu = 2.99$ at $q = 0$ (Fig. S1D, inset). Since $\nu > 1$, the map is flat near $d = 0$. For $\mu > 0$ it has a fixed point at $d^* \simeq \mu$, where its slope is smaller than one, and this fixed point is the stable cycle. For $\sigma > 0$, i.e., $\nu < 1$, the slope would exceed one and the cycle would be unstable. Finally, the time spent near the saddle grows as $-\lambda_u^{-1} \ln d_{\text{in}}$ (Fig. S1E). With $d^* \propto q$, this yields the period law $T = -\lambda_u^{-1} \ln q + T_0$.

*In space.* Embedding the pacemaker ($q_p = 0.01$, 41 of 201 cells) in a receiver held below its own onset gives two outcomes over 1936 runs spanning two and a half decades of coupling and of $|q_e|$ (Fig. S2A,B; Supplementary Movie S9). Below $D = 0.0875$ the front is pinned by lattice discreteness and the oscillating domain does not grow. Above it the front propagates inward and the receiver quenches its own pacemaker. The boundary lies at the same coupling for every $q_e$ we

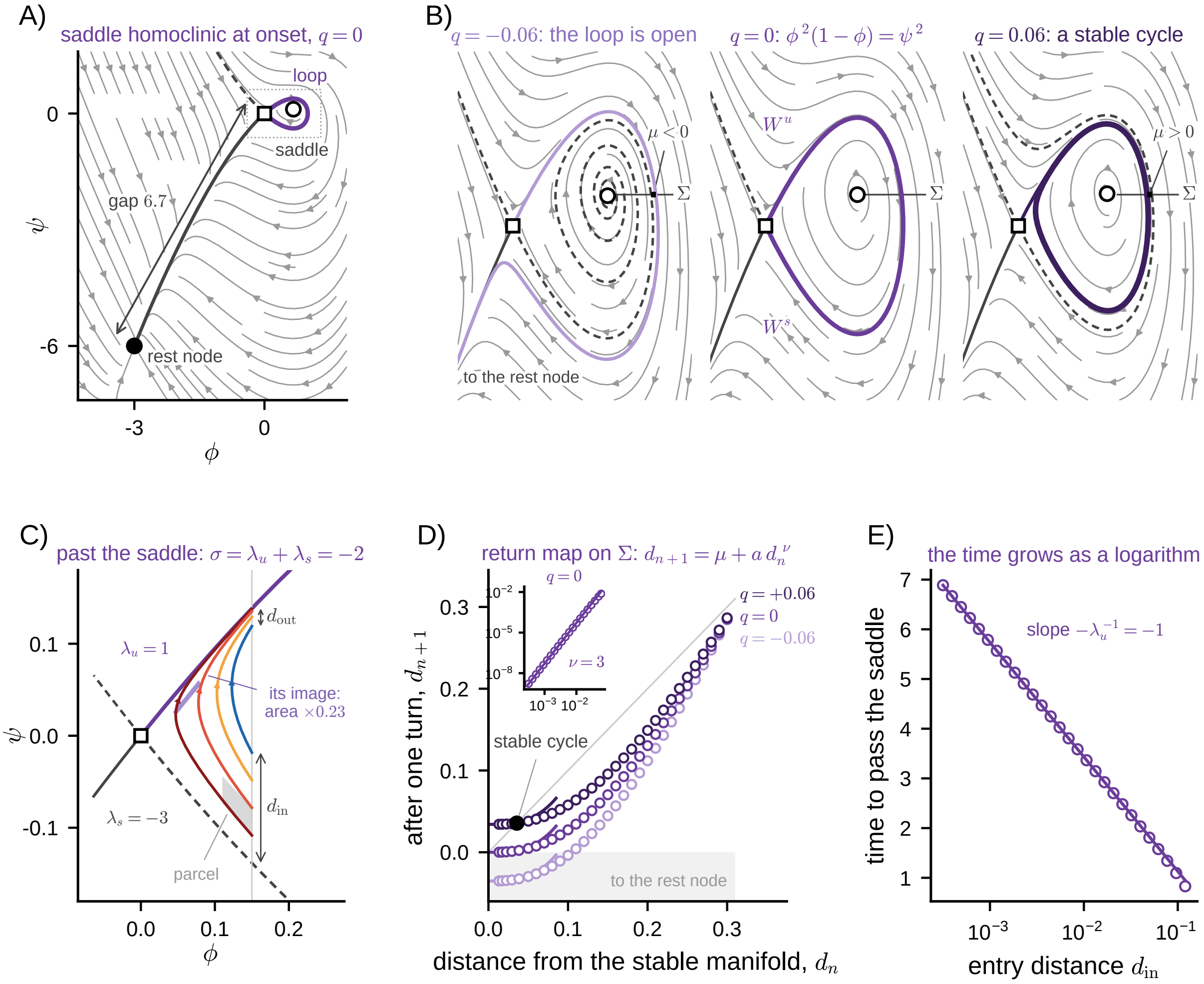


**Figure S1: Geometry of the saddle-homoclinic model, Eq.** (S1)**.** Grey, streamlines; filled circle, stable node; open circle, unstable focus; square, saddle. (A) Phase plane at $q = 0$. The loop (purple), the branch of the unstable manifold that leads to the rest node (solid line) and the incoming branch of the stable manifold (dashed line) lie on the invariant curve $\phi^2(1 - \phi) = \psi^2$. The rest node lies at a distance 6.7 from the saddle. Dotted box, the region shown in B. (B) Unstable manifold $W^u$ (solid, coloured) and stable manifold $W^s$ (dashed) of the saddle at $q = -0.06$, 0 and 0.06. $\Sigma$ is the section $\psi = 1/9$, $\phi > 2/3$, and the black bar on it is the splitting between the two manifolds, $\mu = -0.035$ and 0.034. For $q < 0$ the stable manifold comes out of the focus and the unstable one leaves for the rest node. For $q > 0$ the unstable manifold winds onto the stable cycle (thick line). (C) Passage past the saddle at $q = 0$. Four orbits cross the line $\phi = 0.15$ at distances $d_{\mathrm{in}} = 0.03$, 0.06, 0.09 and 0.12 from $W^s$ and cross it again at $d_{\mathrm{out}} = 4.5 \times 10^{-4}$, $3.1 \times 10^{-3}$, $9.1 \times 10^{-3}$ and $1.9 \times 10^{-2}$ from $W^u$. A parcel of initial conditions (grey) is shown with its image after 0.85 time units (purple), whose area is 0.23 of the original. (D) Return map on $\Sigma$, where $d$ is the distance from $W^s$, positive inside the loop. Symbols, numerical integration; lines, $\mu + a\, d^3$ with the measured $\mu$ and $a = 52$ fitted at $q = 0$; grey line, identity. Filled circle, the stable cycle at $q = 0.06$, where the slope of the map is 0.12. In the shaded band the orbit returns outside $W^s$ and leaves for the rest node. Inset, the map at $q = 0$ on logarithmic axes, with fitted exponent 2.99. (E) Time between the two crossings in C against $d_{\mathrm{in}}$. Symbols, numerical integration; line, $-\lambda_u^{-1} \ln d_{\mathrm{in}}$ plus a constant. The fitted slope is $-1.000$.

simulated, over a factor of 300. No run transmitted a periodic response to a cell 30 cells into the receiver. We find no wave train at any coupling or excitability.

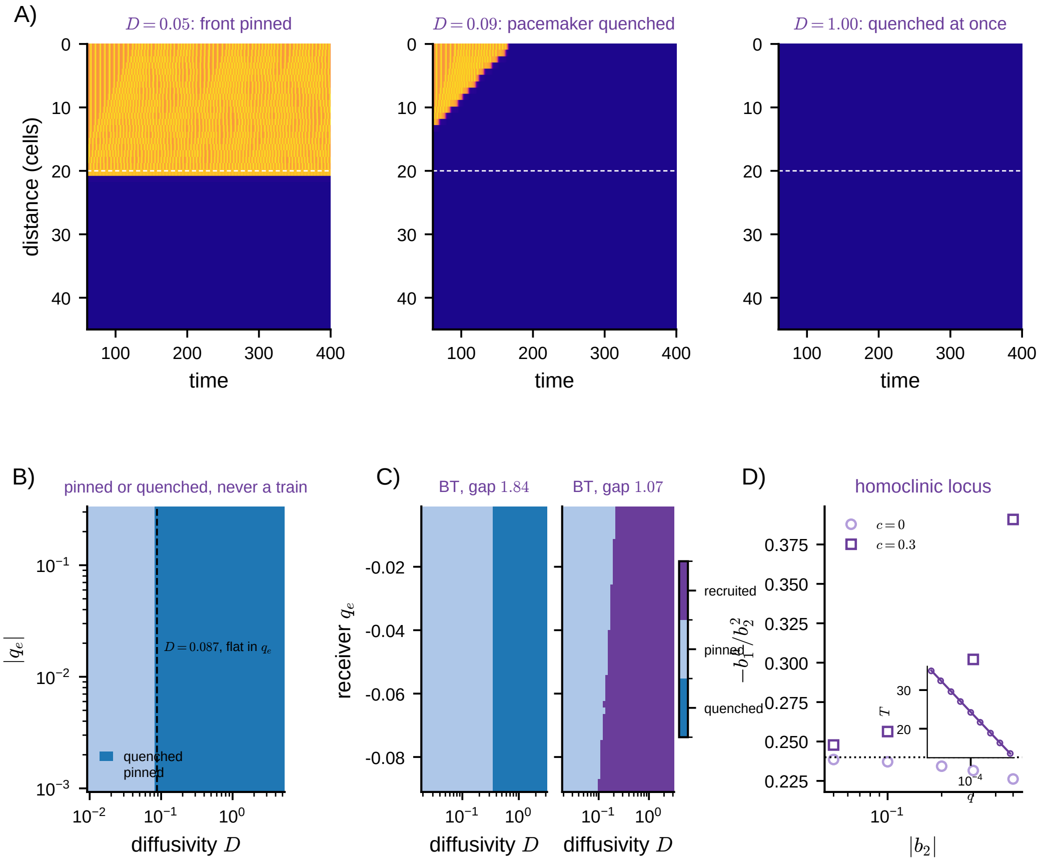


**Figure S2: Fronts driven by a saddle-homoclinic pacemaker.** (A) Kymographs of $\phi$ for the pacemaker of Eq. (S1) ($q_p = 0.01$, $N_p = 41$ of 201 cells) in a receiver at $q_e = -0.02$ and three couplings; half the pacemaker and one side of the receiver are shown, cropped to the 45 cells nearest the pacemaker, since the cells further away remain at rest. (B) Outcome in the $(D, |q_e|)$ plane, on a $44 \times 44$ grid of runs of 400 time units. (C) The same map for the Bogdanov–Takens geometry of Section 2, at two values of the far-field cubic and so two values of the gap between the receiver's rest node and its saddle. At the larger gap the outcome matches Eq. (S1); at the smaller gap the front propagates in the opposite direction and the pacemaker recruits the receiver, with no quenching. No wave train occurs in either case. (D) Measured homoclinic locus of the Bogdanov–Takens family, $-b_1^h/b_2^2$ versus $|b_2|$, converging to the classical $6/25$ as $b_2 \to 0$ when the far-field cubic is switched off. Inset, the period at the operating point against $\ln q$, with the line of slope $-\lambda_u^{-1}$ taken from the saddle.

#### 2 A second geometry: the Bogdanov–Takens unfolding

The global geometry of Eq. (S1) is set by the model itself. To test how much of Section 9 depends on it, we repeat the analysis on a second model, the lowest-codimension local unfolding whose parameter plane contains a saddle-homoclinic curve, closed by a term that keeps the flow bounded:

$$\dot{\phi} = \psi, \qquad \dot{\psi} = b_1 + b_2\,\phi + \phi^2 - \phi\,\psi - c\,\phi^3. \tag{S2}$$

The cubic is a far-field term. It creates a third equilibrium, a stable node, which is the receiver's rest state, and the branch of the saddle's unstable manifold that does not loop around the focus is directed towards it. Without it the orbit escapes to infinity above the homoclinic value and a lattice of such units diverges within a few time units. Equation (S1) needs no such term, which is one reason to prefer it.

Two properties have to be checked before Eq. (S2) can be taken as a representative of the class.

*Location of the homoclinic curve.* Near the Bogdanov–Takens point the equilibria collide on $b_1 = 0$; the trace of the Jacobian at the focus is $-\phi^*$, so the Andronov–Hopf curve is also $b_1 = 0$; and the saddle-homoclinic curve leaves the point along $b_1 = -(6/25)\,b_2^2 + o(b_2^2)$, with a limit cycle in the wedge between the two. We locate the homoclinic numerically by bisecting $b_1$ between the values at which a cycle exists and at which the orbit escapes past the saddle. With the cubic switched off the measured ratio $b_1^h/b_2^2$ is $-0.2386$ at $b_2 = -0.05$, $-0.2372$ at $-0.1$, $-0.2343$ at $-0.2$ and $-0.2289$ at $-0.4$, converging to $-6/25 = -0.24$ as $b_2 \to 0$ (Fig. S2D). The cubic shifts the locus at finite $b_2$ without changing its character.

*Saddle quantities at the operating point.* At our operating point, $b_2 = -0.5$ and $c = 0.3$, the homoclinic is at $b_1^h = -0.0977167$, the equilibria are at $\phi = -0.149$ (unstable focus), $0.8214$ (saddle) and $2.661$ (rest node), and the saddle carries $\lambda_s = -1.2499$ and $\lambda_u = 0.4285$, so $\sigma = -0.8214$ and $\nu = 2.917$: the same simple attracting case as Eq. (S1). Writing $q = b_1 - b_1^h$ puts the onset at $q = 0$, and a fit of the period over $10^{-6} < q < 10^{-2}$ gives a slope of $2.3253$ against $\lambda_u^{-1} = 2.3338$, i.e., agreement within 0.4%, as for Eq. (S1). Here, however, the reference slope is inferred from a numerically located saddle rather than known exactly.

Both checks are necessary. A point located by bisecting on the existence of a cycle can lie on the boundary of the basin of the initial condition and not on the loop, in which case the period stays finite. A logarithmic period law with the slope set by the saddle's own $\lambda_u$ separates the two cases.

**Gap between rest node and saddle.** The gap $\Delta$ between the rest node and the saddle is free here, controlled by $c$, and it is 1.84 at $c = 0.30$ and 1.07 at $c = 0.36$, against 6.73 in Eq. (S1). It does not affect the class, but it determines the outcome for the receiver (Fig. S2C). At the larger gap the front is pinned below $D \simeq 0.4$ independently of $q_e$, and above it the front runs inward and the receiver quenches its pacemaker over 43% of the $(D, q_e)$ window, as in Eq. (S1). At the smaller gap it runs outward, and the pacemaker recruits the receiver over 59% of the window and quenches nowhere. This third outcome cannot occur in the fixed geometry of Eq. (S1). For this reason the main text states the direction of the front as a function of the gap rather than of the bifurcation. No wave train occurs at any gap, coupling or excitability.

### 3 The flip normal form and the Möbius band

A period doubling is the one codimension-one bifurcation of a cycle that does not create a cycle out of a rest state. It acts on an existing rhythm, and its normal form lives on the Poincaré map rather than in the flow,

$$z \mapsto -(1 + \mu)\, z - z^3, \tag{S3}$$

with $z$ the coordinate transverse to the cycle $\Gamma$ on its centre manifold. The multiplier passes through $-1$, which means the transverse fibre is carried back onto itself with its orientation reversed after one turn, so $W^c(\Gamma)$ is a Möbius band. The period and the length of the doubled orbit are both finite at the bifurcation. Hence it belongs to the hard-onset quadrant.

For the lattice we need a flow realisation, which the band provides directly. In the chart $(\theta, a)$ on $W^c(\Gamma)$, with $\theta$ the angle along $\Gamma$ and $a$ the fibre coordinate,

$$\dot{\theta} = \omega, \qquad \dot{a} = \mu\, a - a^3, \tag{S4}$$

and the point of the band at $(\theta, a)$ is identified with $(\theta + 2\pi, -a)$. A signal read off the band therefore carries a half-angle,

$$s(t) = \left[1 + \kappa\, a \cos(\theta/2)\right] \cos\theta, \tag{S5}$$

which has period $2\pi/\omega$ for $\mu < 0$, where $a \to 0$, and period $4\pi/\omega$ for $\mu > 0$, where $a \to \sqrt{\mu}$ and successive maxima alternate between $1 + \kappa\sqrt{\mu}$ and $1 - \kappa\sqrt{\mu}$. We take $\kappa = 1$ and drive the excitable receiver at its left end with $s(t)$.

The block threshold quoted in the main text follows from Eq. (S5) and one independent measurement. When the same receiver is driven with a train of constant amplitude and that amplitude is lowered, transmission fails below $s_{\text{thr}} = 0.834$. The weak beat of the doubled train has amplitude

$1 - \kappa\sqrt{\mu}$, so block is expected once $1 - \kappa\sqrt{\mu} < s_{\mathrm{thr}}$, that is at

$$\mu^* = \frac{(1 - s_{\mathrm{thr}})^2}{\kappa^2} = 0.028, \tag{S6}$$

against a measured value between 0.030 and 0.035. The difference arises because $a$ has not fully reached $\sqrt{\mu}$ at these small distances from the flip, where its relaxation time $1/(2\mu)$ is comparable with the run. Two quantities are not fixed by the normal form: the modulation depth $\kappa$, which enters only through $\mu^* \propto \kappa^{-2}$, and the loading of the source by the receiver, which the prescribed drive omits. The block also requires the drive to be a single scalar, such as a voltage or a ligand concentration.

The Möbius band, the response of the first receiver cell and the propagation through the receiver are shown in Supplementary Movies S5–S7.

### 4 Toy model with two coupled cells

To test which results of the main text require a medium, we replace the chain by two cells, a pacemaker held above onset and a receiver held below it,

$$\dot{u}_p = f(u_p, q_p) + \tfrac{D}{2}(u_e - u_p), \qquad \dot{u}_e = f(u_e, q_e) + \tfrac{D}{2}(u_p - u_e), \tag{S7}$$

with the normal forms of the main text. The coupling is normalised as on the lattice, so $D$ has the same meaning in both cases (explicit Euler, $\Delta t = 0.002$).

**Soft onset.** Both cells run at $\omega_0$ and the locked lag is zero. Writing $u = Ae^{i\omega_0 t}$ leaves two real equations,

$$q_p A_p - A_p^3 + c(A_e - A_p) = 0, \qquad q_e A_e - A_e^3 + c(A_p - A_e) = 0, \qquad c = D/2, \tag{S8}$$

whose solution reproduces the simulated amplitude ratio to three digits over three decades of coupling (Fig. S3B). For $A_e^2 \ll |q_e|$ it reduces to $A_e/A_p = c/(c + |q_e|)$, built from the same combination $D/|q_e|$ that sets the penetration length in the medium. The receiver remains a filter, with the penetration length replaced by an amplitude ratio.

**Excitable, SNIC.** The locking diagram is preserved (Fig. S3C,D). Below a coupling threshold nothing is transmitted. Above it the winding number descends through 3:1, 2:1, 3:2 and the higher-order rationals to 1:1, and the thresholds move to weaker coupling as the receiver approaches its own onset. The devil's staircase is therefore a resonance of a single driven excitable element.

**Hard onset.** With the pacemaker switched off, the receiver keeps the rhythm above a threshold $q_e^*(D)$ that is not monotonic (Fig. S3E). At weak coupling the pacemaker fails to recruit the receiver, and at strong coupling the latched cell is loaded by its passive neighbour. Latching persists in two cells. The Maxwell threshold $q_e^* = 1/4$ does not, because it is a condition on a front between a resting and an oscillating domain. The value $1/4$ belongs to Eq. (4) of the main text, and another system has its own equal-area point inside its bistable window.

**Saddle homoclinic.** With the Bogdanov–Takens geometry of Eq. (S2) there are two outcomes over two decades of coupling and two and a half decades of $|q_e|$ (Fig. S3F). Below $D \simeq 0.13$ the pacemaker runs alone, and above it the resting neighbour quenches it. The boundary lies between $D = 0.10$ and $0.14$ at every $|q_e|$, and no divided train appears.

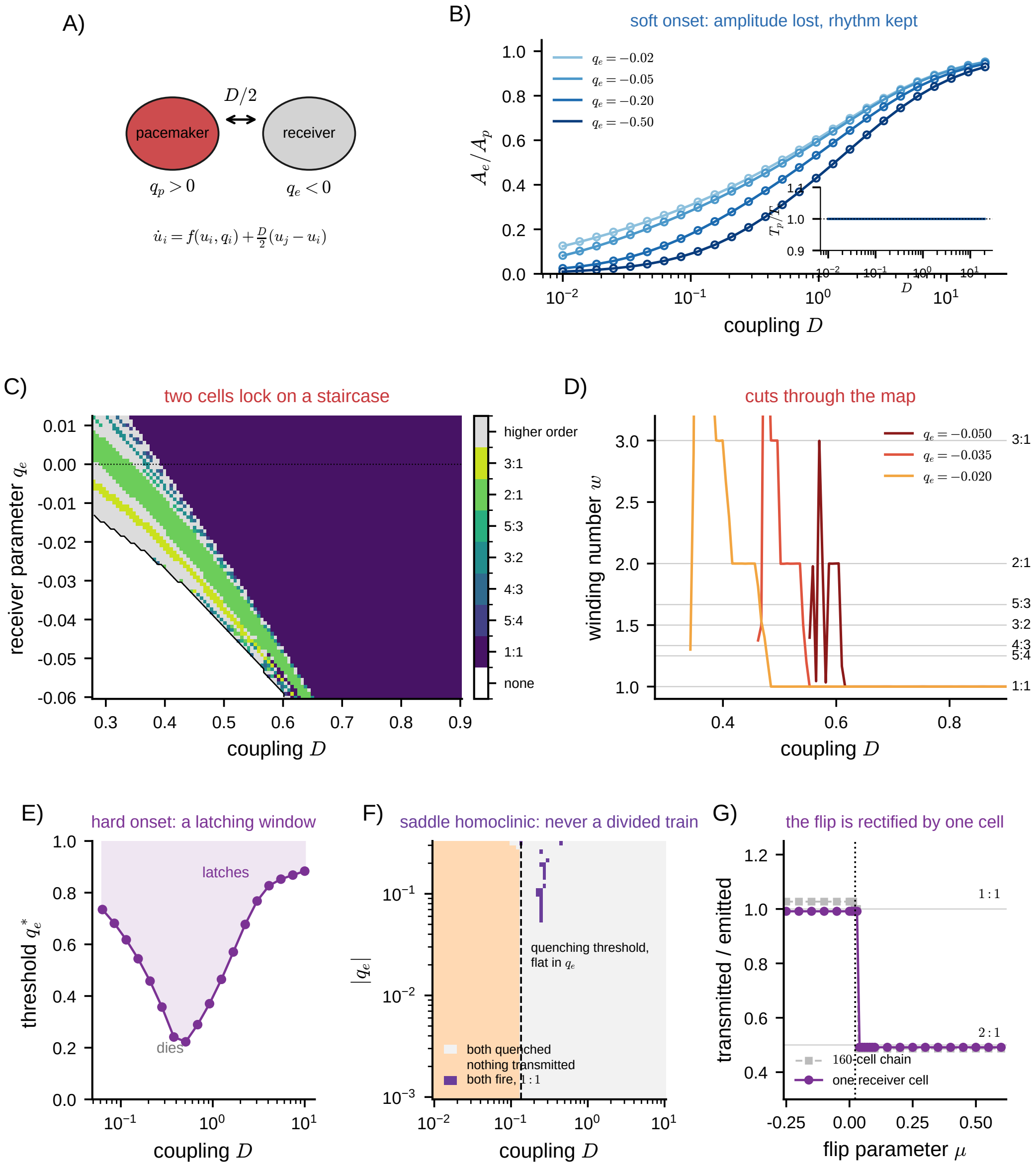


**Figure S3: Pacemaker and receiver reduced to two coupled cells.** (A) Set-up: one cell above onset, one below, coupled as in Eq. (S7). (B) Soft onset, $q_p = 1$: amplitude ratio against coupling for four values of $q_e$ (symbols, simulation; lines, the algebraic solution of Eq. (S8)). Inset, the ratio of the two periods, one everywhere. (C) SNIC, $q_p = 0.1$: locked state in the $(D, q_e)$ plane on a $110 \times 80$ grid of runs of 1500 time units, classified from the winding number as in Fig. 3C; white, outlined, is the region with no transmitted pulse. (D) Cuts through the map at three values of $q_e$. (E) Hard onset: the receiver still oscillates 400 time units after the pacemaker is switched off, above the threshold shown. The two branches are recruitment failure at weak coupling and loading by the passive neighbour at strong coupling. (F) Saddle homoclinic, $q_p = 0.02$: outcome on a $70 \times 60$ grid of runs of 1200 time units; the quenching threshold is flat in $q_e$. (G) A single SNIC cell driven by the flip signal, against the 160-cell chain of Fig. 2J; dotted line, the predicted block threshold $\mu^*$.

**The flip.** A single SNIC cell driven by the flip signal stays 1:1 just beyond the doubling and drops to 2:1 at $\mu = 0.04$, against 0.030–0.035 in the 160-cell chain and the predicted $\mu^* = 0.028$ (Fig. S3G).

**Results that require a medium.** Five results require it: the Maxwell point, the pinning of fronts, the penetration length as a length, the crossover from a saltatory to a continuous front, and the wave speed. The others do not. The quadrant of a source is a property of its local normal form, and what a receiver relays is set by the geometry of its rest state, for which two cells suffice.

### 5 One-way drive: entrainment maps for optogenetic pacing

Section 4 couples its two cells symmetrically. An optogenetic pacemaker is not coupled that way. Light drives the cell but the cell does not act back on the light, so the source is not loaded by the receiver. The same holds for a pacing electrode, a periodic pulse of a ligand, or any imposed rhythm. We therefore repeat the two-cell problem with the return coupling removed,

$$\dot{u}_p = f(u_p, q_p), \qquad \dot{u}_e = f(u_e, q_e) + \tfrac{D}{2}(u_p - u_e), \tag{S9}$$

and map the response of each receiver class against the two quantities an experiment controls, the rate of the pacing and its strength (Fig. S4A). Integration is as in Section 4.

**SNIC receiver.** With the return coupling removed the locking diagram of Fig. S3C is unchanged in kind (Fig. S4B). We pace a receiver at $q_e = -0.035$ over two decades of $q_p$, i.e., over a decade of pacing frequency $\sqrt{q_p}/\pi$, and over drives from 0.15 to 2. The resulting plane divides into three regions. Below a drive threshold nothing is transmitted (27% of the plane). Above it and at slow pacing the receiver follows every pulse (54%). At fast pacing the tongues appear, and the winding number increases through 5:4, 4:3, 3:2, 2:1 and 3:1 towards a ceiling set by the receiver's refractory time (20%, Fig. S4D). The tongues follow the Farey order. Hence the staircase of the main text is a property of the driven excitable element and not of the feedback between it and its source. We expect an optogenetic experiment on an excitable tissue to produce this map when the light intensity is held fixed, the pulse rate is swept upward and the number of pulses skipped by each response is counted.

**Loading under two-way coupling.** The bidirectional map (Fig. S4C) differs in two ways, both because the source is loaded by its receiver. A slow source is quenched: for $q_p$ below about 0.03 the resting cell brings the pacemaker below its own onset, which removes 24% of the plane. The tongues also shift, since a loaded source runs slower than its parameter implies (period 16.8 against 10.1 at $q_p = 0.1$ and $D = 1$). Plotted against the measured source frequency, the two staircases superpose (Fig. S4D). The relevant rate is therefore the one at the receiver, and one-way pacing gives the cleaner measurement of the receiver's tongues.

**Hard-onset receiver on its cycle.** A hard-onset cell driven below its own onset is the latch of Section 4. A receiver already on its cycle ($q_e = 0.5$, $\omega_e = 1$ in Eq. (4)), driven one-way at $\omega_s$ between 0.3 and 2.3, gives the Arnold tongues of two coupled limit-cycle oscillators (Fig. S4E): a 1:1 tongue that widens with drive and covers every frequency above $D \simeq 0.75$, and thin 1:2, 2:3, 3:2 and 2:1 tongues at weak drive. No pulse is skipped. Paced from outside, a receiver of this class is entrained and not divided.

**Homoclinic receiver.** The Bogdanov–Takens receiver of Section 4, driven one-way over three decades of drive and two and a half decades of $|q_e|$ (Fig. S4F), gives two outcomes. Below a drive threshold that runs from $D = 0.13$ to 0.21 across the whole range of $|q_e|$ the receiver rests; above it the receiver fires, and 93% of the runs that fire do so once per source cycle. The remaining 7% lie along the threshold. There is no staircase and no 2:1 plateau. The outcome does not depend on the distance of the receiver from its own onset, since the threshold changes by a factor of 1.6 over a factor of 300 in $|q_e|$. This is the one-way version of the quench boundary of Fig. S3F, without quenching since the source can no longer be loaded. Paced from outside, a homoclinic receiver either follows the light or does not respond.

**Soft-onset receiver.** A Hopf receiver at $q_e = -0.05$, paced one-way at frequency $\omega_s$, responds at the pacing frequency at every drive and every detuning we simulated. Hence the frequency ratio is always one. What varies is the amplitude (Fig. S4G), which peaks at zero detuning and falls

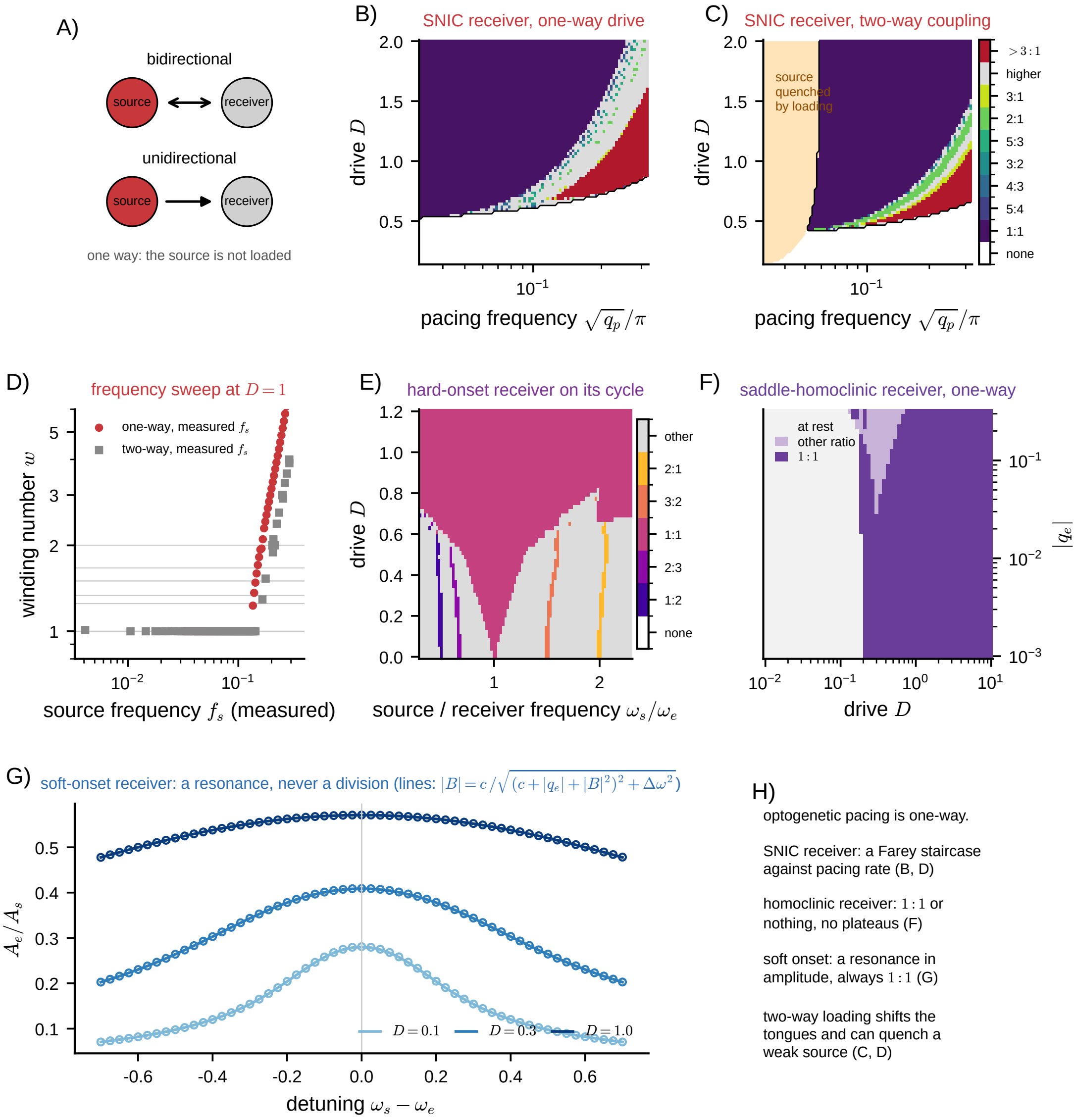



**Figure S4: Entrainment under one-way pacing.** (A) The two couplings. In the unidirectional case the source runs at the frequency its parameter sets, unloaded by the receiver. (B) SNIC receiver at $q_e = -0.035$ driven one-way: locked ratio on a $90 \times 80$ grid in pacing frequency $\sqrt{q_p}/\pi$ and drive $D$, runs of 1200 time units, classified from the winding number as in Fig. 3C; white, no transmitted pulse. (C) The same receiver coupled both ways; the orange region is where the resting receiver quenches its source. (D) Winding number against the source's measured frequency at $D = 1$ for both couplings; horizontal lines mark the rationals of the colour scale. (E) Hard-onset receiver on its cycle ($q_e = 0.5$, $\omega_e = 1$) driven one-way by a source of frequency $\omega_s$, $90 \times 60$ grid, runs of 1500 time units; grey, no rational ratio within 0.02. (F) Bogdanov–Takens receiver driven one-way by a source at $q_p = 0.02$, $50 \times 60$ grid, runs of 1200 time units; the receiver either rests or fires 1:1, with other ratios only along the threshold. (G) Soft-onset receiver at $q_e = -0.05$: amplitude ratio against detuning at three drives (symbols, simulation; lines, the solution of Eq. (S10)). (H) Summary.

off on either side, more slowly the stronger the drive. The curve is the resonance of the driven amplitude equation. Writing $u_e = Be^{i\omega_s t}$ and $u_p = A_s e^{i\omega_s t}$ in Eq. (S9) gives

$$|B|\left[(c + |q_e| + |B|^2) + i\,\Delta\omega\right] = c\,A_s, \qquad c = D/2,\ \Delta\omega = \omega_s - \omega_e, \tag{S10}$$

whose solution (lines in Fig. S4G) passes through the simulated points at $D = 0.1$, 0.3 and 1. The cubic term cannot be neglected. Its linear limit, $|B|/A_s = c/\sqrt{(c + |q_e|)^2 + \Delta\omega^2}$, overestimates the peak by a factor of two at $D = 1$, because the receiver's own saturation adds to its effective damping once it is driven hard. A soft-onset receiver paced by light therefore shows a Lorentzian-like amplitude response, always at the pacing frequency and without division.

**Classification from optogenetic pacing.** These four responses separate the classes in a one-way pacing sweep (Fig. S4H). The two-way maps (Figs. S3C and S4C) describe a tissue that contains its pacemaker, and the one-way maps a tissue driven from outside. The flip section of the main text compares its prediction with one-way paced data, and that comparison should be read against the one-way map.

**A tissue-level example.** Jia et al. paced the beating zebrafish heart from a spot of light and reported the intervals before, during and after each train, in 43 runs on 6 embryos [2]. The heart is already on its cycle, so the relevant map is the SNIC map above onset. A train slower than the heart is pre-empted by the heart's own beats, and a faster train captures the heart until the pulses arrive within the refractory period. The runs show this behaviour. For $T_{\text{stim}} > T_{\text{spon}}$ the heart keeps its own period. For faster pacing the heart follows every pulse in all 7 runs with $T_{\text{stim}} \geq 0.82\,\text{s}$ ($T_{\text{stim}}/T_{\text{spon}} = 0.71$–$1.0$, $T_{\text{resp}}/T_{\text{stim}} = 1.00$–$1.08$), and in none of the 5 runs with $T_{\text{stim}} \leq 0.75\,\text{s}$, one of which sits at $T_{\text{stim}}/T_{\text{spon}} = 0.75$. The edge is therefore an absolute time rather than a fraction of the spontaneous period, and it is comparable to the width of the calcium transient (0.8–1.1 s at half maximum in their array recordings), as expected for a refractory edge. In the failing runs the response interval is 1.6–1.9 times the pacing interval, and in the three fastest 72–89% of beats fall within 200 ms of a pulse, which the authors interpret as period doubling. This is the location of the 2:1 plateau of Fig. S4B, just beyond the edge set by the refractory time. The published summaries list only the beats used for activation maps. Hence they cannot distinguish a clean 2:1 from a mixture of 2:1 with failed captures, and the beat-dropping branch remains unresolved. The per-beat timing of those runs would resolve it.

### 6 Measures of the division ratio

We use three measures in this work. They are not interchangeable.

*Counting pulses.* The ratio of upward crossings of a fixed level at the pacemaker and at a receiver probe is direct but quantised by the number of pulses in the analysis window. With about 23 source pulses, a locked 2:1 state is returned as 23/11 or 23/12, that is 2.09 or 1.92, and the plateaus of a devil's staircase cannot be separated. We use it only for the illustrative counts quoted in Fig. 3A and for the ratio of Fig. 3G.

*Hilbert winding number.* The slope of the unwrapped analytic phase at the pacemaker against that at the receiver is continuous and resolves the plateaus; it is the measure used for the map and the cuts of Fig. 3C,D. It fails where the receiver shows only a sub-threshold, evanescent response, because the analytic phase of an evanescent signal tracks the pacemaker trivially and returns unity. We therefore mark as “no transmission” every cell whose peak response at the probe is below 0.5.

*Ratio of mean intervals.* For signals whose pulses are broad, such as the envelope of a burst, the mean interval between transmitted pulses divided by the mean interval between emitted ones is the most stable estimate, and it is not quantised by the window. It is used for the bursting maps of Fig. 4C and for the ERK model.

### 7 Locking diagram under lattice refinement

Lengths in the main text are in cell spacings. To test which features persist in the continuum limit, we refine the lattice at fixed physical medium. With spacing $a \to a/f$, the number of cells and the pacemaker width scale as $f$, the diffusivity in lattice units as $f^2$, and the local kinetics are unchanged. At $q_e = -0.035$ the four states found at $f = 1$, no propagation at $D = 2.1$, 2:1 at 2.6, 3:2 at 3.7 and 1:1 at 5.0, all become 1:1 at $f = 2$ and at $f = 3$. This is expected, since a continuum excitable medium driven by a suprathreshold source transmits every pulse, and propagation block in an excitable cable is a discreteness effect [3, 4]. The division ratios reported here are therefore properties of a coupled cell array, i.e., of a tissue, and not artefacts of the numerical scheme. The relevant dimensionless group is the diffusive coupling per cell. It is set by cell size, junctional or ligand-mediated conductance and the cell's own recovery time, all of which are measurable. As a result, the same kinetics in the same tissue can divide or relay depending on cell geometry, and a model written directly as a PDE does not show the staircase.

#### 8 Transient against asymptotic locking

The locking diagram of Fig. 3C is asymptotic: runs of 400 time units, with the first 40% discarded. An imaging experiment usually follows a handful of waves, and over such a window the measured ratio is not the asymptotic one. Repeating the same sweep with runs of 50 time units, about three pacemaker periods, and analysing the last 60% gives a winding number that exceeds the asymptotic value over the whole plane, with medians of 2.45 against 1.00 (Fig. S5). This difference arises from the initial condition. Switching the pacemaker on launches a pair of fronts that leave the receiver refractory for several cycles, so that early waves which would later be transmitted are dropped. Transient and asymptotic locking are different observables, and a measured ratio should be reported with the length of the window used.

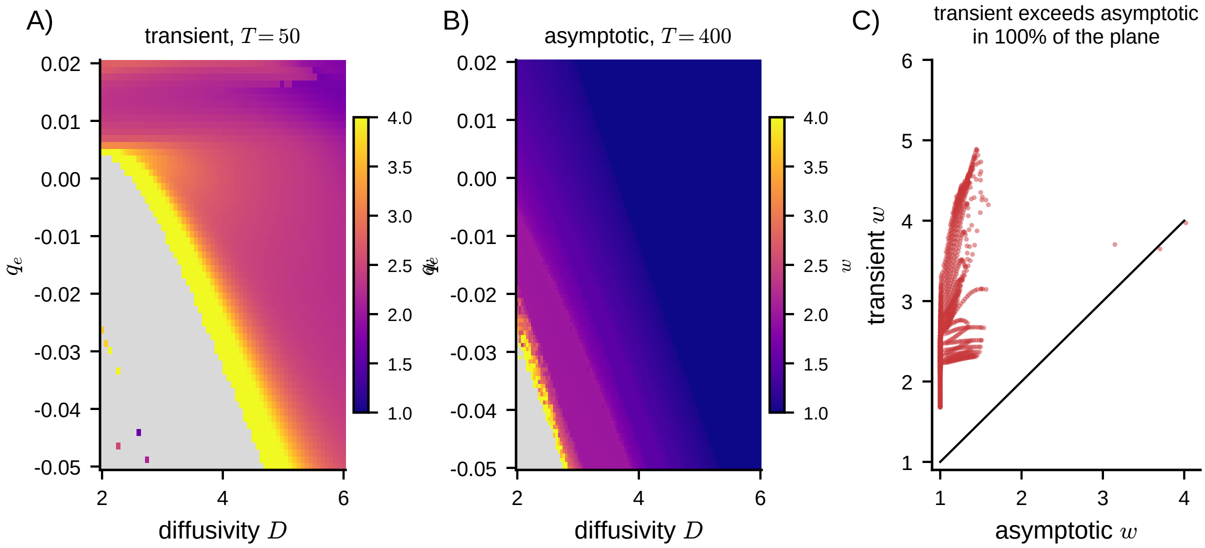



**Figure S5: Transient against asymptotic locking.** (A) Winding number from runs of 50 time units on a $60 \times 60$ grid, analysed over the last 60%. (B) The same quantity from runs of 400 time units. Grey marks cells with no transmitted pulse. (C) The two against each other, one point per grid cell, with the identity line.

#### 9 Excursion geometry and propagation in the homoclinic arrays

A SNIC and a saddle homoclinic share a quadrant, a saddle and a diverging period, yet their receivers behave in opposite ways. A square-wave burster has a more complicated structure than either, and its quiescent receiver relays. Hence the property that determines relay is not the saddle, the period divergence or the complexity of the source's bifurcation. It is the geometry of the receiver's own rest state. We measure it on a single cell held below onset, with no pacemaker present, and then confirm it in a chain.

**Recovery of excitability.** The cell is fired by a kick along the line from its rest state towards its saddle, which crosses the separatrix at the saddle for a SNIC, where the resting threshold is $A_0 = |\text{saddle} - \text{node}|$. For the homoclinic receivers $A_0$ is the smallest kick along that line that fires the cell. At a delay $\Delta t$ a second kick of size $A$ is added along the same line and $A$ is bisected for the smallest value that fires the cell again. Table S1 gives the peak of $A(\Delta t)/A_0$.

**Table S1:** Excitability just after firing and spread of the excursion, at $q_e = -0.02$. A peak $A/A_0$ above one is refractory, below one supernormal; the duration is the time over which the threshold stays away from its resting value. Spread and coefficient of variation (CV) of the excursion amplitude are over thirty kicks of different size and direction (moderate kicks for Hindmarsh–Rose).

| receiver | peak $A/A_0$ | duration | spread | CV |
|---|---|---|---|---|
| SNIC | 1.85 | 19 | 0.0% | 0.0000 |
| square-wave burster (Hindmarsh–Rose, $I_e = 0.5$) | 2.05 | — | 2.0% | 0.0063 |
| saddle homoclinic, Eq. (S1) | 1.75 | 3 | 477% | 1.43 |
| saddle homoclinic, Eq. (S2) | 1.00 (supernormal, 0.035) | 3 | 94% | 0.222 |

A SNIC receiver is refractory for a long time, and this time diverges at onset (Fig. S6B). The measured recovery times are 58.1, 36.8, 26.1, 18.6 and 12.0 at $|q_e| = 0.002$ to $0.05$, i.e., a power law of exponent $-0.491$, while its threshold closes as $|q_e|^{+0.486}$. Both are controlled by the single parameter that measures the distance to onset, because the saddle-node pair that sets them lies on the invariant circle. Hence the receiver has a recovery time of its own, and its ratio to the source period is a free parameter. The locking diagram sweeps this ratio.

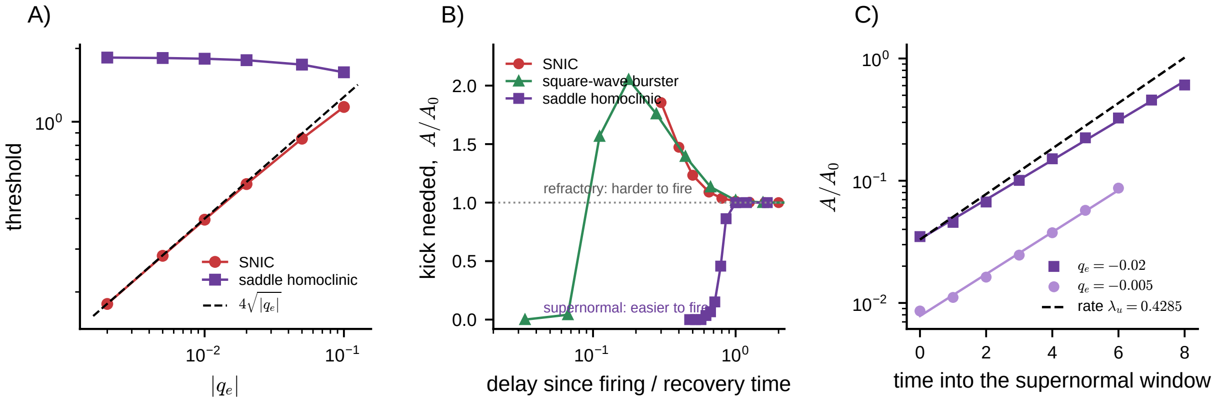



**Figure S6: Threshold and recovery of SNIC, square-wave bursting and homoclinic receivers.** (A) Threshold of the receiver against $|q_e|$, with $4\sqrt{|q_e|}$ drawn for comparison: it closes as $|q_e|^{1/2}$ at a SNIC and is flat below a saddle homoclinic. (B) Kick needed to fire a second time, against the delay since firing, in units of the resting threshold and of each model's own recovery time. The SNIC receiver and the square-wave burster (Hindmarsh–Rose) stay refractory long after the excursion; the homoclinic receiver of Eq. (S2) is supernormal throughout its return. (C) Inside that supernormal window the kick needed grows exponentially, at a rate compared with $\lambda_u$ (dashed). The homoclinic receiver of Eq. (S1), whose rest node is four times further from the saddle, is instead briefly refractory and back to its resting threshold within the excursion's own duration.

A homoclinic receiver has neither property. Its threshold is set by the distance from the rest node to the saddle, which is global information. For Eq. (S1) it ranges from 9.42 to 9.60, 1.4 times that distance, over a factor of 100 in $|q_e|$ (fitted exponent $+0.004$), and the recovery time runs from 2.95 to 2.84 over the same range (exponent $-0.007$). Any elevation of threshold after a firing decays within the duration of the excursion itself (about three time units) and does not return. Hence there is no refractory period to compare with the source period, and no parameter that would set one. As a result, a locking diagram has no ratio to sweep. The same holds for Eq. (S2), whose threshold, 1.79, is flat in $q_e$ to within a few per cent. A homoclinic receiver cannot be made more or less excitable by moving it towards its onset, which is why the outcome map of Fig. S2B depends on $D$ and not on $q_e$.

Whether the homoclinic receiver is refractory during this short window depends on the position of its rest node and not on the bifurcation (Fig. S6C). In Eq. (S2) the node is close to the saddle, the return proceeds slowly along the separatrix and the cell is *supernormal*: the kick needed to fire again falls to 0.035 of its resting value and recovers at a rate of 0.372 at $q_e = -0.02$ and 0.395 at $q_e = -0.005$, against the saddle's own $\lambda_u = 0.4285$. In Eq. (S1) the node is four times further away, the return does not pass near the saddle, and the cell is briefly refractory, needing 1.75 times its resting threshold during the excursion and 1.02 once it is over. Hence refractoriness does not separate the two excitable members. The flat threshold and recovery time, and the graded excursion, do.

**Stereotypy of the excursion.** A travelling pulse is all-or-none. Its robustness requires that every cell deliver the same push to the next, whatever the size of the push it received. We kick the rest state with amplitudes 1.02 to 2.6 times $A_0$ and directions within $\pm 25^\circ$, thirty kicks in all, and record the peak of the excursion (Table S1).

The difference arises from an invariant manifold that survives below onset. At a SNIC the cycle is an invariant circle, and the bifurcation occurs on that circle rather than to it. Hence the circle is still present for $q_e < 0$. It is normally attracting with a radial eigenvalue $-2/\tau = -40$ at $r = 1$, so transverse separations shrink by $e^{-40}$ per unit time. A kick delivered anywhere in the basin is therefore carried onto the same closed curve long before the cell has travelled any appreciable distance along it. As a result, all excursions coincide to machine precision, and the receiver reduces to a phase variable on a circle (Supplementary Movie S8). In a square-wave burster the slow manifold of the fast subsystem plays the same role. Below a saddle homoclinic there is no such manifold. The loop is a single orbit, it is destroyed at onset, and the area contraction rate of Eq. (S2) is $\partial_x \dot{x} + \partial_y \dot{y} = -\phi$, which changes sign along the excursion. The excursions form a two-parameter family (Fig. S7B), and their amplitude depends on the size of the kick. The ratio of largest to smallest amplitude is 1.00 below a SNIC, 2.54 in Eq. (S2) and 80.8 in Eq. (S1). In the latter, fourteen of the thirty kicks leave the bounded region entirely, since nothing in that model confines the far field. A graded excursion gives a graded push. This is the behaviour of a bistable medium, and bistable media carry fronts.

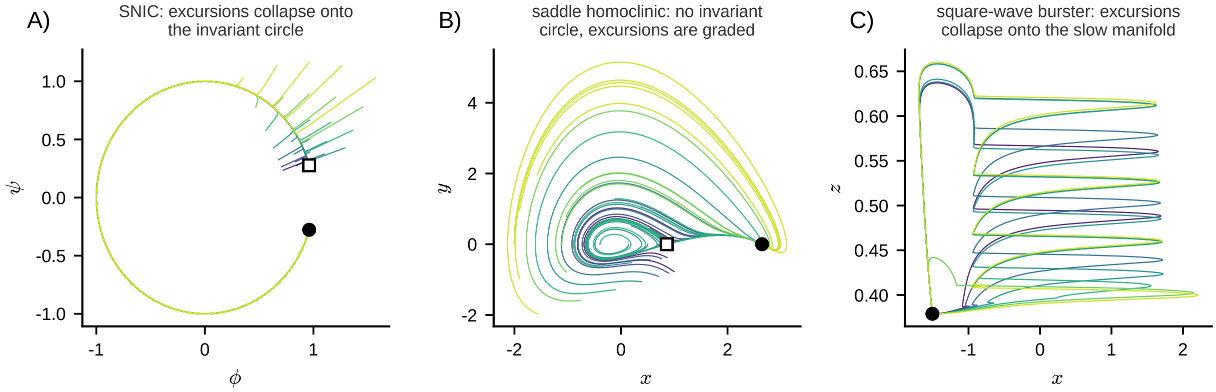


**Figure S7: Excursion stereotypy and invariant manifolds below onset.** Thirty excursions per panel, launched by kicks of seven sizes (1.02 to 2.6 times the threshold) and five directions (within $\pm 25^\circ$), coloured by kick size; filled circle, rest state; open square, saddle. (A) Below a SNIC every excursion collapses onto the invariant circle. (B) Below a saddle homoclinic, here Eq. (S2), there is no invariant closed curve and the excursions form a two-parameter family. (C) In a square-wave burster (Hindmarsh–Rose) the slow manifold plays the part of the circle.

The two rest basins have the same size in units of the squared threshold, 4.35 for the SNIC receiver and 4.52 for the homoclinic one at $q_e = -0.02$. They differ in that one contracts onto a single orbit and the other does not.

**A receiver chain without a pacemaker.** The two single-cell properties predict the spatial behaviour. We test this directly with a single kick at one end of a uniform receiver chain of 300 cells. A SNIC chain responds with a solitary pulse that crosses all 300 cells and leaves none of them excited. A homoclinic chain responds with a front at every coupling and excitability tested, and the number of cells left excited equals the number the excitation reached, to within four cells (62 against 64, 107 against 110, 150 against 154 at $D = 1$, 3 and 6; measured on the Bogdanov–Takens geometry of Section 2, whose gap is small enough for a chain of this length to resolve a front). No solitary pulse occurs.

### 10 Morris–Lecar pacemaker in a Morris–Lecar receiver

Sections 2 and 9 show that a receiver below a saddle homoclinic carries fronts and no trains, in two planar models constructed for this purpose. A biological model is a more stringent test, because its excursion is shaped by kinetics absent from the normal form. The Morris–Lecar model provides one whose class is set by a single parameter (Table 2 of the main text). We therefore embed a Morris–Lecar pacemaker in a Morris–Lecar receiver, with the voltage alone coupled, for the two parameter sets of Table 2: $\phi = 0.067$, whose onset is a SNIC at $I_{SN} = 39.96$, and $\phi = 0.23$, whose onset is a saddle homoclinic at $I_h = 35.007$. Each run holds 41 of 201 cells at $I_p$ above onset and the rest at $I_e$ below it, for 3000 ms. The pacemaker cells are then set to $I_e$ for a further 1500 ms to test whether the receiver activity persists on its own. An action potential is an upward crossing of $-20$ mV, counted at a cell 30 cells into the receiver over the last 60% of the driven interval (RK4, $\Delta t = 0.02$ ms).

**SNIC set.** With $I_p = 42$ ($T = 145$ ms) and $I_e = 30$, 36 or 39, every coupling from $D = 0.15$ upward transmits one full action potential per pacemaker cycle to the probe. The action potentials peak at 15–25 mV against a rest potential of $-37$ to $-42$ mV, and the wave speed rises from 0.07 to 1.6 cells per ms. At $D = 0.05$ only the receiver nearest its onset, $I_e = 39$, is recruited, and at the largest couplings the receiver's load quenches the pacemaker, the limit of the slowing shown in Fig. 3F of the main text. When the pacemaker is switched off the whole tissue returns to rest (Fig. S8A,C,E).

**Homoclinic set.** With $I_p = 36$ ($T = 41$ ms) and $I_e = 28$, 32, 34 or 34.8, over 28 runs spanning $D = 0.05$ to 15, the probe fires no action potential at any coupling. Below $D = 0.1$ the interface is pinned. Above it a single front leaves the pacemaker at 0.05–0.9 cells per ms and switches every cell it reaches from its rest node near $-40$ mV to a plateau near $+4$ mV, the neighbourhood of the unstable focus that the homoclinic loop encircles. Behind the front the tissue remains on that plateau, with a ripple of a few millivolts at the focus frequency ($T \simeq 17$ ms), and the pacemaker's own oscillation, which is the small cycle around the same focus, decays into it. Switching the pacemaker off has no effect, and all 201 cells remain above $-20$ mV to the end of the run (Fig. S8B,D,E). Hence the receiver is recruited to a depolarised state (depolarisation block) and latches there. The same holds for $I_p = 35.3$ and 36.3, and for $I_e = 30$.

**Mechanism.** Each receiver cell is excitable on its own. A single Morris–Lecar cell at $\phi = 0.23$ and $I = 32$ or 34 fires an action potential of 16–23 mV to a 10-ms current pulse and returns to rest within 30 ms, much as the SNIC cell does. However, the input from a homoclinic neighbour is not a pulse. Below a saddle homoclinic the rest node lies off the cycle, so the cycle sits at a finite distance from rest and the pacemaker's mean voltage is 44 mV above the receiver's. The coupling transmits this offset as a standing current. The first receiver cell is pushed past its saddle and held there, and the interface becomes a front between two locally stable plateaus, as in a bistable medium driven by a step. A SNIC pacemaker's cycle passes through the ghost of the receiver's own rest state, so its mean voltage lies near rest and the coupling transmits pulses. This is the geometric argument of Section 9 in a model with ion channels. It also holds where the planar

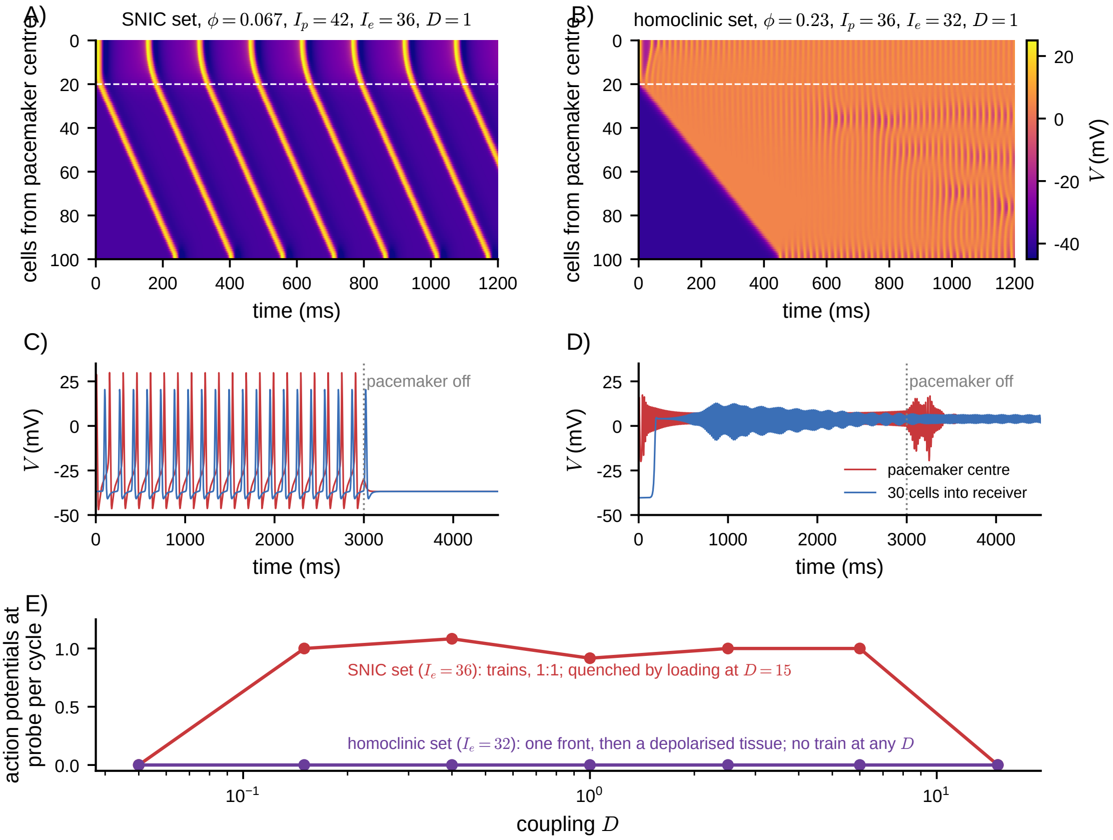


**Figure S8: Morris–Lecar pacemaker in a Morris–Lecar receiver, for the two classes.** (A,B) Kymographs of $V$ over the first 1200 ms, half the pacemaker (41 of 201 cells, above the dashed line) and one side of the receiver, voltage coupled at $D = 1$. (A) SNIC set, $\phi = 0.067$, $I_p = 42$, $I_e = 36$: a 1:1 train of full action potentials. (B) Homoclinic set, $\phi = 0.23$, $I_p = 36$, $I_e = 32$: one front switches the tissue to a plateau near $+4$ mV, and the pacemaker's small cycle decays into the same plateau. (C,D) Traces at the pacemaker centre and 30 cells into the receiver; at $t = 3000$ ms the pacemaker cells are set to $I_e$. The SNIC tissue returns to rest; the homoclinic tissue stays depolarised. (E) Action potentials at the probe per pacemaker cycle against coupling, for the two sets: 1:1 over two decades of $D$ for the SNIC set until the load quenches the pacemaker, none at any $D$ for the homoclinic set.

argument is weakest, in a cell whose single excursion is stereotyped, since here the receiver never makes an excursion at all.

### 11 Bursting sources: the Gavrilov–Shilnikov–Turaev lattice and the Hindmarsh–Rose burster

The lattice of Fig. 4 of the main text uses the Gavrilov–Shilnikov–Turaev (GST) model [5], in which the blue-sky catastrophe is proved. Here we give the details of that lattice and compare it with the Hindmarsh–Rose burster [6], a square-wave burster whose onset from rest is hard (Fig. S9).

**Single cell.** With $\varepsilon = 0.04$ and $b = 4.7$ the cell is at rest below a Hopf point at $\mu_H \simeq -0.052$, spikes tonically between $\mu_H$ and the blue-sky point $\mu_c = 0.2726$, and bursts above $\mu_c$, with a burst period of 59 at $\mu = 0.30$. For $\mu \lesssim -0.12$ the rest state coexists with a large oscillation of the slow variable, with $z$ between about 0.2 and 1.4. The cell just below the blue-sky onset is therefore a tonic spiker and not a quiescent cell, unlike the Hindmarsh–Rose receiver.

**Lattice and measures.** The lattice, the definition of a burst, the direction test and the measures are given in the Methods. The rotation number used below is the number of pacemaker bursts per

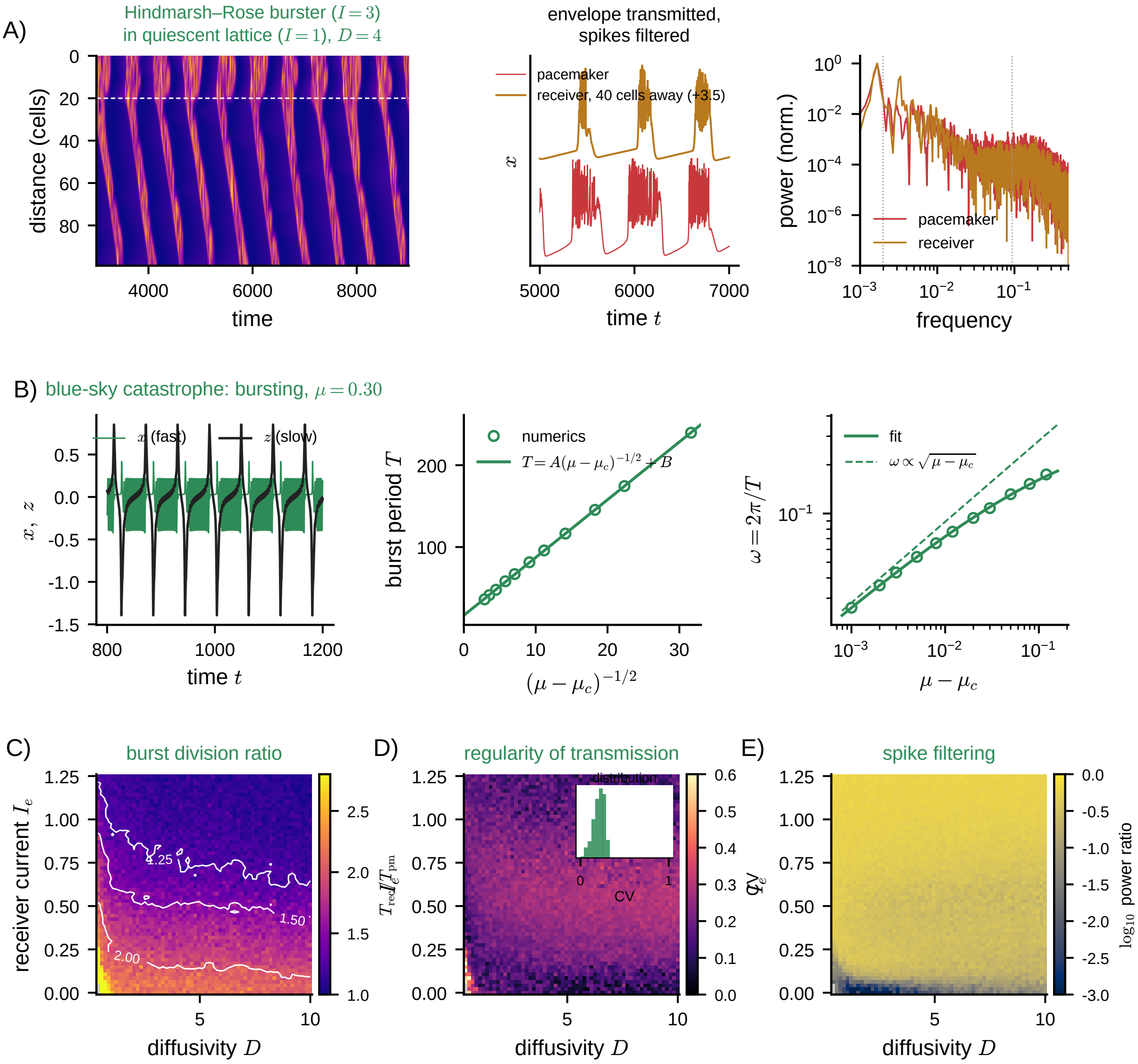


**Figure S9: A square-wave Hindmarsh–Rose burster in a quiescent lattice.** (A) Hindmarsh–Rose burster ($I = 3$, 41 cells) in a quiescent lattice ($I = 1$, $D = 4$): kymograph, traces at the pacemaker and at a receiver cell, and power spectra at the two locations. (B) Blue-sky catastrophe in the Gavrilov–Shilnikov–Turaev model, as in Fig. 4B of the main text. (C–E) Hindmarsh–Rose burster ($I_p = 3$, 41 of 161 cells) in a lattice at receiver current $I_e$, on a $60 \times 60$ grid of runs of 45 000 time units, last 65% analysed. (C) Ratio of the mean interval between envelope pulses at a receiver cell to the mean interval between bursts at the pacemaker; white contours at 2, 1.5 and 1.25. (D) Coefficient of variation of the intervals between transmitted pulses. (E) Spectral power in the spike band ($0.05 < f < 0.15$) at the receiver relative to the pacemaker.

outgoing burst. With $x$ alone coupled, no burst propagates beyond a few cells. The map has 1728 runs, with steps in $\mu_e$ of 0.027 below $-0.12$, 0.013 up to 0.10 and 0.0067 above. The 24 points rerun as a check are $\mu_e = 0.24$, 0.18, 0.14, 0.05, $-0.05$ and $-0.20$ at $D = 0.4$, 1.6, 6.4 and 20.

**Results.** Five outcomes occur (Fig. 4C of the main text). Close to the blue-sky point, $0.12 \leq \mu_e \leq 0.27$, 384 of 736 runs transmit outgoing bursts, 176 show no outgoing burst at the probe and 176 quench the pacemaker. The transmitting receivers keep their own rhythm: the rotation number has median 4.4 and quartiles 2.2 and 9.6, the median coefficient of variation of the transmitted intervals is 0.70, and only 19 runs (4.9%) lock, 10 of them on 1:1 and 5 on 3:2. Near the Hopf point, $-0.08 \leq \mu_e \leq 0.10$, 233 of 480 runs transmit, with a median coefficient of variation of 0.85 and almost no locking, and 85% of these receivers keep bursting after the pacemaker stops. Quiescent receivers, $\mu_e < \mu_H$, relay bursts in only 34 of 544 runs, all with $\mu_e \geq -0.08$. Above $D \simeq 0.3$–$0.45$ they are driven onto the coexisting large oscillation and stay there after the pacemaker stops, in 286 of 289 such runs, which is the latch of a hard onset; the threshold rises to $D \simeq 2$–$3$ within 0.03 of the Hopf point. Above $D \simeq 9$ the receiver quenches the pacemaker, except close to the blue-sky point, where quenching sets in at lower coupling for $0.19 \leq \mu_e \leq 0.23$ and not at all above 0.25.

**Caveats.** A tonic receiver launches bursts of its own from the far no-flux boundary: 40% of all bursts at the probe, and 33% close to the blue-sky point, travel towards the pacemaker, which is why only outgoing bursts are counted. At $\mu_e = 0.24$, $D = 0.4$, the case of Fig. 4A, the rotation number is 1.04 in the first half of the window and 1.11 in the second: close to 1:1, but not locked. Coupling loads the pacemaker strongly, its period ranging from 34 to 515 against 59 in isolation. The spike-band ratio of Fig. 4E of the main text is not comparable with Fig. S9E, because a tonic receiver produces spikes of its own.

**Hindmarsh–Rose: where bursting begins.** The model is $\dot{x} = y - ax^3 + bx^2 - z + I$, $\dot{y} = c - dx^2 - y$, $\dot{z} = r[s(x - x_R) - z]$ with the parameters of Table S2 and $r = 0.001$. In the limit $r \to 0$ the rest state is stable while the equilibrium lies on the lower branch of the fast nullcline, whose knee sits at $x_L = -4/3$, so bursting begins at $I_c = 169/135 \simeq 1.2519$. For finite $r$ the Hopf condition on the characteristic polynomial gives, to first order in $r$, $I_H \simeq 169/135 + 18.05\,r$, i.e., 1.2699 at $r = 0.001$, against an exact Hopf point at 1.26986. Continuation in $I$ shows that the small cycle born at $I_H$ explodes within about $2r$ into full bursts of amplitude 3.4 and finite period, about 600 at $r = 0.001$ (a canard explosion), and that bursting persists downwards to $I_c + 8r$ to $I_c + 9r$. Rest and bursting therefore coexist over a window of width about $12r$, 1.2600–1.2716 at $r = 0.001$, whose edges converge on $I_c$ as $r \to 0$. The onset is hard. The last bursts occur at $I = 3.2435$, where the burst period stays between 200 and 300, so this transition is not a blue-sky catastrophe either.

**Hindmarsh–Rose lattice.** A Hindmarsh–Rose pacemaker ($I_p = 3$, 41 of 161 cells) is embedded in a lattice at receiver current $I_e \leq 1.25$, below $I_c$ and below the bistable window, so every receiver is quiescent and has a single stable state. Only $x$ is coupled, and the lattice is integrated with explicit Euler and $\Delta t = 0.01$ (0.005 for the kymographs of Fig. S9A). The burster has interburst and intraburst timescales $\tau_i \simeq 500$ and $\tau_d \simeq 11$. Each burst launches one wave: the slow envelope is transmitted while the spikes riding on it lose half their share of the spectral power within ten cells (Fig. S9A). A quiescent receiver passes one envelope pulse per two bursts, and the ratio falls towards 1:1 as the receiver approaches its own onset (Fig. S9C); the ratio-2 contour moves from $I_e = 0.21$ at $D = 1$ to 0.08 at $D = 10$. Between the two plateaus the transmitted intervals are irregular, because of the broad plateau of the burst (Fig. S9D): the coefficient of variation is 0.12 on the 2:1 plateau and 0.14 on the 1:1 plateau, rising to 0.28 between them. Stronger division of the burst rhythm goes with less of the spike band transmitted (Fig. S9E): the relative spike-band power at the receiver has median 0.05 for $I_e < 0.1$, 0.32 for $0.3 < I_e < 0.6$ and 0.57 for $I_e > 1.0$.

### 12 Penetration length when a single species diffuses

In the isotropic normal form, where diffusion acts on both components of $Z = \phi + i\psi$ with the same coefficient, the amplitude of a sub-Hopf receiver obeys $\partial_t A = q_e A + D_{\mathrm{eff}} \partial_x^2 A$ and decays over $\ell = \sqrt{D_{\mathrm{eff}}/|q_e|}$, Eq. (8) of the main text. Biological couplings are rarely of this kind. In the ERK model only the ligand moves, in the glycolytic model only the activator, and in the calcium model only cytosolic calcium. In each, the other variables are confined to the cell.

Write the receiver's kinetics as $\dot{u} = f(u)$ with $u = (u_1, u_2)$, let $J$ be the Jacobian at the rest state, and let diffusion act on $u_1$ alone. A pacemaker oscillating at $\omega_f$ drives the receiver at that frequency, so we look for a response $\delta u = v\, e^{i\omega_f t + kx}$ with $\mathrm{Re}\, k < 0$. Substituting gives $(J + D_{\mathrm{eff}} k^2 P - i\omega_f) v = 0$ with $P = \mathrm{diag}(1, 0)$, and a non-trivial solution requires

$$\det \begin{pmatrix} J_{11} + D_{\mathrm{eff}} k^2 - i\omega_f & J_{12} \\ J_{21} & J_{22} - i\omega_f \end{pmatrix} = 0 \implies D_{\mathrm{eff}} k^2 = -J_{11} + i\omega_f + \frac{J_{12} J_{21}}{J_{22} - i\omega_f}, \tag{S11}$$

which is Eq. (9) of the main text, with $\ell = -1/\mathrm{Re}\, k$. We consider two limits. If the second component is fast, $|J_{22}| \gg \omega_f$, the last term is real and Eq. (S11) reduces to the isotropic result with an effective distance from onset. If instead the forcing is fast compared with the receiver's own relaxation, $\omega_f \gg |J_{11}|$, then $D_{\mathrm{eff}} k^2 \simeq i\omega_f$ and $\ell \simeq \sqrt{2D_{\mathrm{eff}}/\omega_f}$, which is independent of how far the receiver sits from its onset. This is why the measured penetration lengths saturate at a few cells instead of diverging as the receiver approaches its Hopf point. The pacemaker is off resonance, and the receiver acts as a spatial low-pass filter with a cut-off set by the forcing frequency rather than by the damping. Equation (S11) reproduces 52 measurements in the two biochemical models with a median error of 1% (Fig. 5F of the main text).

### 13 A relaxation receiver in Dictyostelium

The filtering predicted for soft-onset receivers in the main text rests on the normal form, which holds only near the Hopf point. A slow–fast cell leaves that range early. Below a Hopf point of the FitzHugh–Nagumo kind with a small timescale ratio $\varepsilon$ the rest state is a focus, but the small cycles born at onset grow into relaxation cycles within a parameter window exponentially small in $\varepsilon$ (the canard explosion). A drive larger than the canard amplitude meets an effective threshold, the middle branch of the slow manifold, and the excursion it triggers is close to all-or-none. We therefore expect such a receiver to divide like an excitable one, although its rest state is soft. In Dictyostelium both the single cell and the medium can be analysed from published data. It is also the organism in which centres and relays were first interpreted as cells on either side of an oscillatory boundary [7].

**The single cell is soft.** Sgro et al. [8] recorded cytosolic cAMP (Epac1camps FRET, 15-s sampling) in isolated cells given steps of extracellular cAMP, and deposited three representative cells per dose with summary statistics. We smoothed each trace (Savitzky–Golay, 5 samples, order 2) and took peaks of prominence at least 0.08 (pre-step noise 0.01–0.02). Every step evokes a spike of the same size (0.42, 0.43 and 0.45 at 1 nM, 100 nM and 10 $\mu$M; $n = 16$, 14, 11 cells). Below onset (1 and 10 nM) the spike is followed by a graded secondary peak at 0.23 and 0.32 of its size, 5.8 and 4.8 min later, and no full spike occurs spontaneously in 225 cell-minutes. This is the ringing of a focus, not the response of a node beside a saddle. The first sustained oscillation, at 100 nM, has 0.30 of the spike amplitude and a period of 4.6 min, close to the ringing period, and grows to 0.58 at 1 $\mu$M (Fig. S10A). This is the signature of a Hopf onset, consistent with the inference of Sgro et al. from their FitzHugh–Nagumo fit. Three doses cannot separate the period laws: a SNIC with onset between 10 and 100 nM is rejected against dose ($\chi^2 = 65$ for three points) but not against log dose, the variable the cells sense. The single cell also filters rather than divides. Given 5-min pulses of 10 nM every 6 min, i.e. with 1 min of rest, it responds to 17 of 21 pulses above noise, at a mean of 0.36 of full size, and a 10-s pulse gives a half-size response.

**Paced monolayers.** Ford et al. [9] paced aggregating monolayers expressing a photoactivatable adenylyl cyclase (bPAC) and the cAMP reporter Flamindo2 with a 1-s light pulse to a patch about 100 $\mu$m across at a fixed period, and deposited the movies. We used $X = 1 - F/\bar{F}$, with $\bar{F}$ a 10-min running mean, so that $X$ rises with cAMP, at 10 s per frame and 8.8 $\mu$m per pixel, averaged over annuli 44 $\mu$m wide around the patch. Pulse times are not deposited, so we fitted a single comb phase to the responses of the patch. In each annulus we measured the dominant period and the

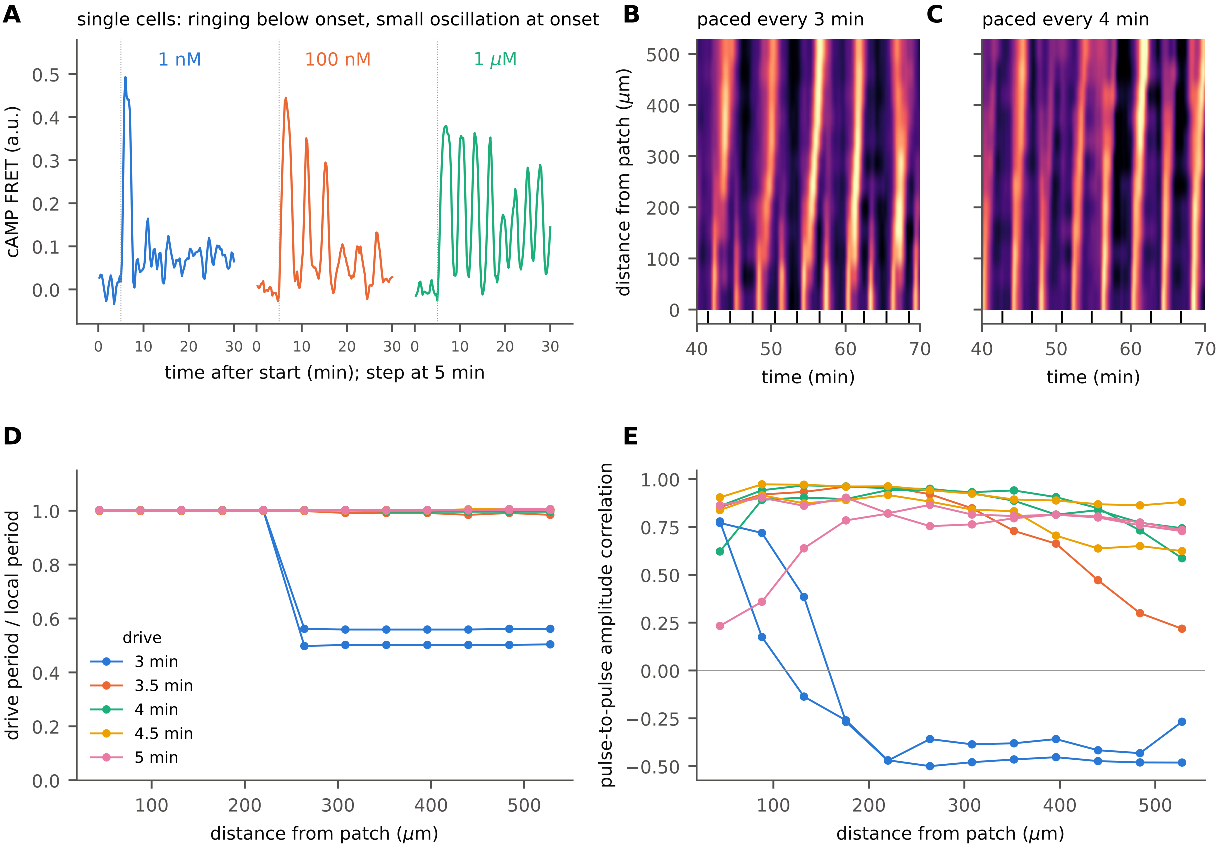


**Figure S10: Dictyostelium: a soft single cell in a dividing medium.** (A) Cytosolic cAMP in single isolated cells after a step of extracellular cAMP at 5 min (dotted), one cell per dose, from the source data of Sgro et al. [8]. At 1 nM a spike is followed by graded ringing; at 100 nM by a small sustained oscillation; at 1 $\mu$M the oscillation is larger. (B,C) Space–time plots of the cAMP signal (Flamindo2, annulus averages normalised per annulus) around a patch paced optogenetically every 3 and 4 min, from the movies of Ford et al. [9]; ticks mark the fitted pulse times. At 3 min every second wave stops near the patch; at 4 min every wave crosses the field. (D) Ratio of drive period to the local dominant period against distance from the patch, nine runs. (E) Lag-1 correlation of per-pulse response amplitudes against distance; negative values mean alternation. Both 3-min runs alternate from about 110–150 $\mu$m and divide 2:1 beyond 220 $\mu$m.

lag-1 correlation of the per-pulse response amplitudes, which is negative when strong and weak responses alternate.

At drive periods of 3.5 to 5 min all seven runs relay 1:1 to the edge of the field, with positive amplitude correlations (Fig. S10C–E). At 3.0 min both runs follow 1:1 near the patch, alternate in amplitude from about 110–150 $\mu$m, and from 220 $\mu$m onward carry one wave per two pulses (ratios 0.56 and 0.50; correlations $-0.4$ to $-0.5$). In the space–time plot every pulse leaves the patch and every second wave stops within the first 250 $\mu$m (Fig. S10B). The sequence with distance, 1:1, then alternation, then 2:1 block, is that of cardiac tissue paced faster than it recovers. The edge between 1:1 and 2:1 lies between 3.0 and 3.5 min, just above the single-cell recovery time of about 2.7 min (the rest at which Sgro's entrainment quality reaches 0.9 of its maximum, over 63 cells).

Two caveats apply. First, the 2:1 pattern is not stationary. In one run the far annulus starts at twice the drive period and drifts towards 4.2 min over two hours without locking 1:1, so the medium may be moving to a higher plateau, or changing as it aggregates. Second, the pulse times are inferred, not recorded. Neither caveat affects the alternation and the skipped waves, which are visible in the space–time plots.

Together, the rest state places the single cell in the soft class, and the medium divides. Hence relay is determined by the class the receiver shows at the amplitude of the drive, which for a relaxation cell is the excitable one.

### 14 Two biochemical models from Goldbeter's monograph

Goldbeter's monograph [10] collects the classical biochemical oscillators. Two of them fill gaps in Table 2 of the main text. We locate their onset and embed them as for the other models (RK4, 201 or 101 cells, the central 41 or 21 at the pacemaker value, no-flux ends, coupling $(D/2)$ times the discrete Laplacian).

**Canard onset in the Goldbeter–Dupont–Berridge calcium model.** Cytosolic calcium $Z$ and calcium in an $IP_3$-insensitive store $Y$ obey [11]

$$\dot{Z} = v_0 + v_1\beta - V_2 + V_3 + k_f Y - kZ, \qquad \dot{Y} = V_2 - V_3 - k_f Y, \tag{S12}$$

$$V_2 = V_{M2}\frac{Z^2}{K_2^2 + Z^2}, \qquad V_3 = V_{M3}\frac{Y^2}{K_R^2 + Y^2}\frac{Z^4}{K_A^4 + Z^4}, \tag{S13}$$

with the parameters of Fig. 9.10 of ref. [10] ($v_0 = 1$, $k = 10$, $k_f = 1$, $v_1 = 7.3$, $V_{M2} = 65$, $V_{M3} = 500$, $K_2 = 1$, $K_R = 2$, $K_A = 0.9$; $\mu$M and s). The control parameter is the saturation $\beta$ of the $IP_3$ receptor. The rest state loses stability at $\beta_H = 0.28895$ through a supercritical Hopf point ($T_H = 1.21$ s; the book quotes 0.2945 with rounded parameters). Just above it the cycle is small, 0.005 $\mu$M at $\beta_H + 2 \times 10^{-5}$ and 0.12 $\mu$M at $\beta_H + 5 \times 10^{-4}$. At $\beta_H + 6 \times 10^{-4}$ it is a relaxation cycle of 0.95 $\mu$M and 2.7 s (Fig. S11A). The explosion shows no hysteresis. Hence the soft regime spans 0.2% of $\beta$, and below $\beta_H$ the cell is a focus whose slow manifold acts as a threshold.

We embedded a pacemaker at $\beta_p = 0.4$ ($T = 1.04$ s) in receivers at $\beta_e = 0.28$, 0.25, 0.2, 0.1 and 0, coupling $Z$ only, for 60 s, and counted upward crossings of 0.8 $\mu$M at the pacemaker centre and 30 cells into the receiver over the last 60% ($\Delta t = 10^{-4}$ s). Below a coupling threshold the response decays within five cells: at $\beta_e = 0.28$ its amplitude is 0.03 $\mu$M at the first receiver cell and zero at the fifth. Above it every transmitted spike is full size (1.1–1.3 $\mu$M) and reaches the end of the chain. The threshold rises with the distance from onset, from $D \approx 0.7$ at $\beta_e = 0.28$ to 1.5 at 0.25 and 10 at 0.2, and nothing is relayed at $\beta_e \leq 0.1$ up to $D = 30$. Just above threshold the receiver responds to one spike in three to eleven; over most of the range it responds to one in two ($D = 1.5$–$10$ at $\beta_e = 0.28$, 5–30 at 0.25), and it reaches 1:1 at $D \geq 15$ and $D = 50$ respectively (Fig. S11B,C). The 2:1 plateau is set by refractoriness: the receiver's own relaxation period near onset, 2.6 s, is two and a half source periods. This is the excitable receiver of the main text, in a model whose bifurcation is a supercritical Hopf. The Li–Rinzel model, bounded below by the same bifurcation, filters (Fig. 5E of the main text). The two models differ by the canard.

**Hard onset in the minimal mitotic oscillator.** Cyclin $C$, the active fraction of cdc2 kinase $M$ and the active fraction of cyclin protease $X$ obey [12]

$$\begin{aligned}
\dot{C} &= v_i - v_d X\frac{C}{K_d + C} - k_d C, \\
\dot{M} &= V_1\frac{1 - M}{K_1 + 1 - M} - V_2\frac{M}{K_2 + M}, \qquad V_1 = V_{M1}\frac{C}{K_c + C}, \\
\dot{X} &= V_3\frac{1 - X}{K_3 + 1 - X} - V_4\frac{X}{K_4 + X}, \qquad V_3 = V_{M3}M,
\end{aligned} \tag{S14}$$

with $v_d = 0.25$, $K_d = 0.02$, $k_d = 0.01$, $V_{M1} = 3$, $V_2 = 1.5$, $V_{M3} = 1$, $V_4 = 0.5$, $K_c = 0.5$, $K_1 = \cdots = K_4 = 0.005$ (min$^{-1}$, $\mu$M). The control parameter is the cyclin synthesis rate $v_i$. The rest state loses stability at a subcritical Hopf point, $v_i = 0.01192$ ($T_H = 15.7$ min). A large cycle coexists with the stable rest state below it, down to a fold of cycles at $v_i = 0.01082$, where its cyclin amplitude is 0.06 and its period 21.6 min, both finite. The bistable window spans 9% of $v_i$. The thresholds come from zero-order ultrasensitivity alone, without the cdc2 positive feedback of later models.

We embedded a pacemaker at $v_i = 0.025$ in receivers held inside and below the window, with

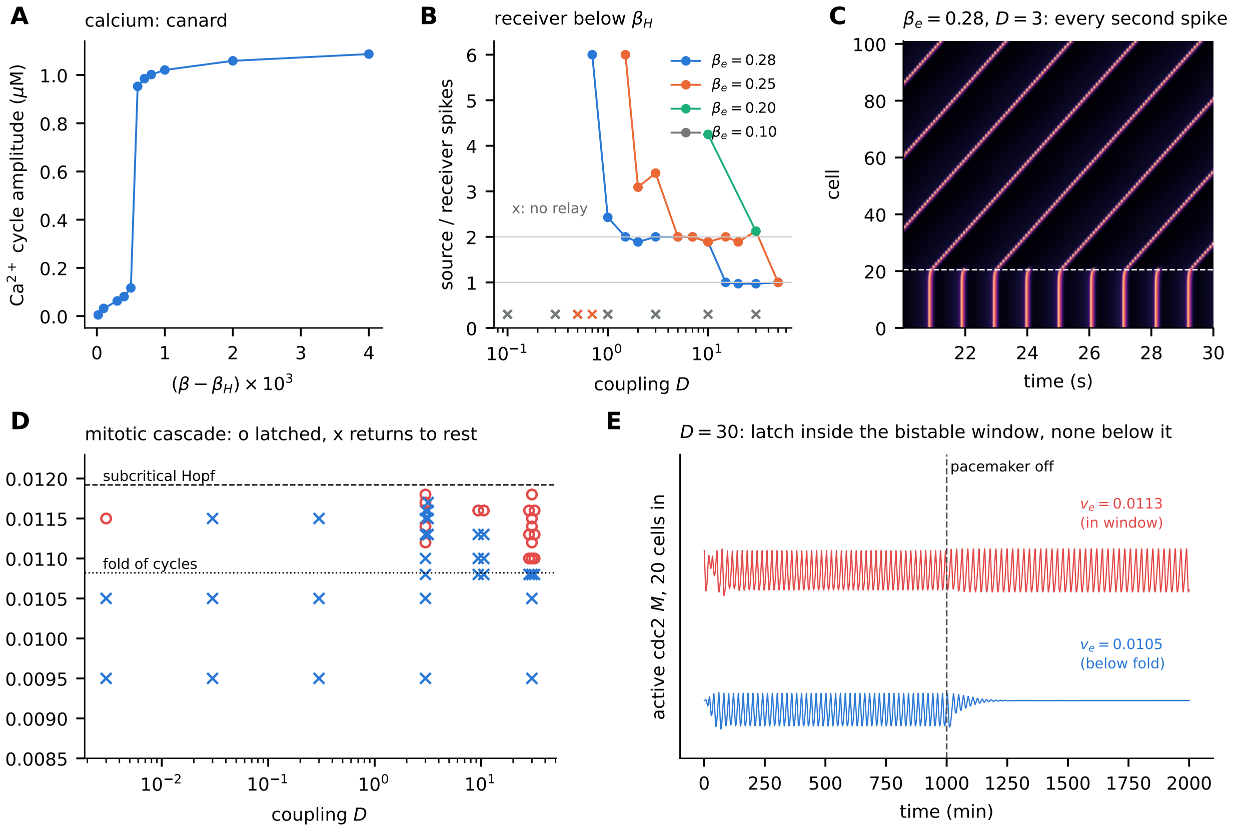


**Figure S11: Two models from Goldbeter's monograph.** (A) Goldbeter–Dupont–Berridge calcium model, single cell: cycle amplitude against distance above the supercritical Hopf point $\beta_H = 0.28895$. The cycle explodes from 0.1 to 1 $\mu$M between $\beta_H + 5 \times 10^{-4}$ and $\beta_H + 6 \times 10^{-4}$. (B) The same model as pacemaker ($\beta_p = 0.4$) in a receiver below onset: source spikes per transmitted spike, 30 cells into the receiver, against coupling, for four receiver values; crosses, no spike transmitted (ratios above six are drawn at six). (C) Cytosolic calcium against time and cell, $\beta_e = 0.28$, $D = 3$; the dashed line is the pacemaker edge. Every second source spike crosses, at full size. (D) Minimal mitotic oscillator: outcome after the pacemaker is switched off, against coupling and receiver $v_i$; circles, the receiver keeps cycling (latched); crosses, it returns to rest. Dashed, the subcritical Hopf point; dotted, the fold of cycles. Points offset horizontally are runs with different drive durations. (E) Active cdc2 fraction 20 cells into the receiver, $D = 30$, for a receiver inside the window ($v_e = 0.0113$, red) and below it (0.0105, blue); the pacemaker is switched off at 1000 min.

all three species diffusing as in a cytoplasm. We drove for 1000–3000 min, set the pacemaker cells to the receiver value and tested whether the tissue kept cycling for a further 1000–1500 min ($\Delta t = 0.002$ min). Below the fold ($v_e = 0.0095$, 0.0105, 0.0108 and lower) the tissue returns to rest after switch-off at every coupling from $D = 0.003$ to 30, although a strongly coupled receiver follows the drive while it lasts (Fig. S11E). Inside the window the strongly coupled receiver latches. At $D = 30$ the oscillating domain invades every receiver at $v_e \geq 0.0110$ and the whole chain keeps cycling after switch-off, independently of when the pacemaker is switched off; at $D = 10$ the threshold lies between 0.0113 and 0.0116 (Fig. S11D,E). The latching threshold therefore moves up into the window as coupling weakens, as front pinning predicts and as in Fig. 2F of the main text. At $D \leq 3$ the outcome inside the window depends on the timing of the switch-off and is not monotonic in $v_e$ (Fig. S11D). We attribute this to phase gradients across a weakly coupled oscillating domain, which lower its amplitude towards the unstable cycle, and have not resolved it.

### 15 Analysis of three published datasets

Two public datasets allow a test of the receiver without fitting any kinetics. One is a single-pulse source in a sheet below onset; the other is a medium above onset with several sources. A third tests a source, a pacemaker created by light in a cardiac monolayer. All analyses use only the deposited data.

**Apoptosis-triggered ERK waves in MCF10A monolayers.** Gagliardi et al. imaged starved MCF10A monolayers expressing ERK-KTR and H2B and found that an apoptotic cell triggers a radial pulse of ERK activity in its neighbours, through MMP-cleaved EGFR ligand [13]. Their source data (Mendeley Data doi:10.17632/kd3n5k784m.2) give tracked cytosol-to-nucleus ratios and the position and frame of every apoptosis, marked at nuclear shrinkage. We used the four starved experiments imaged every minute (39 fields, 1855 annotated apoptoses) and kept the 1072 events with no other apoptosis within 150 pixels between 60 min before and 40 min after. At the frame of shrinkage the neighbour layer of every cell is its graph distance from the dying cell on the Delaunay triangulation of the nuclei, and its response is the maximum of the ratio over the next 40 min minus its median over the preceding 20. Cells within 150 pixels of any other apoptosis in that window are excluded. Two nulls use the same measurement: random cells at the same time and in the same field, at least 250 pixels from any apoptosis (null A, three per event), and the same position shifted by 2–5 h (null B). A neighbour counts as firing when its response exceeds the 95th percentile of null A in its own experiment.

The fraction of neighbours that fire is 31% [29, 33] in the first layer, 14% in the second and 8% in the third, against 5% in every layer for null A and 3% for null B, and it reaches the null level by the fourth layer (Fig. S12A). To separate how many cells fire from how strongly, we fitted each cell's response layer by layer with the measured null-A distribution as the noise kernel. A graded model shifts every cell's response by an amount that decays with layer, either exponentially or freely layer by layer; an all-or-none model lets a fraction of cells fire at one amplitude, the fraction falling logistically with layer; a third model adds a taper $e^{-(k-1)/\ell}$ to the amplitude of those that fire. In each experiment the best graded model is worse than the tapered all-or-none model by 343–957 in AIC, and the untapered one is worse by 26–42. For null B the result is reversed. The graded model is preferred and the fitted firing fraction is zero, so the comparison does not favour all-or-none by construction. The fitted probability of firing is 0.71–0.81, 0.32–0.49, 0.09–0.25 and 0.02–0.10 in layers one to four, while the size of the pulses that fire falls by 12–25% per layer (Fig. S12B). Hence distance determines mainly whether a cell fires, and much less how strongly.

Evoked pulses in the first layer are 1.14 [1.12, 1.17] times the size of spontaneous pulses picked up by the same measurement in null A (1.08–1.13 by experiment), close to but not equal to one. Responders peak 12, 17, 21 and 25 min after shrinkage in layers one to four, one layer per 4–5 min; null responders peak anywhere in the window. The wave needs the ligand. In a second deposited experiment, imaged every five minutes, the mean change of the ratio in the first layer over the first 20 min is 0.105 [0.085, 0.127] with vehicle (72 events), 0.117 [0.070, 0.168] under Akt inhibition (27) and 0.014 $[-0.003, 0.030]$ under MMP inhibition (30); a slow rise of about 0.06 at 40–60 min survives MMP inhibition and is not the wave (Fig. S12C).

The published figures give 90, 30 and 10% of neighbours pulsing in layers one to three [13]. Our fractions are lower because every annotated apoptosis enters and the threshold is set by the null. The range against EGF and the effect of EGFR inhibition could not be tested with the deposited tracks.

**Mitotic waves in frog egg extract.** Puls et al. loaded cycling *Xenopus* extract carrying a Cdk1 FRET sensor into tubes 4–13 mm long and followed mitotic waves for up to a day at five-minute intervals, with or without sperm nuclei and with or without a reservoir of metaphase-arrested (CSF) extract at one end [14]. The deposit (Zenodo doi:10.5281/zenodo.10583185) holds 57 kymographs. In each, mitoses are peaks of the detrended signal at every position, linked into waves between neighbouring positions. Here every region oscillates, so this is a test of the medium above onset rather than of a receiver below it.

Without a reservoir (12 tubes) every position completes the same number of cycles to within a median of one, and the local period varies along a tube by 7.1% [6.6, 7.8] within a cycle, against

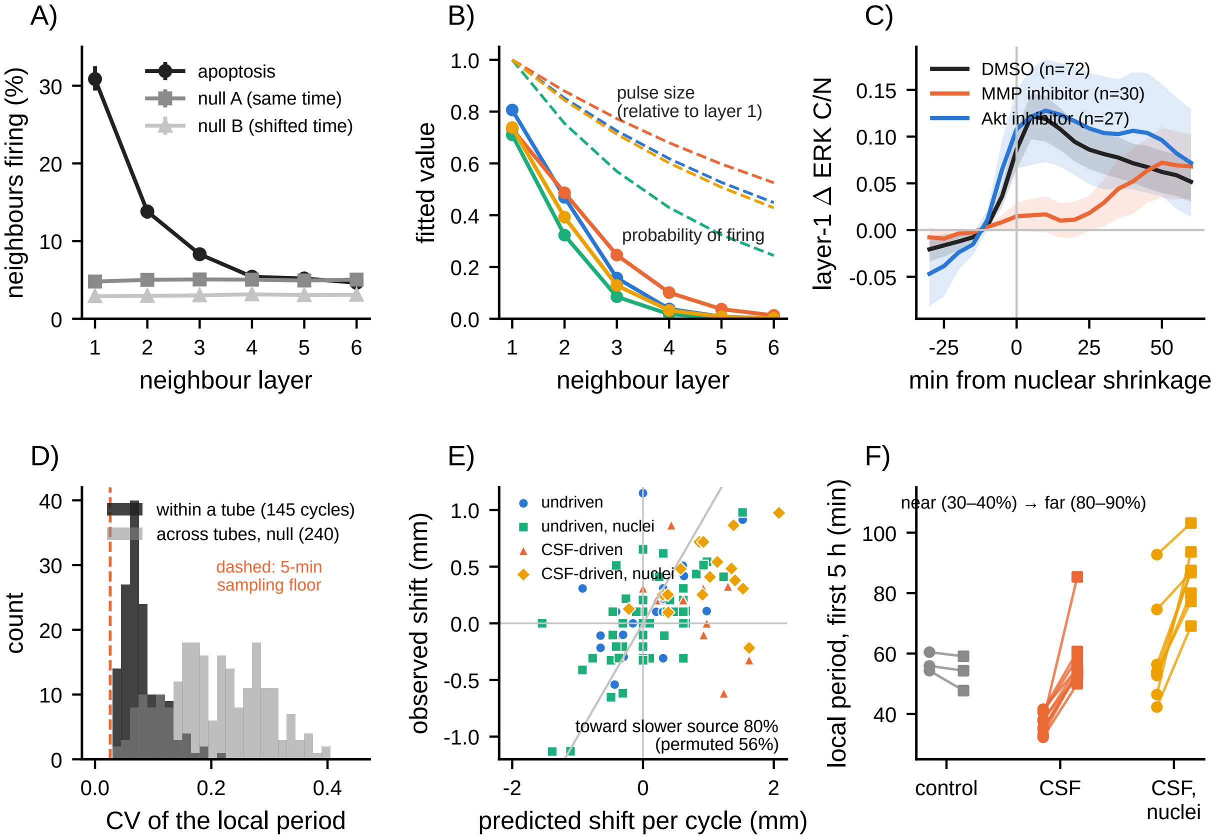


**Figure S12: Two published datasets.** (A–C) Apoptosis-triggered ERK waves in starved MCF10A monolayers, source data of Gagliardi et al. [13]. (A) Fraction of neighbours firing against Delaunay layer for 1072 isolated apoptoses and for the two nulls; error bars, 95% intervals from resampling events. (B) Fits of the tapered all-or-none model, one colour per experiment: probability of firing (solid) and size of the pulses that fire relative to the first layer (dashed). Graded models are worse by 343–957 in AIC. (C) Mean change of the ERK ratio in first-layer neighbours around nuclear shrinkage with vehicle and under MMP (batimastat) or Akt (AZD5363) inhibition; bands, 95% intervals over events. (D–F) Mitotic waves in cycling frog egg extract, data of Puls et al. [14]. (D) Coefficient of variation of the local period along a tube within one cycle (12 undriven tubes), against the same quantity across tubes of the same condition; dashed, the level expected from five-minute sampling. (E) Shift of a collision line between successive waves against the kinematic prediction; the grey line is equality. (F) Local period near (30–40% of the length) and far (80–90%) from the CSF reservoir in each tube over the first five hours; controls are undriven tubes of the same extract.

21% between tubes of the same condition and 2.6% expected from the sampling alone (Fig. S12D). The tube is locked 1:1 over a centimetre, with no phase slips, while the waves slow from faster than the imaging can resolve to 50–100 $\mu\mathrm{m\,min}^{-1}$, the phase-to-trigger sequence of the original study.

Where waves from two sources meet they annihilate, and the arrival-time profile of each wave has a maximum there. Between successive waves this collision line moves by $\Delta x = (T_2 - T_1)\, c_1 c_2/(c_1 + c_2)$ if the two sources keep their own periods $T_1, T_2$ and send waves at speeds $c_1, c_2$. The line always moves towards the slower source. On 90 steps of a collision line in 24 tubes the observed shift points towards the slower source in 80% of cases, against 56% when the predictions are permuted among steps ($p < 2 \times 10^{-4}$), and in 79 and 81% separately for tubes without and with nuclei (Fig. S12E). The size is less well reproduced: the regression of observed on predicted shift has slope 0.33 [0.20, 0.45], as expected if the slower source is itself reset by incoming waves and its free period overstates the difference. The reservoir behaves as the faster source: it is faster than the interior source it meets in 92% of 24 pairs (median periods 45 against 65 min), the collision line moves away from it in 84% of steps, and it takes over the whole tube in 6 of the 9 tubes without nuclei that contain interior sources (median 163 min) and in 4 of the 8 with nuclei, all of which contain them (median 293 min) before the waves stop.

A held mitotic state is not an oscillator, yet near the reservoir the medium cycles at 37.7 min [34.3, 40.6] against 55.9 min in undriven tubes of the same extract. Not every such wave reaches the far end: there the period is 54.5 min [53.0, 58.4], the ratio of far to near period is 1.49 [1.42, 1.57] against 0.97 in the controls, and 0.76 [0.64, 0.88] of the mitoses counted near the reservoir occur far from it (Fig. S12F). The far period follows the near one across tubes ($r = 0.76$, nine tubes), which suggests 3:2 locking rather than an independent far end, but five-minute sampling cannot resolve it. The analysis of driven tubes uses the ten driven tubes without nuclei, eight with nuclei and three controls prepared from the extract of 4 August 2021. The driven tubes of 30 June 2021 are half occupied by the spreading arrested zone and too short for the detection to separate waves from noise, and are excluded.

**A light-induced pacemaker in a cardiac monolayer.** Teplenin et al. depolarised a patch of a neonatal rat cardiomyocyte monolayer expressing CheRiff with constant light [15]. The single illuminated cell rests. The patch oscillates only after a train of electrical waves of suitable period and number has crossed it, and keeps oscillating after the train. The patch is therefore a source created by coupling, and it is bistable. The deposit (Dryad doi:10.5061/dryad.dz08kpsbh) holds 905 optical recordings of 59 monolayers at 6 ms per frame. We binned them to 640 $\mu$m pixels, located each wave by its earliest-activating pixels, and assigned it to the pacing electrode or to the patch. Ectopic periods are taken from runs of at least four patch waves.

The ectopic period is 0.60 s (5–95%: 0.41–0.85 s; 382 runs in 44 monolayers). It lengthens as the light is lowered towards the weakest setting that still supports activity, by a median factor of 1.32 (range 0.73–1.98, 21 monolayers), and it does not diverge (Fig. S13B). In the one monolayer stepped finely near this edge the period is 0.73, 0.74, 0.74 and 0.71 s at 800, 830, 860 and 880 mV of LED drive. A SNIC source would diverge as a square root and is excluded. The first ectopic interval after a successful train equals the steady interval (ratio 1.00; 10–90%: 0.93–1.10; 156 runs), and the last interval before an oscillation stops on its own equals the median (1.02; 0.96–1.15; 58 runs) (Fig. S13C). Hence the patch jumps onto a cycle that already exists, which is the latch of the hard-onset receiver, and it leaves the cycle at finite period, without slowing near a saddle. In monolayer s26 no damped ringing follows a failed train, as in the authors’ simulations, so the rest state behaves as a node rather than a focus. These observations are consistent with a homoclinic or saddle-node-loop source, as the authors propose. They do not separate a homoclinic orbit from a fold of cycles.

Switching on depends on the train period (Fig. S13D,E). Of 266 trains in 41 monolayers, 64–70% switch the patch on at train periods between 0.9 and 1.4 times the ectopic period, against 16–37% outside. The window is fixed in absolute period, not relative to the ectopic period. A logistic fit in the train period alone describes it as well as one in the ratio, and adding the ectopic period does not improve the fit ($p = 0.36$). At 600 ms the fraction switched on does not depend on the ectopic period, which ranges from 0.4 to 0.9 s. Hence the train does not lock the patch to its latent cycle. It accumulates a push across a threshold, limited by refractoriness at short periods (at 300 ms the tissue drops pulses) and by decay between pulses at long ones. Outcomes detected in this way agree with the labels of the recordings in 85% of labelled trains. The recordings last 6–24 s, and a light-off cannot be excluded as the cause of some stops.

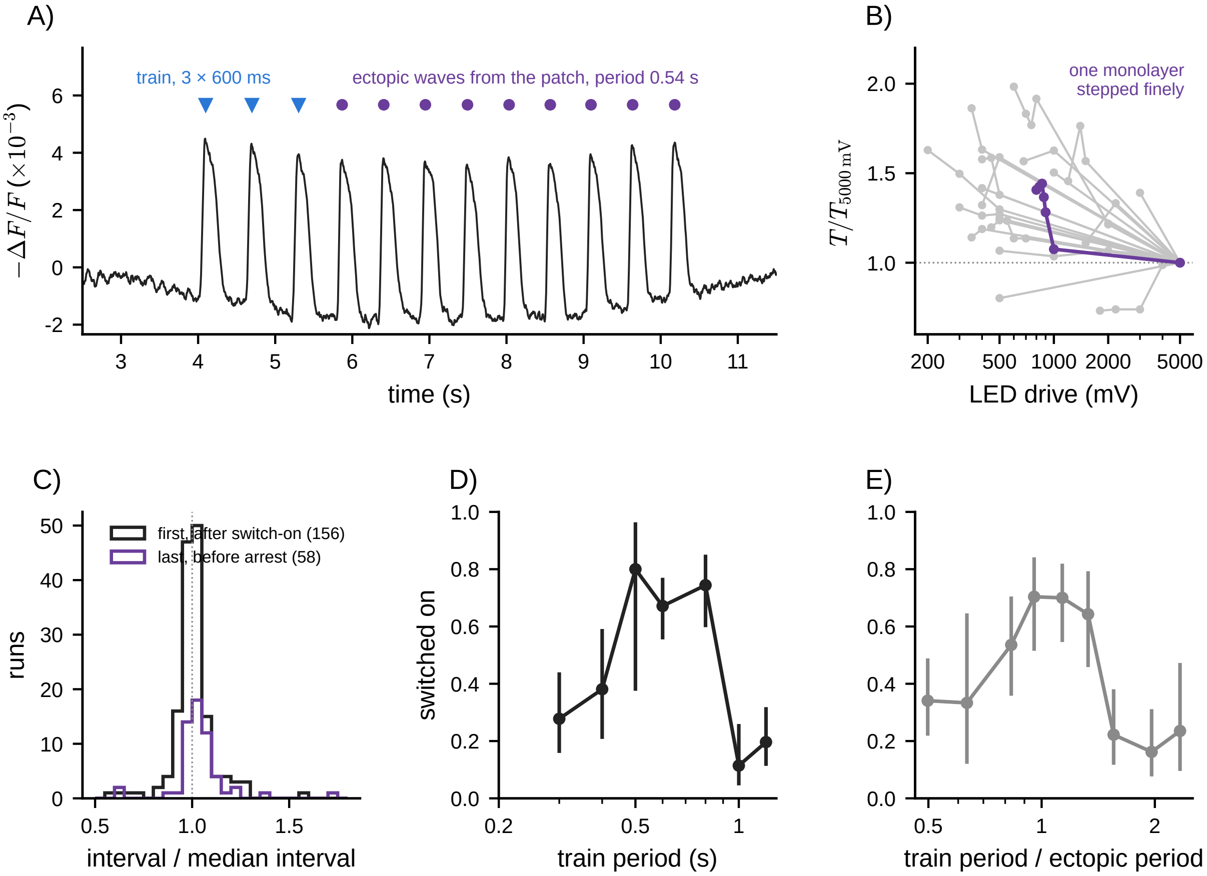


**Figure S13: A light-induced pacemaker in a cardiac monolayer.** Deposited recordings of Teplenin et al. [15]. (A) Field-averaged voltage signal of monolayer s26. Three electrical pulses at 600 ms (triangles) switch on ectopic waves from the illuminated patch (circles), which continue after the train with period 0.54 s. (B) Ectopic period against LED drive, normalised to full drive (5000 mV), one line per monolayer; coloured, the monolayer stepped finely near the lowest drive that supports activity. (C) First interval after switch-on and last interval before a spontaneous stop, each divided by the median interval of its run. (D) Fraction of trains that switch the patch on, against train period; bars, 95% Wilson intervals. (E) The same against train period divided by the ectopic period of the same monolayer and drive.

### 16 Ramp shape and the backward-indexed exponent

Let $\tau = t_f - t$ be the time to arrest and $q(\tau)$ the distance above onset. Indexing cycles backwards from the last completed one gives

$$\frac{\mathrm{d}\tau}{\mathrm{d}k} = T\big(q(\tau)\big). \tag{S15}$$

The two signatures on a linear ramp are shown in Supplementary Movie S15.

**Power ramp.** Take $q = A\tau^p$. For a SNIC, $T = \pi q^{-1/2} \propto \tau^{-p/2}$, so $\tau^{p/2}\mathrm{d}\tau \propto \mathrm{d}k$ and

$$\tau \propto k^{2/(p+2)}, \qquad T \propto k^{-p/(p+2)}, \qquad N_{\mathrm{remaining}} \propto \tau^{(p+2)/2}. \tag{S16}$$

A transversal crossing has $p = 1$ and gives $-1/3$ and $\tau^{3/2}$. For a soft onset $T$ is constant, so $\tau \propto k$ and $A = \sqrt{q} \propto k^{p/2}$, positive for every $p > 0$. Hence no ramp makes a soft-onset amplitude fall towards arrest. For a saddle homoclinic $T = T_0 - \lambda_u^{-1} \ln q = T_0 + (p/\lambda_u) \ln(\tau^*/\tau)$, with $q = (\tau/\tau^*)^p$. Close to arrest the logarithm dominates, and Eq. (S15) integrates through the logarithmic integral, $(p/\lambda_u)\, k = -\tau^* \operatorname{li}(\tau/\tau^*) \simeq \tau/\ln(\tau^*/\tau)$. Inverting with the Lambert function gives $\tau \simeq \tau^* \varepsilon \ln(1/\varepsilon)$, with $\varepsilon = pk/(\lambda_u \tau^*)$, and hence

$$T \simeq T_0 + \frac{p}{\lambda_u}\left[\ln\frac{1}{\varepsilon} - \ln\ln\frac{1}{\varepsilon}\right], \qquad \varepsilon \ll 1. \tag{S17}$$

To leading order $T \simeq -(p/\lambda_u)\ln k$ for every $p$: the ramp changes the coefficient and not the form. The double logarithm is not small, a third of the leading term at $\varepsilon = 0.01$, and it lowers the apparent coefficient. Integrating Eq. (S15) exactly, with $T_0$ retained, over the last six cycles, $c - b\ln k$ fits the period to within 1% when $\tau^*$ exceeds about twenty periods and $p/\lambda_u$ does not exceed $T_0$, within 4% when only one of the two holds, and not at all when both fail; when both hold the fitted $b$ lies between 0.6 and 0.9 times $p/\lambda_u$. The logarithm is therefore a ramp-independent signature of form, while its slope cannot be read as $p/\lambda_u$. Hence the power-versus-logarithm comparison in the main text depends on the class alone, while the value of the power-law exponent depends on the class and the ramp together.

**Exponential ramp.** A driver decaying exponentially towards a floor below threshold, $q(\tau) = q_\infty(e^{\tau/t_d} - 1)$, is linear in $\tau$ near arrest and exponential far from it. For a SNIC, Eq. (S15) then gives local exponents between $-1/3$ near arrest and $-1$ far from it, so the exponential family can only be steeper than the linear ramp. Fitted freely to the segmentation-clock periods, it reduces to $k^{-1/3}$, with a residual of $5.8 \times 10^{-2}$ against $7.7 \times 10^{-4}$ for a free power law. The data are shallower than $-1/3$.

**Survivorship in the pooled exponent.** Pooling medians across cells is biased, because the cells that contribute at large $k$ are those that ran for many cycles, and by Eq. (S16) those are the cells with the slowest ramps and hence the longest periods. For $p = 1$ the prefactor of $T = Ck^{-1/3}$ obeys $C \propto r^{-1/3}$, and a cell entering the window at a fixed $q_0$ completes $m \propto r^{-1}$ cycles, so $C \propto m^{1/3}$. This relation follows from the law itself and is not a free parameter. Simulating 172 cells with the observed distribution of run lengths (172, 156, 127, 83, 42 and 10 cells reaching $k = 1 \ldots 6$), a true exponent of $-1/3$ and log-normal scatter, and re-measuring as for the data, returns a pooled exponent of $-0.223 \pm 0.019$ and a per-cell median of $-0.333 \pm 0.009$ over 400 realisations. The per-cell statistic is unbiased and the pooled one is not. The gap between them in the data, $-0.172$ against $-0.245$, is close to that predicted by the simulation.

**The exponent from the unbinned cycles.** Binning discards the information that identifies the exponent, so we also fit the 594 individual cycles by maximum likelihood. Write

$$\ln T_{i,k} = \mu + a\ln k + b_i + \varepsilon_{i,k}, \qquad b_i \sim \mathcal{N}(0, \sigma_b^2), \quad \varepsilon \sim \mathcal{N}(0, \sigma_\varepsilon^2), \tag{S18}$$

with one random intercept $b_i$ per cell, which represents the per-cell prefactor. The likelihood is exact, the covariance of each cell being $\sigma_\varepsilon^2 \mathbf{1} + \sigma_b^2 \mathbf{1}\mathbf{1}^\top$, and the slope is then identified from contrasts within cells rather than from the trend of the prefactor across them. The maximum-likelihood estimate is $a = -0.207$ with a 95% profile interval $[-0.225, -0.184]$, $\sigma_\varepsilon = 0.166$ and $\sigma_b = 0.126$; the within-cell least-squares estimator, which makes no assumption about how the prefactor is distributed, gives $a = -0.229 \pm 0.013$ with a cluster-robust error. Trimming the short-period outliers moves it between $-0.21$ and $-0.25$, and restricting to the 83 cells with at least four cycles gives $-0.248 \pm 0.013$. The value $-1/3$ lies outside all of these intervals. In ramp terms, $p = -2a/(1 + a)$ gives $p = 0.52$ [0.45, 0.58] from the maximum-likelihood estimate and 0.59 from the within-cell estimator, with a range of 0.53 to 0.66 over the same trims. ERK wave counts give $p \simeq 0.4$ from the integrated form, Eq. (S16), in a different species and a different observable. Both indicate a control parameter that falls faster near arrest than a constant-rate crossing, or a clock that stops before the saddle node (see below), and both exclude an exponential approach, which slows down near arrest.

Survivorship bias does not account for the distance from $-1/3$. Simulating a true $-1/3$ with the observed run lengths and the prefactor–run-length coupling of the previous paragraph returns $-0.334 \pm 0.013$ for the within-cell estimator and $-0.303 \pm 0.013$ for the mixed model. Hence the bias is about 0.03 in this design, whereas 0.10 would be needed.

The same fit yields three further results. First, the law accounts for a small part of the variance: $\mu + a \ln k$ accounts for 18% of the variance of $\ln T$, and of the rest 38% is the cell-to-cell prefactor and 62% is cycle to cycle. The trend is nevertheless highly significant because there are 594 cycles. Second, a parametric-bootstrap check with 400 replicates, taking the six binned medians as the statistic, puts all six inside the model's 95% band when the exponent is free and only one of six when it is pinned at $-1/3$. In this sense the fitted line of Fig. 6B describes the data and a linear ramp does not. Third, adding a random slope to Eq. (S18) returns a standard deviation of zero and no improvement in likelihood, so the spread of per-cell exponents in Fig. 6C is the noise of fitting three to six points, not a distribution of ramps across cells.

We fit the candidate laws in the same space with the same error model to compare their forms. Taking $\ln T$ as above, the logarithm $T = c - b \ln k$ of a saddle homoclinic attains AIC $= -264.7$, an exponential $T = Ce^{-rk}$ reaches $-262.5$ and the power law with a free exponent $-261.2$, so the three are separated by 3.5 and cannot be distinguished, with Akaike weights of 0.67, 0.22 and 0.11. A power law with the exponent pinned at $-1/3$ reaches $-172.3$ and a constant period $-75.5$. Hence the data determine the quadrant but not the bifurcation within it.

**An offset in the cycle index.** The ramp is not the only way to make the exponent shallow. If the clock stops a little before it reaches the saddle node, the last completed cycle sits at a finite distance from the singularity and Eq. (S16) becomes $T \propto (k + k_0)^{-p/(p+2)}$, where $k_0$ is the number of cycles the clock would still have completed. Indexing from the last completed cycle does not by itself produce an offset: integrating the theta neuron, $\dot{\theta} = 1 - \cos\theta + (1 + \cos\theta)\, q$, on a linear ramp and counting back from its last spike gives $k_0 \simeq 0$ and the exponent $-1/3$, with or without weak noise. An offset does flatten a power law fitted from $k = 1$: an exact $-1/3$ with $k_0 = 0.8$ returns $-0.235$, $-0.248$ and $-0.257$ over the last four, six and eight cycles. Fitted with the error model of Eq. (S18), $T = C(k + k_0)^{-1/3}$ is the best of the candidate laws, with $k_0 = 1.2$ and AIC $= -265.9$. The free power law, with as many parameters, lies 4.7 above it, the logarithm 1.2 and the logarithm with an offset 1.0, while a free exponent together with an offset is not constrained ($a = -0.52$, $k_0 = 3.1$). Cell by cell, $-1/3$ with its own offset fits the 83 cells with at least four cycles as well as a free exponent does (median ratio of residuals 0.98), with a median $k_0 = 0.8$. No offset rescues a soft onset: an excursion growing as $(k + k_0)^{1/2}$ lies 229 above a free power law in AIC. Hence the periods establish that the last cycles are shorter than a constant-rate crossing of a SNIC allows, but not whether the ramp steepens at arrest, $p \simeq 0.6$, or the clock stops about one cycle short of the saddle node with $p = 1$.

### 17 Application of the classification to the vertebrate segmentation clock

The segmentation clock is the best characterised wave train in development. The laboratories of Aulehla and of Oates have studied it most quantitatively, and their measurements can be interpreted with our classification. We discuss them here because the interpretation is specific and in two places resolves an apparent contradiction.

**Period and amplitude at arrest.** The quadrants of Fig. 1C are distinguished by which of period and amplitude stays finite at onset. A soft onset has a cycle whose radius shrinks as $\sqrt{q}$ at a period that does not change; the excitable quadrant has the opposite, a finite amplitude and a period that diverges. Oates and co-workers measured this directly at the single-cell level [16]. Tracking maturing zebrafish presomitic mesoderm (PSM) cells, in the embryo and in isolation, they find that successive cycles slow in 79% of cases in the embryo and 81% in culture, that the peak reporter intensity *rises* in 92% of successive cycles in the embryo and 72% in culture, and that the oscillation then arrests abruptly at a last peak rather than fading. A supercritical Hopf does not produce a cycle whose amplitude grows before an abrupt termination, whereas a bifurcation of the excitable quadrant does. In our reading of the isolated cells the median excursion rises more than twofold over the last six cycles (Fig. S14A).

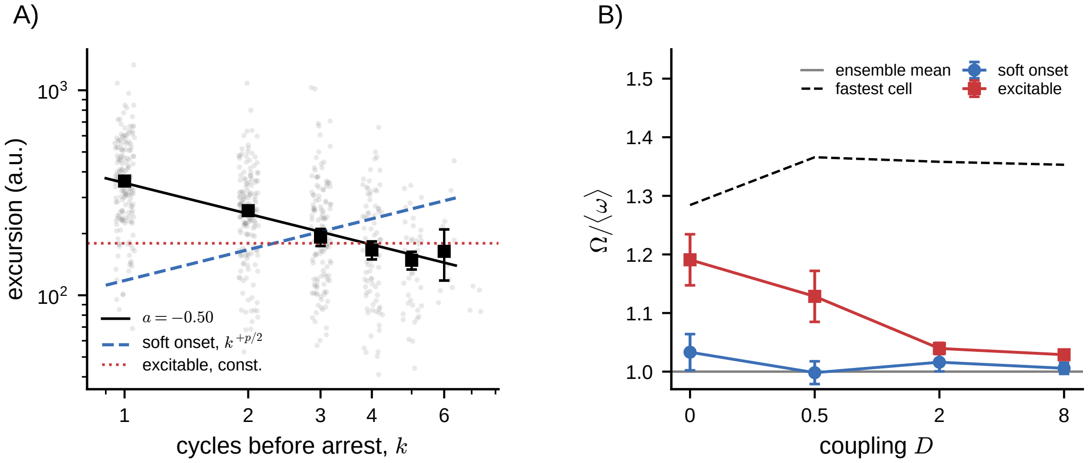



**Figure S14: Excursion at arrest, and the ensemble test.** (A) Zebrafish presomitic mesoderm cells cultured in isolation [16]: median peak-to-trough excursion against cycles before arrest $k$ (error bars as in Fig. 6B of the main text), with the unbinned single-cycle measurements behind. It rises towards arrest, opposite in sign to the soft-onset prediction $k^{+p/2}$, drawn for $p = 1$. (B) Collective frequency $\Omega$ of $N = 64$ coupled oscillators with a $\pm 20\%$ spread of natural frequencies, normalised by the mean of the inputs; six realisations per point, error bars the standard deviation. A soft-onset ensemble averages; an excitable one runs fast, the more so the weaker the coupling.

Aulehla and co-workers identify the same quadrant from entrainment rather than from free running [17]. Driving the mouse segmentation clock with periodic pulses of a Notch inhibitor, they measure the phase response curve and find it “not sinusoidal but essentially 0 or strongly negative”, from which they conclude that the clock “has characteristics reminiscent of a highly non-linear oscillator close to an infinite period bifurcation”. A soft onset gives a near-sinusoidal response, because the cycle is a circle traversed at constant speed and every phase is equally susceptible. An infinite-period bifurcation gives a response that is flat over most of the cycle and large in one narrow window, because the trajectory passes slowly through a ghost and is sensitive only there. Hence the two laboratories, with two species and two assays, identify the same quadrant.

**Arnold tongues and the locking diagram.** Sanchez and co-workers obtain 1:1 locking over zeitgeber periods from 120 to 180 minutes about a free-running period of 140 minutes, and 2:1 entrainment at 300 and 350 minutes [17], in the plane of zeitgeber strength against zeitgeber period. Figure 3C of the main text shows the same structure in the plane that a tissue can set, the coupling $D$ against the receiver’s distance from its own onset $q_e$. Scanning coupling at fixed detuning, e.g., by titrating Notch coupling, should expose the Farey staircase between 1:1 and 2:1. Its plateaus are narrow and may be visible only under strong driving, the condition in which 2:1 is seen.

**Frequency averaging and winner-takes-all.** Aulehla’s laboratory has published both answers to the question of whether an ensemble of these oscillators has a pacemaker. Reaggregated mouse PSM cells converge to a collective period equal to the *arithmetic mean* of the input periods, 150 minutes for inputs titrated between 120 and 180, which was read as evidence against a pacemaker [18]. Mixing experiments with controlled input distributions instead give “winner-takes-it-all”, the collective rhythm matching one of the inputs, and are described by nonreciprocal, phase-dependent coupling [19].

These read as contradictory only if the coupling is assumed to be of one kind. Oscillators that interact smoothly and at every phase average their frequencies, which is the Kuramoto result and the soft-onset behaviour. Elements that interact only in a narrow window of their cycle do not average, because the fastest one entrains the rest, which is the classical outcome for competing pacemakers in an excitable medium. The difference between the two results therefore indicates that the interaction is pulse-like, as does the flat phase response curve of [17]. In this interpretation the two experiments agree with each other and with the quadrant indicated by the single-cell data of [16]. An ensemble of 64 coupled oscillators shows both outcomes in the excitable class and only averaging in the soft-onset class (Fig. S14B).

**Ensemble simulation.** We simulate $N = 64$ oscillators on a ring with nearest-neighbour diffusive coupling of strength $D$ and natural frequencies drawn uniformly over $\pm 20\%$ of the mean. Soft onset: Eq. (3) of the main text at $q = 0.05$ with $\omega_0 = \omega_i$. Excitable: Eq. (6) at $q_i = (\omega_i/2)^2$, which gives each element the natural frequency $\omega_i$ through $\omega = 2\sqrt{q}$. Runs of 4000 time units, last half analysed; the collective frequency is the dominant spectral peak of the mean field, and each point is six realisations. Normalised by the mean of the natural frequencies, the soft-onset ensemble gives 1.00–1.03 across couplings, and the excitable ensemble gives $1.19 \pm 0.04$ uncoupled, $1.13 \pm 0.04$ at $D = 0.5$ and 1.03 at $D = 8$, against a fastest cell at 1.28–1.36 (Fig. S14B).

**Kinematic and relayed waves.** The wave pattern of the PSM is kinematic: cells time themselves and the waves carry no transport [16, 20, 21]. The waves of this work are relayed. The two are not alternatives. A tissue whose cells sit above their own onset carries kinematic waves set by a frequency gradient, and a tissue whose cells sit below it can only relay. The PSM contains both, because cells cross the onset at the determination front. We therefore predict that the wave changes character in the anteriormost PSM, from kinematic to relayed. If the last cycles before arrest are triggered by the neighbour, their amplitude should be independent of how far the cell is from its own onset, and their timing should depend on coupling.

**Limits of the present data.** No divergence of the period has been observed. The measured lengthening is about 1.5-fold in cell-tracked zebrafish and across the mouse PSM, and arrest intervenes first, so a SNIC approached but not reached, a saddle homoclinic and a timer that simply stops are all compatible with the data. Three measurements would determine the bifurcation: the period law against a control parameter near arrest, the coupling scan for the Farey staircase, and whether the response to a perturbation of one cell propagates with a threshold.

### 18 Locating a noisy bifurcation without assuming the ramp

The period laws of the main text assume a deterministic crossing. With noise, a SNIC oscillator fires before its onset, the period no longer diverges, and the rate rises smoothly through $q = 0$. The onset can still be located, because in the normal form the noise sets its own units. Near a SNIC the phase obeys the quadratic integrate-and-fire (QIF) equation

$$\dot{\phi} = I + \phi^2 + \sqrt{2D}\,\xi(t), \tag{S19}$$

with a spike at $\phi = +\infty$ and reset to $-\infty$. Writing $\phi = D^{1/3}x$, $t = D^{-1/3}s$ and $I = D^{2/3}\mu$ gives $\mathrm{d}x/\mathrm{d}s = \mu + x^2 + \sqrt{2}\,\xi(s)$, in which $\mu$ is the only remaining parameter. Hence the coefficient of variation of the intervals is a function of $\mu$ alone, $\mathrm{CV} = C(\mu)$, and the rate is $D^{1/3}F(\mu)$. $C$ falls monotonically from 1 deep below onset, where firing is Poisson, towards 0 far above it, and $C(0) = 0.60$ at the deterministic bifurcation. Within this noisy QIF description, a measured CV therefore gives $\mu$ with no assumption on how $I$ changes in time. The time at which $\mu$ crosses zero is the onset.

Both maps can be computed exactly. With $\Phi(x) = \mu x + x^3/3$, a reflecting wall at $-L$ and absorption at $L$, the moments of the first-passage time are given by the recursion

$$T_n(x) = n \int_x^L \mathrm{d}z\, e^{-\Phi(z)} \int_{-L}^z \mathrm{d}y\, e^{\Phi(y)}\, T_{n-1}(y), \qquad T_0 = 1, \tag{S20}$$

evaluated at $x = -L$, which yields $F = 1/T_1$ and $C = \sqrt{T_2 - T_1^2}/T_1$. We take $L = 10$. Larger values change the results only beyond the fourth digit. At large $\mu$ we recover $T_1 = \pi/\sqrt{\mu}$. The local statistic $\mathrm{CV}_2$, the mean of $2|T_{i+1} - T_i|/(T_{i+1} + T_i)$ over successive intervals, is insensitive to slow drift of the rate. Its map $C_2(\mu)$ has no closed form. We obtained it by integrating Eq. (S19) (Euler–Maruyama, $\Delta s = 2 \times 10^{-3}$, 4000 intervals per value of $\mu$), checking the simulated rate and CV against Eq. (S20). The scaling also provides a test. If $D$ is constant, the measured rate divided by $F(\mu)$ at the inferred $\mu$ is $D^{1/3}$ in fixed units and must stay flat in time. A drift of this ratio indicates that a parameter other than the distance to onset is changing.

**The first heartbeats.** Jia et al. recorded the first two to three hours of beating in 39 zebrafish embryos and deposited every detected beat [2]. They define the onset as the first pair of consecutive intervals shorter than 120 s. We computed CV and $\mathrm{CV}_2$ in 10-min windows from onset and inverted each (Fig. S15A). By CV, the median drive crosses zero at 29 min (95% bootstrap interval over embryos 23–36 min). By $\mathrm{CV}_2$, it crosses zero at 10 min (5–17). Windows of 5 and 15 min give 28–30 and 6–8 min, and discarding events smaller than half an embryo's typical beat changes neither estimate. The two statistics disagree because in the first ten minutes CV is 1.1 and $\mathrm{CV}_2$ is 0.6. No oscillator at constant $\mu$ produces this pair. Slow modulation of the rate inflates CV and leaves $\mathrm{CV}_2$ almost unchanged. We therefore place the onset 10 to 30 min after the first beat. Before this time the heart beats below its own onset. Each beat is then a noise-triggered excursion relayed through an excitable tissue.

The ratio test fails after the first hour (Fig. S15B). Between 50 and 150 min the rate roughly triples at nearly constant inferred drive, while the width of the calcium transient falls to three quarters of its initial value. The late rise of the rate therefore reflects maturation of the kinetics. A period law assumes fixed kinetics and does not apply in this regime. Hence the linear rise of the rate is not evidence against a SNIC. The amplitude is not affected in this way (Fig. S15C). The amplitude of the first beat is 0.73 of that at 60–70 min by peak prominence and 0.83 by the raw $\Delta F/F$ traces. From 35 min onward the amplitude stays flat, while the median rate rises from 10 to 35 beats per minute. The published traces are corrected for bleaching by division by a running minimum over 2 s, a window shorter than the early transients. Any bias therefore lowers the early amplitude, and the finite amplitude at onset is a lower bound.

**Null model for the inversion.** We simulated 39 cells obeying Eq. (S19) with $\mu$ ramped linearly through zero, aligned on their first spike, and analysed them as the data. The ramp and the time unit were calibrated on the data and each was varied by a factor of two. With 10-min windows the recovered crossing lies within 1.5 min of the true one in every setting, by CV and by $\mathrm{CV}_2$ (Fig. S15D, filled symbols). The 3-min windows of the published CV place the crossing 4 to 38 min too early (open symbols), because at low rates only windows that contain a burst are scored. The simulated cells fire their first spike about 75 min before the crossing, against 10 to 30 min in the data, so a single constant-noise QIF does not capture how often the heart fires before onset. This affects the time of the first beat and not the inversion.

**Test for skipped beats.** A heart relaying a noisy source may skip beats. Normalised by the running median of eleven intervals, the long intervals form a smooth tail with no peak at 2. The density between 1.8 and 2.2, relative to its flanks, is 0.77 (0.70–0.83). Deleting 1, 2, 5 and 10% of

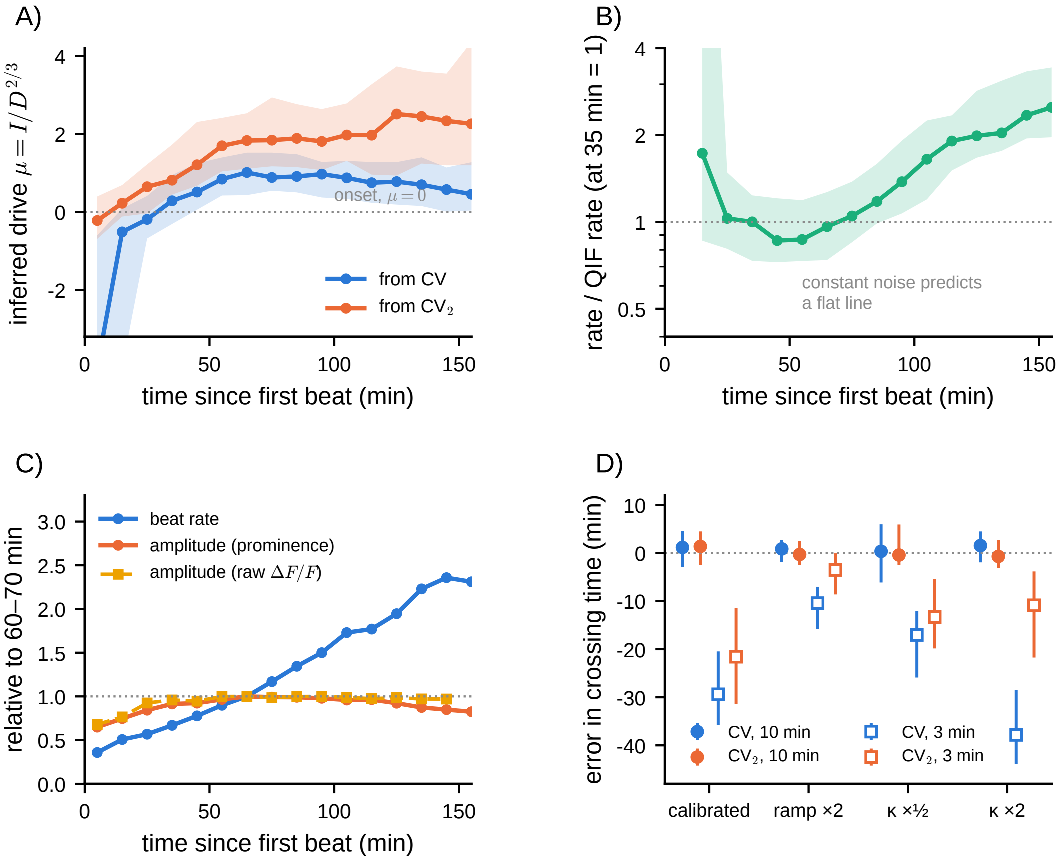


**Figure S15: Locating the onset of the first heartbeats.** Source data of Jia et al. [2], 39 embryos, 10-min windows from the first beat; lines are medians over embryos and bands interquartile ranges. (A) Drive $\mu = I/D^{2/3}$ inferred from the interval CV through the exact map $C(\mu)$ and from $CV_2$ through the simulated map $C_2(\mu)$; the dotted line is the deterministic onset. (B) Beat rate divided by the QIF rate $F(\mu)$ at the drive inferred from CV, normalised at 35 min; constant noise predicts a flat line. (C) Beat rate and amplitude, by peak prominence and from the raw $\Delta F/F$ traces, relative to their values at 60–70 min. (D) Linear-ramp null: error in the recovered crossing time for 39 simulated cells per setting, at the calibrated ramp and time unit, with the ramp doubled, and with the time unit $\kappa$ halved and doubled; filled symbols, 10-min windows as used here; open symbols, 3-min windows as used for the published CV; bars, interquartile ranges.

beats at random raises this index to 0.82, 0.88, 1.00 and 1.15. Hence skipped beats, if present, are below 2–5%.

### 19 Noise at the propagation threshold

Near the propagation threshold, noise shortens transmission. For a SNIC pacemaker just above threshold ($D = 2.75$, $q_e = -0.045$) the deterministic receiver transmits a coherent wave train across the 200 receiver cells on each side of the pacemaker, with a mean penetration of 190 cells. Adding noise of strength $\eta$ to both components reduces the mean penetration to 49 cells at $\eta = 3 \times 10^{-4}$, 9 cells at $10^{-3}$, 6 cells at $3 \times 10^{-3}$ and 4 cells at $10^{-2}$ (Fig. S16). The distribution of penetration distances is broad and, at the smallest noise, bimodal. A few waves still cross the domain while most fail within a few cells. Transmission therefore becomes intermittent rather than graded. Here a kick delivered to a cell while it is recovering aborts the recruitment of its neighbour, and near threshold the recruitment has no margin. Noise therefore sharpens the practical distinction between the classes. An excitable receiver either fires or does not, and noise removes the long-range coherence without producing an intermediate, attenuated response.

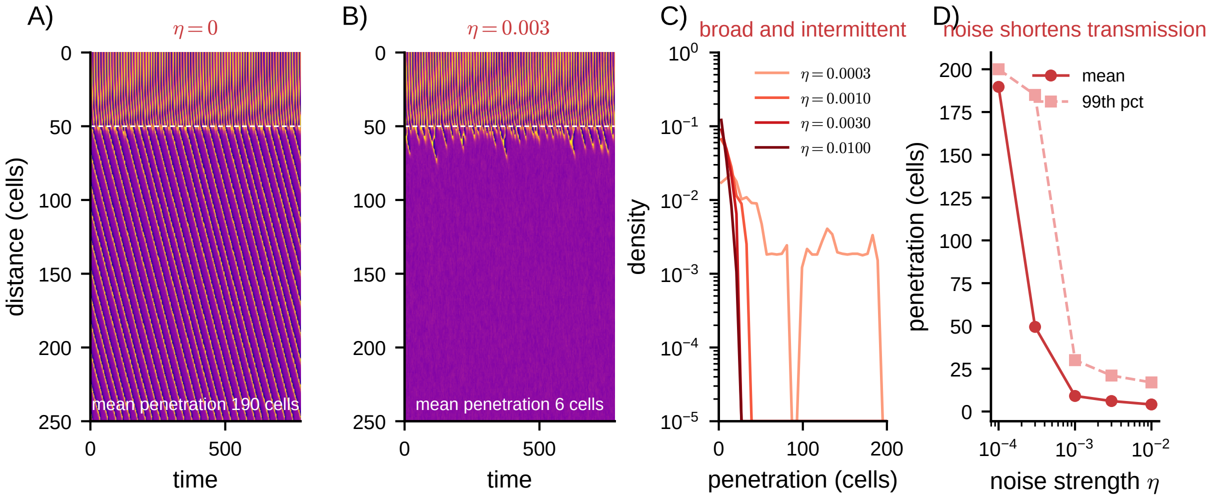


**Figure S16: Noise at the propagation threshold.** SNIC pacemaker just above threshold, $D = 2.75$, $q_e = -0.045$, $N = 501$. (A) Without noise the receiver transmits a coherent wave train across the domain. (B) With $\eta = 0.003$ transmission is intermittent and short. (C) Distribution of the penetration distance of individual waves for four noise strengths. (D) Mean and 99th percentile of the penetration against $\eta$.

### 20 Models and parameters

The models used are collected here for reference; their zero-dimensional dynamics, and the agreement of the biological models with the matching normal forms, are shown in Figs. S17 and S18. All are integrated on a lattice with the coupling $\frac{D}{2}(u_{i+1} - 2u_i + u_{i-1})$ and no-flux boundaries, applied to the species named in the last column. The Bautin model, Eq. (4), is one possibility for saturation at a hard onset, and in other systems the unstable cycle may end elsewhere, e.g., on a homoclinic orbit.

**Table S2:** Models, parameters and the diffusing species.

| Model | Parameters | Diffuses |
| --- | --- | --- |
| Hopf normal form | $\omega_0 = 1$ (main text); $\omega_0 = 1/\tau = 20$ where a published run is reproduced | both components |
| Hard onset, Eq. (4) | $\omega_0 = 1$ | both components |
| Flip, Eqs. (S4)–(S5) | $\omega = 0.20$ or $0.12$, $\kappa = 1$ | drive at one end |
| SNIC, Eq. (6) | $\tau = 0.05$, $q_p = 0.1$ | both components |
| Saddle homoclinic, Eq. (7) | Sandstede's system; $q_p = 0.01$, no free parameter | both components |
| Bogdanov–Takens, Eq. (S2) | $b_2 = -0.5$; $c = 0.30$, $b_1^h = -0.0977167$; $c = 0.36$, $b_1^h = -0.1125$ | both components |
| Gavrilov–Shilnikov–Turaev | $\varepsilon = 0.04$, $b = 4.7$, $\mu_c = 0.27261$; $\mu_p = 0.30$ | all three (Section 11) |
| Hindmarsh–Rose | $a = 1$, $b = 3$, $c = 1$, $d = 5$, $r = 0.001$, $s = 4$, $x_R = -1.6$; $I_p = 3$ | $x$ |
| ERK–FGF–inhibitor | $\beta = 0.35$, $\alpha_2 = (0.112/12.6)m$, $\alpha_3 = 3.9/12.6$, $\alpha_4 = 0.5$, $\gamma_1 = 15.4/12.6$, $\gamma_2 = 11.8/12.6$, $\gamma_3 = \gamma_e = 0.14/12.6$; time in minutes | FGF ($A$) |
| Morris–Lecar | $C = 20$, $g_L = 2$, $g_{Ca} = 4$, $g_K = 8$, $E_L = -60$, $E_{Ca} = 120$, $E_K = -84$, $V_1 = -1.2$, $V_2 = 18$, $V_3 = 12$, $V_4 = 17.4$; $\phi = 0.067$ or $0.23$ | $V$ only (Section 10) |
| Selkov glycolysis | $a = 0.1$; $b$ the control parameter | activator $x$ |
| Li–Rinzel calcium | $c_0 = 2$, $c_1 = 0.185$, $v_1 = 6$, $v_2 = 0.11$, $v_3 = 0.9$, $k_3 = 0.1$, $d_1 = 0.13$, $d_2 = 1.049$, $d_3 = 0.9434$, $d_5 = 0.08234$, $a_2 = 0.2$; $\mu$M and s | cytosolic $Ca^{2+}$ |

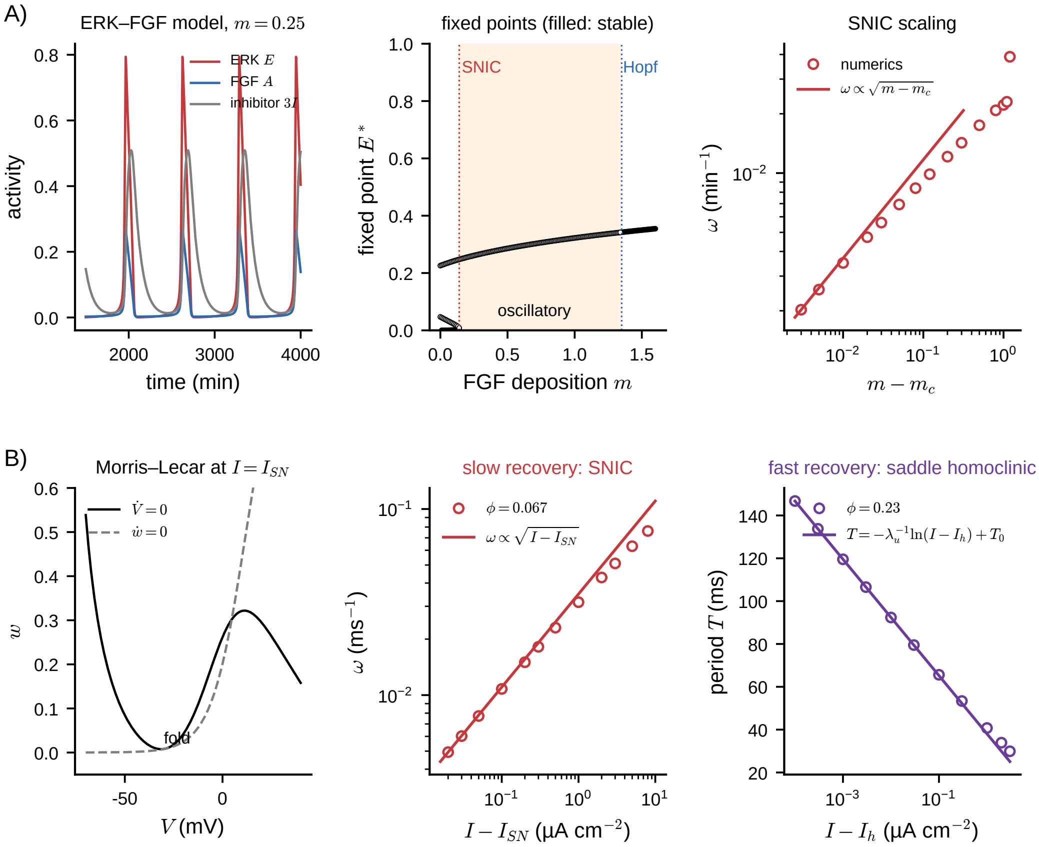


**Figure S17: Class identification in the published models, in detail.** (A) Relaxation oscillation of the ERK–FGF–inhibitor model at $m = 0.25$. (B) Its fixed points against $m$ (filled, stable; open, unstable), with the SNIC at $m_c = 0.140$ and the Hopf point at $m \simeq 1.35$. (C) Frequency against $m - m_c$ with the SNIC law. (D) Nullclines of the Morris–Lecar model at the fold of fixed points. (E) Frequency against $I - I_{SN}$ for slow recovery. (F) Period against $I - I_h$ for fast recovery, with the logarithmic law.

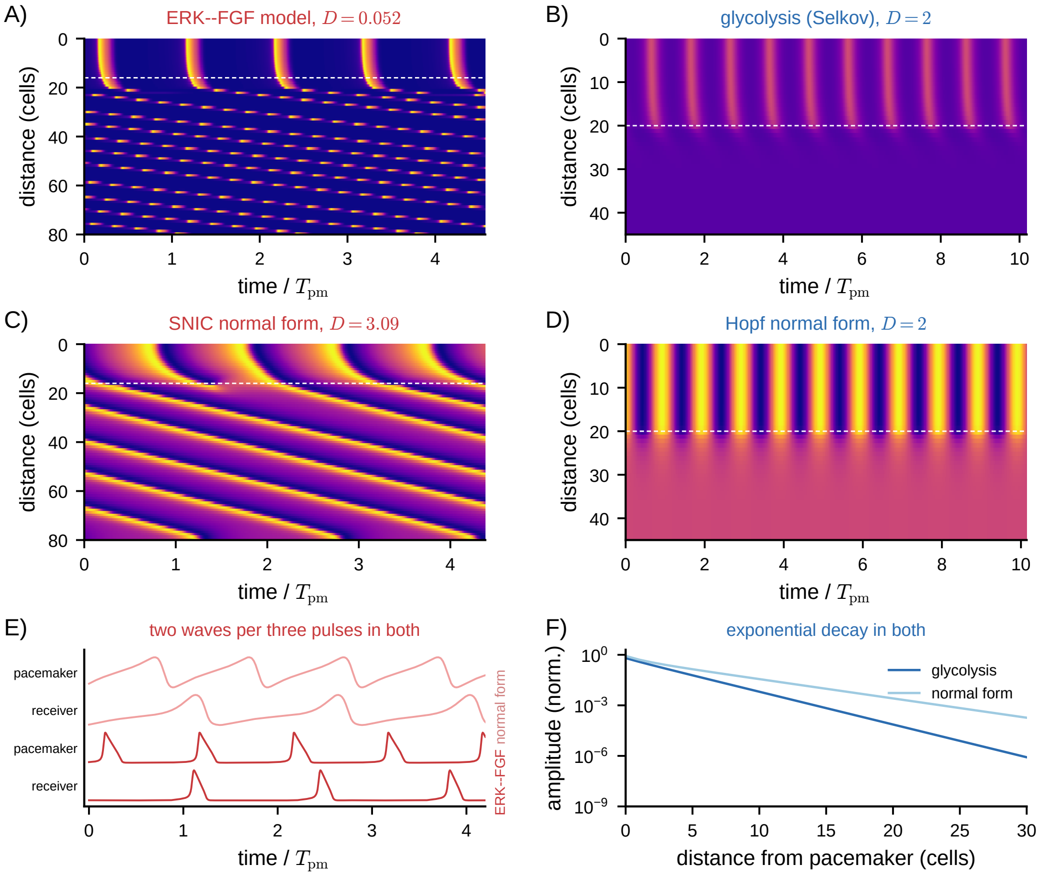


**Figure S18: Full model beside its normal form.** (A,C,E) SNIC class. The ERK–FGF model at $D = 0.052$ and the SNIC normal form at $D = 3.09$ both transmit two waves for every three pulses; (E) pacemaker and receiver traces for both, with time in units of the pacemaker period. (B,D,F) Hopf class. The Selkov model at $D = 2$, $b_e = 0.34$ and the Hopf normal form at $D = 2$, $q_e = -0.07$ both confine the oscillation to the pacemaker; (F) amplitude against distance, normalised at the pacemaker, decaying exponentially in both. Space and time are shown in the units of each model, so the comparison is of shape and not of scale.

### References


[1] Yuri A. Kuznetsov. *Elements of Applied Bifurcation Theory*. Springer, New York, 3rd edition, 2004.

[2] Bill Z. Jia, Yitong Qi, J. David Wong-Campos, Sean G. Megason, and Adam E. Cohen. A bioelectrical phase transition patterns the first vertebrate heartbeats. *Nature*, 622:149–155, 2023. doi: 10.1038/s41586-023-06561-z.

[3] James P. Keener. Propagation and its failure in coupled systems of discrete excitable cells. *SIAM Journal on Applied Mathematics*, 47:556–572, 1987.

[4] John J. Tyson and James P. Keener. Singular perturbation theory of traveling waves in excitable media (a review). *Physica D*, 32:327–361, 1988.

[5] Nikolai K. Gavrilov and Andrey L. Shilnikov. Example of a blue sky catastrophe. *American Mathematical Society Translations, Series 2*, 200:99–105, 2000.

[6] James L. Hindmarsh and R. M. Rose. A model of neuronal bursting using three coupled first order differential equations. *Proceedings of the Royal Society of London B*, 221:87–102, 1984.

[7] Albert Goldbeter and Lee A. Segel. Control of developmental transitions in the cyclic AMP signalling system of *Dictyostelium discoideum*. *Differentiation*, 17:127–135, 1980. doi: 10.1111/j.1432-0436.1980.tb01090.x.

[8] Allyson E. Sgro, David J. Schwab, Javad Noorbakhsh, Troy Mestler, Pankaj Mehta, and Thomas Gregor. From intracellular signaling to population oscillations: bridging size- and time-scales in collective behavior. *Molecular Systems Biology*, 11:779, 2015. doi: 10.15252/msb.20145352.

[9] Hugh Z. Ford, Angelika Manhart, and Jonathan R. Chubb. Controlling periodic long-range signalling to drive a morphogenetic transition. *eLife*, 12:e83796, 2023. doi: 10.7554/eLife.83796.

[10] Albert Goldbeter. *Biochemical Oscillations and Cellular Rhythms*. Cambridge University Press, Cambridge, 1996.

[11] Albert Goldbeter, Geneviève Dupont, and Michael J. Berridge. Minimal model for signal-induced $Ca^{2+}$ oscillations and for their frequency encoding through protein phosphorylation. *Proceedings of the National Academy of Sciences USA*, 87:1461–1465, 1990. doi: 10.1073/pnas.87.4.1461.

[12] Albert Goldbeter. A minimal cascade model for the mitotic oscillator involving cyclin and cdc2 kinase. *Proceedings of the National Academy of Sciences USA*, 88:9107–9111, 1991. doi: 10.1073/pnas.88.20.9107.

[13] Paolo Armando Gagliardi, Maciej Dobrzyński, Marc-Antoine Jacques, Coralie Dessauges, Pascal Ender, Yannick Blum, Robert M. Hughes, Andrew R. Cohen, and Olivier Pertz. Collective ERK/Akt activity waves orchestrate epithelial homeostasis by driving apoptosis-induced survival. *Dev. Cell*, 56:1712–1726, 2021.

[14] Owen Puls, Daniel Ruiz-Reynés, Franco Tavella, Minjun Jin, Yeonghoon Kim, Lendert Gelens, and Qiong Yang. Spatial heterogeneity accelerates phase-to-trigger wave transitions in frog egg extracts. *Nat. Commun.*, 15:10455, 2024.

[15] Alexander S. Teplenin, Nina N. Kudryashova, Rupamanjari Majumder, Antoine A. F. de Vries, Alexander V. Panfilov, Daniël A. Pijnappels, and Tim De Coster. Atypical collective oscillatory activity in cardiac tissue uncovered by optogenetics. *eLife*, 14:RP107072, 2026. doi: 10.7554/eLife.107072.

[16] Laurel A. Rohde, Arianne Bercowsky-Rama, Guillaume Valentin, Sundar R. Naganathan, Ravi A. Desai, Petr Strnad, Daniele Soroldoni, and Andrew C. Oates. Cell-autonomous timing drives the vertebrate segmentation clock's wave pattern. *eLife*, 13:e93764, 2024.

[17] Paul Gerald L. Sanchez, Victoria Mochulska, Christian Mauffette Denis, Gregor Mönke, Takehito Tomita, Nobuko Tsuchida-Straeten, Yvonne Petersen, Katharina Sonnen, Paul François, and Alexander Aulehla. Arnold tongue entrainment reveals dynamical principles of the embryonic segmentation clock. *eLife*, 11:e79575, 2022.

[18] Charisios D. Tsiairis and Alexander Aulehla. Self-organization of embryonic genetic oscillators into spatiotemporal wave patterns. *Cell*, 164:656–667, 2016.

[19] Christine Ho, Laurent Jutras-Dubé, Michael L. Zhao, Gregor Mönke, István Z. Kiss, Paul François, and Alexander Aulehla. Nonreciprocal synchronization in embryonic oscillator ensembles. *Proc. Natl. Acad. Sci. USA*, 121:e2401604121, 2024.

[20] Isabel Palmeirim, Domingos Henrique, David Ish-Horowicz, and Olivier Pourquié. Avian hairy gene expression identifies a molecular clock linked to vertebrate segmentation and somitogenesis. *Cell*, 91:639–648, 1997.

[21] Daniele Soroldoni, David J. Jörg, Luis G. Morelli, David L. Richmond, Johannes Schindelin, Frank Jülicher, and Andrew C. Oates. A doppler effect in embryonic pattern formation. *Science*, 345:222–225, 2014.
