## Supplementary material for "Geometry of critical oscillators determines the fate of signalling wave trains": Movie captions

### Description of Additional Supplementary Files


**File name:** Supplementary Movie S1
**Description: Where each cycle spends its time.** Each class just above onset, from its normal or canonical form, with the state moving at the speed of the flow: soft onset ($q = 0.05$), hard onset (Bautin, $q = 0.30$, unstable cycle dashed), SNIC ($q = 0.03$) and saddle homoclinic ($q = 0.002$). Below each, the signal $\phi(t)$. The soft and hard cycles are traversed at nearly constant speed; the SNIC trajectory spends almost all of its period crawling through the ghost of the saddle node, and the homoclinic one slows near the saddle, with a dwell that grows only as $\ln(1/q)$.

**File name:** Supplementary Movie S2
**Description: The three receiver classes.** A pacemaker held above onset in a receiver held below it, for three classes, with the pacemaker domain shaded and the receiver probe marked. Top, an Andronov–Hopf receiver transmits every cycle but with an amplitude that falls by three orders of magnitude at the probe. Middle, a SNIC receiver transmits full-amplitude waves at half the pacemaker rate. Bottom, a saddle-homoclinic receiver is recruited behind a front, and the counter shows the recruited domain growing. That panel uses the Bogdanov–Takens geometry of Supplementary Section 2, whose smaller gap allows the pacemaker to recruit the receiver rather than quench it. With Supplementary Eq. (S1) the same run pins or quenches (Supplementary Fig. S2A). The readouts show the pulses emitted, the pulses transmitted, and the amplitude at the probe relative to the pacemaker.

**File name:** Supplementary Movie S3
**Description: A receiver with memory.** A hard-onset receiver at $q_e = 0.30$ and at $q_e = 0.18$, either side of the Maxwell point $q_e = 1/4$. The pacemaker is switched off halfway through the movie. Above the Maxwell point, the oscillating domain has latched and continues unchanged. Below it, the excitation collapses within a cycle. The readout gives the state of the pacemaker and the number of oscillating cells.

**File name:** Supplementary Movie S4
**Description: A latch against a relay.** A hard-onset receiver ($q_e = 0.30$, $D = 4$) beside a SNIC receiver ($q_e = -0.01$, $D = 8$), with the pacemaker switched off at $t = 160$. The SNIC receiver relays every beat and returns to rest behind each pulse, so the pulses stop with the pacemaker. The hard-onset receiver is recruited once, oscillates as one block, and continues after the pacemaker stops.

**File name:** Supplementary Movie S5
**Description: A period doubling on a Möbius band.** The centre manifold of a cycle at a period doubling, Supplementary Eqs. (S4)–(S5), with illustrative values of $\kappa$ and $\mu$. A trajectory displaced from the centre circle closes only after two turns, and the emitted signal alternates in amplitude while its phase turns at a constant rate.

**File name:** Supplementary Movie S6
**Description: One excitable cell driven by a period-doubled source.** The first cell of a SNIC receiver ($q_e = -0.02$, $\tau = 0.05$) driven by the flip signal ($\omega = 0.2$, $\kappa = 1$) at $\mu = -0.2$, $0.022$ and $0.3$. Top, the state of the cell on its invariant circle; below, the source and the activity of the cell, with counters of beats and firings. Before the flip the cell fires once per beat. Just past it both beats fire, the weaker one later, so the intervals alternate. Beyond the block the weak beat leaves a sub-threshold bump and the cell fires on every second beat.

**File name:** Supplementary Movie S7
**Description: A period-doubled train in an excitable tissue.** The same source drives one

end of a line of 140 receiver cells ($D = 4$), at $\mu = 0.022$ and 0.3; top, the source; below, the activity of every cell in space and time. At $\mu = 0.022$ every beat travels at the same size and the spacing alternates. At $\mu = 0.3$ the weak beats die within the first cells and the train arriving at cell 120 is regular, at half the source rate (main text, Fig. 2H–J).

**File name:** Supplementary Movie S8
**Description: All or none below a SNIC.** A single SNIC cell held below onset, $q = -0.1$, with the rest node and the saddle on the invariant circle. Kicks of increasing size, two of which also change the radius: small kicks relax back to rest, and every kick that carries the state past the saddle produces the same full turn around the circle.

**File name:** Supplementary Movie S9
**Description: A saddle-homoclinic receiver carries fronts.** Sandstede's model, Supplementary Eq. (S1), with a pacemaker at $q_p = 0.01$ (41 of 201 cells) in a receiver at $q_e = -0.05$. Top, $D = 0.05$: the front is pinned and the pacemaker keeps oscillating, while no receiver cell fires. Bottom, $D = 0.09$: the front moves inward and the receiver quenches its pacemaker (compare Supplementary Fig. S2A).

**File name:** Supplementary Movie S10
**Description: Approaching a blue sky.** Single Gavrilov–Shilnikov–Turaev cells above the blue-sky point $\mu_c = 0.2726$, at $\mu = 0.40$, 0.30 and 0.276: the slow variable $z$, with the fast variable $x$ offset in grey. The interval between bursts grows from 36 to 59 and 139 as $\mu$ approaches $\mu_c$, while each burst keeps its shape (main text, Fig. 4B).

**File name:** Supplementary Movie S11
**Description: A tonically spiking receiver below a blue sky.** A Gavrilov–Shilnikov–Turaev pacemaker at $\mu_p = 0.30$ (41 cells; the half domain from its centre is shown) in a receiver of the same model, all three variables coupled, with the pacemaker switched off at $t = 1600$ (dashed). Top, a receiver just below the blue sky, $\mu_e = 0.24$, $D = 0.4$ (main text, Fig. 4A): bursts reach cell 51 nearly one for one but at irregular intervals, and stop with the pacemaker. Bottom, a receiver nearer the Hopf point, $\mu_e = 0$, $D = 0.63$: the receiver carries activity of its own, relays only some of the bursts at irregular intervals, and stays active after the pacemaker stops. Counters give the bursts at the pacemaker and at cell 51.

**File name:** Supplementary Movie S12
**Description: A square-wave burster relays its envelope.** A Hindmarsh–Rose burster in a quiescent lattice at $D = 4$. Each burst launches one wave, so the slow envelope is transmitted, while the fast spikes superimposed on it are strongly attenuated within a few cells of the pacemaker.

**File name:** Supplementary Movie S13
**Description: Hopf-class biochemical oscillators.** The Selkov glycolytic model and the Li–Rinzel calcium model, each with a pacemaker in a sub-threshold receiver. In both the oscillation is confined to within a few cells of the pacemaker, although every cycle is nominally transmitted.

**File name:** Supplementary Movie S14
**Description: Full model and normal form.** The ERK–FGF model at $D = 0.052$ and the SNIC normal form at $D = 3.09$, side by side. Both transmit two waves for every three pulses, and both show the receiver failing to respond to every third pacemaker pulse.

**File name:** Supplementary Movie S15
**Description: How a clock stops.** The same linear ramp of the control parameter through onset applied to a SNIC oscillator and to a soft-onset oscillator. The SNIC keeps full-size pulses while the interval between them grows, then stops; the soft-onset oscillator keeps its period while its amplitude shrinks to zero (Supplementary Section 16).
